# Complete single-cell multiomics spanning the microbial tree of life

**DOI:** 10.64898/2026.12.13.773593

**Authors:** Samantha R. Sgrizzi, David B. Li, Erin S. Frates, Natalia Zumelzu-Castillo, Gerdhard L. Jessen, Jeffrey J. Marlow, James R. Henriksen, Krista Ryon, Braden T. Tierney, Sanjay R. Srivatsan

## Abstract

Most microbial communities resist cultivation, leaving their genomes and transcriptomes largely inaccessible. Here we develop two capsule-based single-cell methods for uncultivated microbes: capsule whole-genome sequencing (meta-Cap-WGS), which recovers highly complete genomes, and a capsule genome–transcriptome co-assay (meta-Cap-GTC), which recovers transcriptomes and genomes from the same cell. Together they support *de novo* single-cell genome assembly, strain-level structural variant discovery, and resolve expression states across cells. Applying these methods to environmental samples we recovered 4,421 microbial genomes representing 678 putative new species, 1,091 viral genomes, and 3,153 paired genomes and transcriptomes. Within cells, we resolve variation that bulk sequencing obscures including phage infection, CRISPR arrays recording viral exposure, a novel defense-associated reverse transcriptase (DRT2) locus architecture, integrase-mediated structural variants, and plasmids shared among community members. These data provide some of the first complete views of organisms within microbial communities and demonstrate the power of directly observing single microbial genomes.

## Introduction

Shaped by billions of years of evolution, extant microbial genomes are diverse, with an estimated 1 trillion species (*1*); range in size from ~0.5 to 15 Mbp; and are densely packed with coding sequence accounting for 85% to 90% of most genomes (*2*). Although Earth hosts immense microbial diversity, only a small fraction of lineages has been cataloged, owing to high sample complexity and limited methods for enriching, isolating, and manipulating most taxa. Bulk metagenomics partly addresses this gap by recovering genes, genomes, and functions directly from nucleic acids extracted from complex samples. These approaches struggle to capture low-abundance members, however, and genome assembly across a mixed population yields consensus genomes that obscure the variation between individual cells.

Traditional single-cell genomics, including well- (*3, 4*), emulsion- (*5*–*8*), and split-pool-based (*9, 10*) methods, each make tradeoffs, because they must simultaneously balance the removal of PCR inhibitors, the harsh conditions needed to release nucleic acids, and the mild conditions that permit nucleic acid labeling and amplification. Capsule-based methods (*11*–*13*) solve these limitations by encapsulating individual cells within a hydrogel compartment that retains large nucleic acids while permitting rapid exchange of salts, buffers, and proteins. This facilitates complete lysis and enzymatic reactions sequentially, permitting the amplification, barcoding and sequencing of a single microbial genome.

Using semi-permeable capsule (SPC) assays developed for single-cell microbial genomics, we cataloged 4,421 microbial genomes (2,784 of high or medium quality) and 3,153 paired genomes and transcriptomes from sediment collected from an extreme environment. Among these, we identified 678 putative novel microbial species and 1,091 viral genomes. These data are high-quality, with contiguity, evenness, and completeness needed to support *de novo* single-cell assembly and the identification of structural variants in uncultivated populations. We further show that they enable the direct observation of active phage infections and host responses, capture the genomic record of prior host–phage encounters, and resolve sub-strain diversity that pinpoints active defense elements, integrases, and plasmids at single cell resolution.

### Single microbe whole genome sequencing

To demonstrate the performance of capsule-based whole genome sequencing (meta-Cap-WGS) on microbes, we mixed *B. subtilis* (gram-positive), *E. coli* (gram-negative), and *V. natriegens* (halophilic, gram-negative). After optimizing for genome amplification (**Fig. S1A-B**), we developed a protocol that generated high-quality single-cell genomes using primary template amplification (PTA) (*14, 15*) followed by combinatorial indexing and short-read sequencing (**Figure 1A**). Upon inspection of these data, we observed that the resulting single cell genome libraries were well separated by species, evenly sampling the genome and largely complete (**Figure 1B-E**). In our single cell data, 84% of capsules receiving over 10× coverage depth covered over 95% of bases in the reference genome. The amplification and barcoding of a single genome in a confined volume is powerful for single cell *de novo* genome assembly. Using SPAdes (*16*), we generated draft single-cell assemblies using reads originating from each capsule. These assemblies were of high quality, reaching median N50 values of 19 kbp, 84 kbp, and 168 kbp and median longest contigs of 98kbp, 327 kbp, and 544 kbp for *B. subtilis, E. coli*, and *V. natriegens*, respectively. Moreover, when we analyzed breaks in the *de novo* single cell assemblies, we noted that breaks were enriched for repetitive sequences (p = 9.4 × 10^-4^, 8.3 × 10^-30^ and 3,4 × 10^-14^ for *B. subtilis, E. coli* and *V. natriegens*; two-sided Fisher’s exact test) including transposons, ribosomal DNA, and repetitive coding sequences (**Fig. S1C**). The gaps in the assembly were not resolved by pooling more reads or cells, indicating that read length is a limiting factor for assembly contiguity. Relative to other published methods (*3, 5, 7*), the data produced by meta-Cap-WGS are state-of-the-art by nearly every metric, reaching high library complexity, superior coverage breadth, high uniformity, and high contiguity (**Figure 1F; S1D**,**E**). Together, this advance enables complete, reference-free genome analysis at single-microbe resolution.

**Figure 1.**
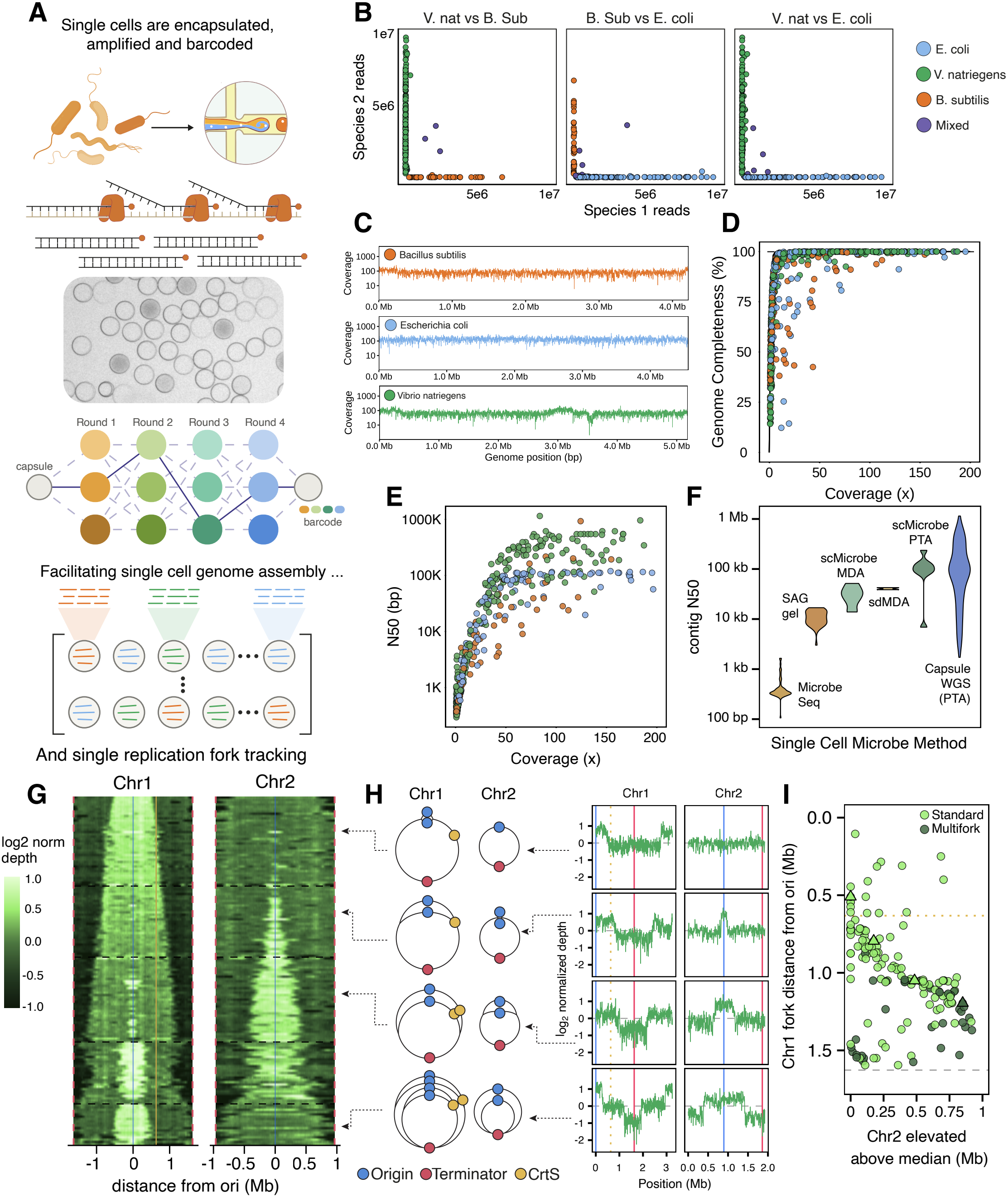
Complete sequencing and assembly of single bacterial genomes. **(A)** Diagram of meta-cap-WGS workflow: bacteria are encapsulated within capsules before whole-genome amplification, combinatorial indexing, and sequencing. **(B)** Scatter plots of reads from single cells mapping to the *E. coli, B. subtilis*, or *V. natriegens* genomes. **(C)** Representative single-cell coverage plots (200bp bins). **(D)** Percentage of each reference genome covered at ≥1× as a function of mean sequencing depth; the line shows the Poisson expectation from perfectly uniform genomes. **(E)** N50 of each capsule’s SPAdes assembly as a function of coverage depth, colored by organism. **(F)** N50s for meta-cap-WGS and published single-cell methods (SAG-gel, MicrobeSeq, scMicrobe MDA and PTA, sdMDA). Published datasets were downloaded and reprocessed identically. **(G)** Ordered coverage profiles for single *V. natriegens* cells. Each row shows one cell’s normalized coverage over chromosome 1 (Chr1) and chromosome 2 (Chr2). The origin is centered at 0 and shown with a blue line, while the *crtS* locus is shown in yellow. **(H)** Diagrams of replication states across this progression, with representative single-cell coverage tracks (right). **(I)** Scatter plot of the replication-fork position on Chr1 relative to the position of the replication fork called on Chr2 in the same cell.

Perfectly uniform coverage should be able to resolve the position of replication forks within individual cells using coverage alone. To test this assertion, we analyzed our single-cell genome coverage patterns, which were derived from asynchronously dividing cells in log phase. When we compiled the coverage of each bacterial species over its reference, we observed a linear relationship between coverage and distance from the origin, with coverage peaking over the origin of replication and lowest over the terminator, consistent with bulk methods (*17*) (**Fig. S2A-C**). We then analyzed single cell coverage tracks from *V. natriegens*, a bacterium with a doubling time of approximately 10 minutes and a genome comprising two chromosomes (3.25 Mbp and 1.93 Mbp). To achieve a 10-minute cell division with a replication fork speed of approximately 1000 bp/second (*18*), the *V. natriegens* genome must initiate replication for future cell divisions, while simultaneously coordinating replication between the two chromosomes. Due to the high quality of our single cell assay, we posited that we could observe these dynamics directly from the data.

We first clustered the coverage profiles for Chr1 and Chr2 independently using smoothed coverage profiles (k = 5 clusters each, n = 152 cells) and measured agreement between the two partitions by calculating their mutual information. A cell’s Chr1 replication state correlated highly with Chr2 state (adjusted Rand index 0.41; p < 0.001; 1000 permutations), indicating strong coupling between the replication states of the two chromosomes. When visualized, this became apparent as ordering on Chr1’s replication fork position ordered the coverage of Chr2 (**Figure 1G-I; Fig. S2D-H**). Using this data, we estimate that the replication fork passes approximately 604 kbp (±86 kbp bootstrap s.e.) on Chr1 before initiating replication on Chr2. The molecular mechanism that underlies this coordinated replication has been well described in *V. cholerae* (*19, 20*), and a similar control sequence (crtS) has been found via homology in *V. natriegens* (*21*). We mapped a sequence homologous to *V. cholerae* crtS and found that it fell within the genomic interval estimated from the data directly. Together, these experiments highlight meta-Cap-WGS data quality and the single-molecule resolution that can be gleaned from uniform and complete single cell genome sequencing data.

### Microbial multiomics

The transcriptomes of microbes provide insight into diverse metabolic strategies, modes of transcriptional regulation, and novel immune defense mechanisms (*22, 23*). Although the transcriptomes of model bacteria such as *E. coli* and *B. subtilis* are well described (*24*), methods for measuring the transcriptome of unisolated, uncultured species have been limited to bulk meta-transcriptomics. To capture RNA from single cells, we developed a procedure comprising DNase digestion, poly(A)-tailing of bacterial transcripts, reverse transcription, and PTA, all performed within capsules. This yielded single-microbe RNA-sequencing data (Cap-RNA-seq) with a median of 27,546 fragments per cell. Clustering cells on highly variable genes resolved distinct transcriptional states within each species, and these expression clusters were organized by genomic position (**Fig S3**). Origin-proximal transcripts formed one cluster, mid-replichore transcripts another, and terminus-proximal transcripts a third. This gradient is consistent with replication-associated gene dosage and with the growth rates of the three organisms (*25*).

For uncultivated organisms that lack a reference genome, a matched genotype is needed to interpret the transcriptome. However, random hexamer–based approaches (*e*.*g*., PTA) amplify templates indiscriminately, producing coverage that peaks over the center of each template and stripping the primer sequences that would distinguish reverse-transcribed cDNA from genomic DNA (gDNA). To separate cDNA-derived reads from gDNA in a PTA-compatible manner, we pre-labeled RNA with APOBEC3A, an enzyme that deaminates cytosines to uracils in single-stranded RNA. After reverse transcription, amplification, and sequencing, these edits are read out as an excess of C→T substitutions, allowing each read to be classified as RNA- or DNA-derived. We tested this capsule genome–transcriptome co-assay (meta-cap-GTC) on *E. coli* BL21(DE3) carrying an inducible gene cassette, assayed with and without induction. The resulting single-cell data (n = 195 cells) showed a median APOBEC editing rate of 4% (s.d. 0.72%), corresponding to a mean estimated 38.2% of fragments being transcriptome-derived. As expected, induced cells showed strong expression changes across the lac operon and the induced gene cassette. Dimensionality reduction separated the population into IPTG responders and non-responders, with the highest responders also showing elevated stress markers such as *katG* and *rhsB* (**Fig. S4**). Through this analysis we note two limitations. First, meta-cap-GTC captured a narrower dynamic range across detected genes than bulk RNA-seq, likely reflecting the stochasticity of PTA amplification. Second, the C→T substitutions introduced by APOBEC inflate the number of distinct k-mers, which inhibits *de novo* assembly of meta-cap-GTC reads without correction of the underlying reads (**Fig. S5**). Nonetheless, these results indicate that APOBEC3A labeling can distinguish RNA- from genome-derived reads and identify highly expressed transcripts within single microbes.

### tRNA adaptation

To test the efficacy of these protocols in additional bacterial species, we generated a mixture of 10 cultured isolates (*Bacillus subtilis, Pseudomonas kermanshahensis, Escherichia coli BL21(DE3), Agrobacterium tumefaciens, Bacillus safensis, Pseudomonas sp. B10, Kocuria palustris, Psychrobacter alimentarius, Idiomarina loihiensis, Comamonas aquatica*), encapsulated them in SPCs and assayed with either meta-cap-WGS (502 cells) or meta-cap-GTC (944 cells) (**Figure 2A**). To validate our short-read assemblies, we also generated a long-read reference assembly from each organism. Across the community, a range of 6.9%-20.3% of sequenced fragments originated from RNA (**Figure 2B**). This fraction was further subcategorized into mRNA (84.7% mean; s.d., 13.0), rRNA (14.8% mean; s.d., 13.2), tRNA (0.45% mean; s.d., 0.18), and ncRNA (0.11% mean; s.d., 0.074) (**Figure 2C**).

**Figure 2.**
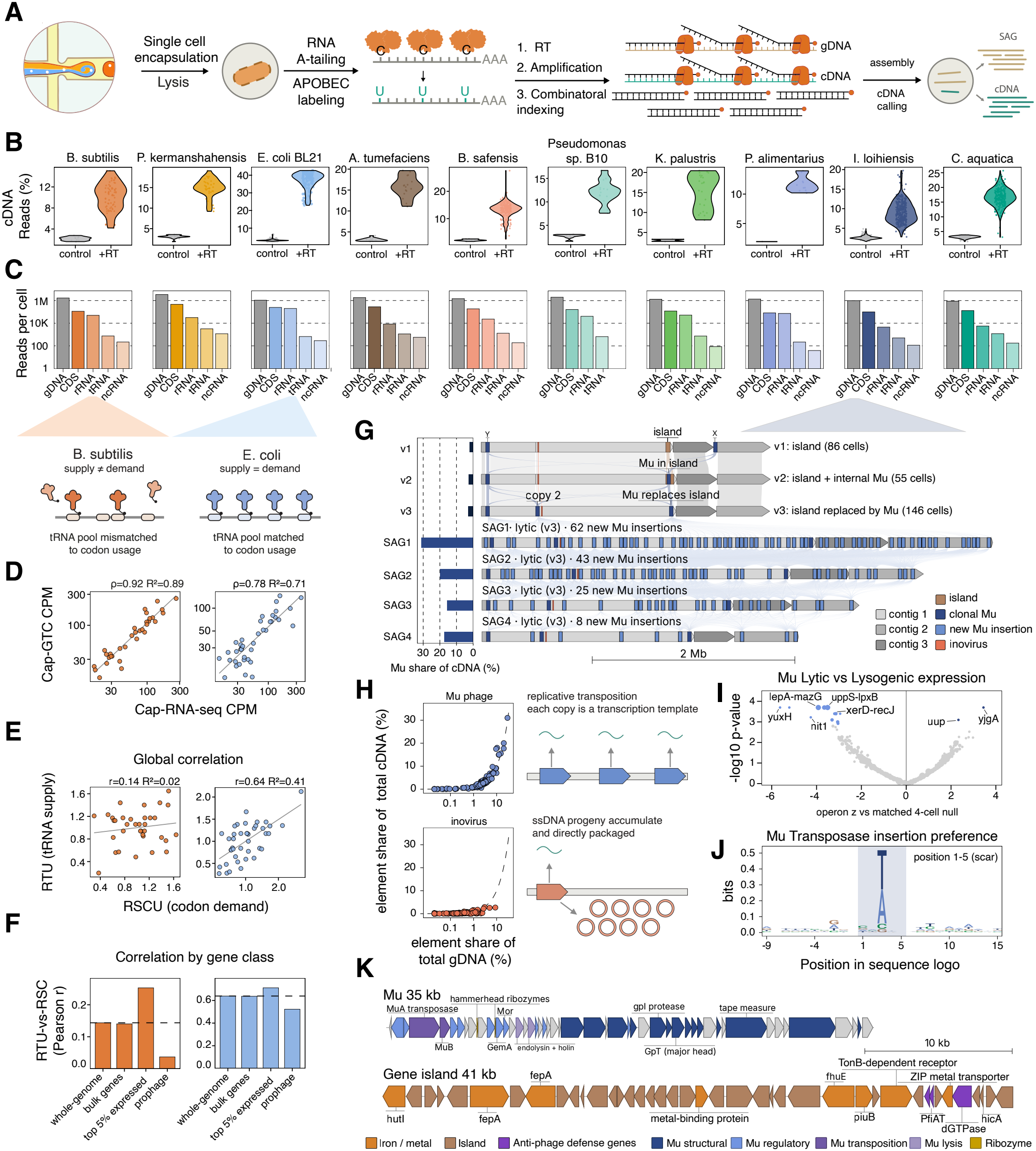
Single-cell multiomics in cultivated bacteria. **(A)** Schematic of the meta-cap-GTC workflow. **(B)** Percentage of reads called cDNA per cell for each species, meta-cap-GTC (+RT) cells against meta-cap-WGS (−RT) controls, with **(C)** the composition of each recovered transcriptome (reads per cell assigned to gDNA, CDS, rRNA, tRNA and ncRNA) shown underneath. **(D)** tRNA expression per anticodon in counts per million (CPM), meta-cap-GTC pseudobulk against Cap-RNA-seq pseudobulk, for *B. subtilis* (left) and *E. coli* (right), with Spearman ρ and R^2^. **(E)** Relative tRNA usage (RTU, tRNA supply) against relative synonymous codon usage (RSCU, codon demand) for *B. subtilis* (left) and *E. coli* (right), with Pearson r and R^2^. The schematic above illustrates tRNA supply mismatched (*B. subtilis*) or matched (*E. coli*) to codon usage. **(F)** RTU–RSCU correlation (Pearson r) by gene class: whole genome, bulk genes, the top 5% of genes by expression together with all ribosomal-protein genes, and genes in geNomad prophage loci with the dashed line marking the whole-genome value. **(G)** Three versions of the gene island locus (v1–v3) and four lytic cells (SAG1–SAG4). The Mu share of each cell’s cDNA is shown on the left, and a locus diagram on the right shows the Mu copies with junction-spanning read support. **(H)** Element share of each cell’s DNA fragments (log scale) against its share of cDNA fragments, for Mu (top) and Inovirus (bottom), in meta-cap-GTC cells. The dashed line marks equal shares of cDNA and DNA. **(I)** Volcano plot with phage genes excluded of operon-level z-scores for the four lytic cells against 10,000 random sets of four depth-matched control v3 cells. Z-score is defined as the number of standard deviations by which the operon’s mean expression in the lytic cells differs from its mean across random sets. Negative z denotes the operon is lower in the lytic cells while positive denotes higher. The y-axis reports the empirical two-sided p, with colored points significant at a 10% FDR across 1,208 operons and point size representing genes per operon. **(J)** Target-site logo for 188 Mu insertions, over the 5 bp target-site duplication (shaded) and 10 bp on either side. **(K)** Gene island diagram containing iron/metal metabolism and defense genes, and the Mu genome containing structural, lysis, and transposition genes.

We first examined tRNA expression per anticodon in each species. tRNA expression correlated well between meta-cap-GTC and Cap-RNA-seq for *E. coli* and *B. subtilis* (Spearman ρ = 0.78 and 0.92; **Figure 2D**). tRNA expression also scaled with tRNA gene copy number in 8 of 10 species (log-log Pearson r = 0.71 to 0.92; **Fig. S6A**). Using these counts, we compared codon supply and demand across the genome of each species. Specifically, demand was calculated as the relative synonymous codon usage (RSCU), while supply was calculated as the relative abundance of the tRNAs decoding each synonymous codon (relative tRNA usage, RTU) **(Figure 2E; Fig. S6B**). This “codon optimization”, or balance of codon demand and codon supply, is known to vary by gene expression and organism. Highly expressed genes typically use codons well matched to the available tRNA pool, whereas recently acquired DNA (*e*.*g*., from phage infection or horizontal transfer) is typically poorly adapted to its new host’s tRNA pool (*26*–*28*). Albeit weakly, in *B. subtilis*, codon matching was enriched in highly expressed genes (r = 0.23 versus r = 0.13 genome-wide) (*26*). The laboratory-domesticated strain BL21(DE3) often used for protein expression, showed the strongest genome-wide coupling of the ten species (r = 0.65) (**Fig. S6A**). Highly expressed genes were more closely matched to the tRNA pool than other genes in 7 of 10 species (bootstrap 95% CI), while prophage genes showed lower codon adaptation than highly expressed genes (**Figure 2F**).

### Observing a rare phage infection

When analyzing these clonal isolates in culture, we noticed that a subset of *Idiomarina loihiensis* cells showed highly variable expression of phage-derived genes (**Figure 2G**). Inspecting the single-cell genome assemblies from these cells revealed three major structural variants: v1 – 86 cells containing an intact iron cluster; v2 – 55 cells carrying a *phage Mu* insertion within the iron cluster; and v3 – 146 cells carrying an additional Mu insertion and having lost the iron cluster entirely (**Fig. S7A-B**).

Within v3, we identified four cells in which the Mu genome accounted for an average of 21% of the cell’s transcriptome. Single-cell assembly of these genomes showed that they were littered with copies of the Mu genome, consistent with entry into a lytic cycle. To confirm that these transcriptional signals were not driven by a copy number artifact, we used a second mobile element as an internal control. These *I. loihiensis* also carried an integrated *Inovirus* genome present at high circular copy number, but unlike Mu, which requires increased transcription to replicate and transpose within a genome, Inovirus utilizes rolling circle genome replication from a single transcribed copy (**Figure 2H**; **Fig. S7C-D**). We observed that Mu transcript abundance scaled with Mu genome copy number, whereas Inovirus transcript abundance did not scale with Inovirus copy number, indicating that the Mu signal reflects genuine transcription rather than miscalled genomic DNA. Next we examined the infected *I. loihiensis* transcriptome. Compared to lysogenic cells, this rare late-stage lytic population showed an upregulation of genes associated with ribosomal demand (*uup*(*29*), *yjgA*(*30*)) and comparative downregulation of genes associated with cell envelope biogenesis (*uppS–lpxB*(*31*)) and chromosome maintenance and repair (*xerD–recJ*(*32*)), c-di-GMP signaling (*yuxH*(*33*)), metabolite repair (*nit1* (*34*)), a translational GTPase and nucleotide pyrophosphohydrolase (*lepA–mazG*(*35*)) (**Figure 2I**)

From these data comprising 188 insertion events, we reconstructed the sequence logo underlying Mu’s insertion preference (**Figure 2J**). This insertion site preference matched published reports, containing a preference for a T/A base pair centered within a 5-base-pair scar window. Finally, we asked whether inspection of the genomes could explain why the lytic infection had occurred in the v3 background. In v3, we noted that deletion of the iron cluster also removed a PfiAT antitoxin and dGTPase gene annotated by DefenseFinder(*36*) (**Figure 2K**). One plausible hypothesis is that the loss of one or both of these defense loci in the v3 background facilitated entry into the lytic cycle. Together, these results illustrate how the direct observation of bacterial multiomes can be used to detect rare events, dissect the insertional preference of an actively replicating phage, and resolve the bacterial-phage immune interface.

### Generating complete single-cell genomes from an extreme environment

Many molecular methods developed in the laboratory fail when applied to environmental samples due to the presence of molecular inhibitors (*e*.*g*., ions and organic matter). However, capsule-based methods are robust across environmental samples because they dialyze out inhibitors and separate cells from mineral complexes while retaining nucleic acids. We thus applied meta-cap-WGS and meta-cap-GTC to a sediment sample from a methane seep from Mocha Island, off the coast of Chile. Microbes in this environment form consortia in which anaerobic methane oxidation is coupled to sulfate reduction. The two reactions are partitioned across organisms, forming a metabolic circuit that underlies the bioenergetics of the community.

After pre-processing the sediment, we sequenced 5,512 capsules with meta-cap-WGS, of which 4,421 contained microbial genomes. Sequenced at a median depth of 227,425 reads per capsule, these had a median completeness of 82.1% as estimated by CheckM2 (*37*), and 2,784 of these were high- or medium-quality assemblies (CheckM2 completeness ≥50%, contamination <10%). These genomes were largely contiguous, with a median N50 of 18 kbp, together enabling the recovery of a median of 1,065 genes per genome (IQR 798–2,552). Using marker genes from the Genome Taxonomy Database (GTDB) (*38*), we assigned phylogenetic classifications to 3,790 of these microbes, 3,271 of which had sufficient bac120 or ar53 marker coverage for phylogenetic analysis, spanning 2 domains, 50 phyla, 85 classes, at least 187 orders, 443 genera, and 691 species (**Figure 3A-F**). Matches to published databases became more sparse at finer taxonomic ranks: 74% of classified genomes had a GTDB genus name but only 7% had a GTDB species, highlighting the ability of meta-Cap-WGS to recover and assemble genomes from poorly characterized microbes with high proportions of genes with unknown function. Accordingly, we found that 678 of the 691 species (98%) surveyed were candidate novel species, with 529 containing a high- or medium-quality member (**Figure 3B**; **Fig. S8**).

**Figure 3.**
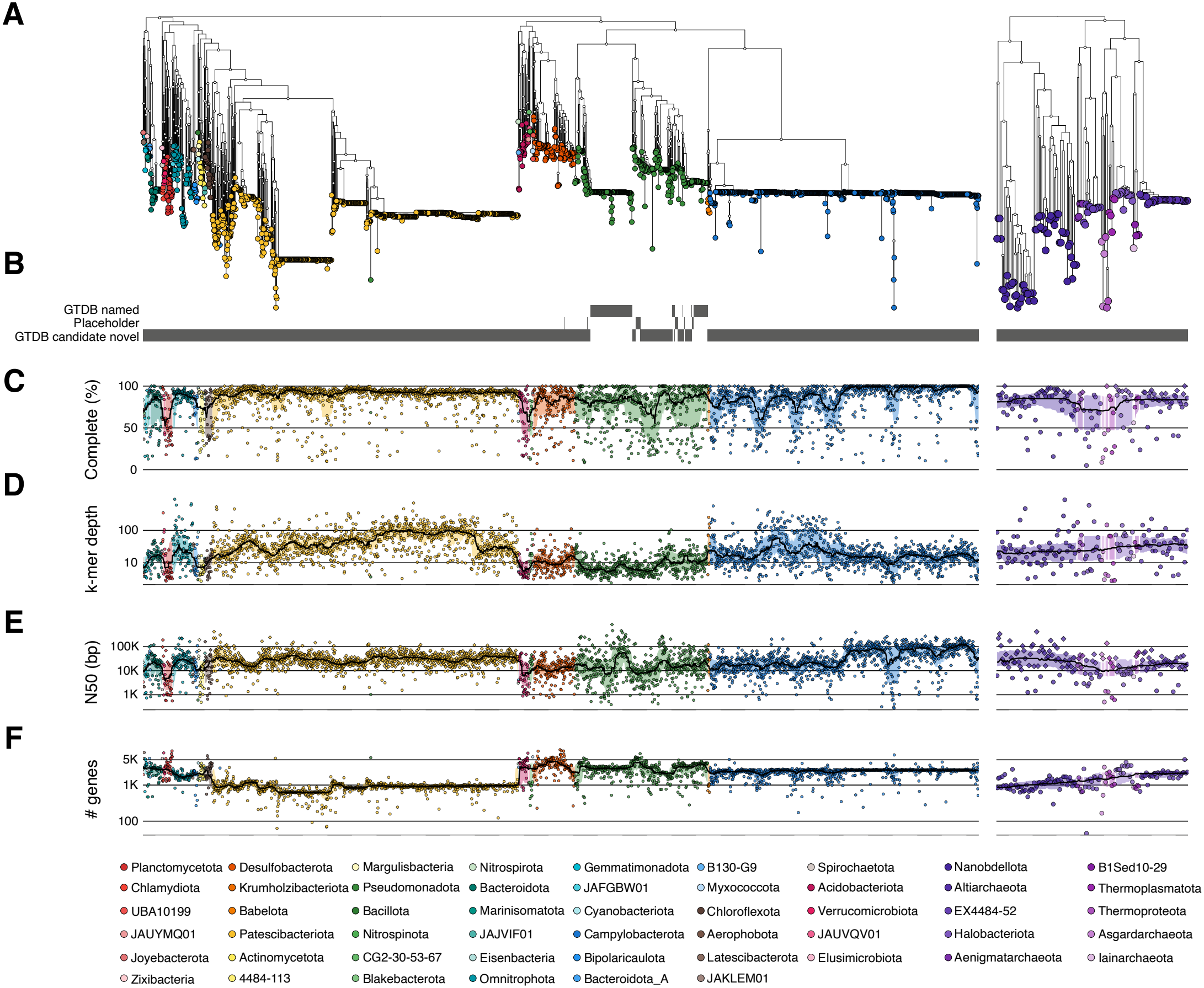
Capsule whole-genome sequencing of a methane seep. **(A)** Maximum-likelihood phylogenies of 3,121 bacterial (left) and 150 archaeal (right) single-cell genomes, built from GTDB bac120 and ar53 marker genes, respectively (IQ-TREE, LG+G4, midpoint-rooted). Genomes without a GTDB-Tk marker alignment and bacterial genomes with fewer than 30,000 reads were excluded. Outlined circles mark nodes with SH-aLRT support ≥80% and ultrafast bootstrap support ≥95% (1,000 replicates each). Bacterial clades are colored by phylum, and archaeal clades are shown in shades of purple. **(B–F)** Per-genome summary statistics: **(B)** GTDB species novelty, **(C)** CheckM2 completeness, **(D)** mean k-mer depth, **(E)** N50, and **(F)** number of genes called by Prokka. Each single cell is plotted beneath its tip in the phylogenetic tree. The black line represents the rolling median, and the shaded band highlights the rolling interquartile range.

Moreover, for certain classes of bacteria (*e*.*g*., Patescibacteriota and Campylobacteria) we recovered microbial genomes that had average nucleotide identities exceeding 99.5%, indicating strain-level expansion in this environment and facilitating strain-level analyses. In addition to these bacteria, we assembled a number of diverse archaeal genomes, including: a member of the Halobacteriota that performs reverse methanogenesis and three new species of Heimdallarchaeia (Asgardarchaeota), including a 3.2 mbp genome assigned to the genus *Hodarchaeum*, adding to the sampling of the lineage from which eukaryotes are thought to have emerged (*39*). Finally, to assess whether the genomic signal of putative key biogeochemical functions could be captured, we looked for the presence or absence of various metabolic pathways often found in anoxic, methane-rich environments. Indeed, the gene *mcrA*, which is a marker gene for both methanogenesis and anaerobic methanotrophy, was found in 13 archaeal genomes; 12 of these were of the family Methanocomedenaceae (ANME-2a/b), indicating the prevalence of anaerobic methanotrophy in our sample. Sulfate reduction, identified via the marker gene *dsr*, was found in a non-overlapping set of 225 bacterial genomes, predominantly Desulfobacterota (134), with no genome carrying both *dsr* and *mcrA*. Recovering both members of this methane-consuming syntrophy, across two domains, indicates that meta-cap-WGS is capable of recovering taxa that are central to the biogeochemical functioning of an environmental community (**Fig. S9**).

### A viral arms race *in media res*

Among the capsules sequenced from the Mocha Island methane seep, a subset had high N50 and high sequencing coverage but remained unclassified by GTDB. We reasoned that these capsules could contain viral genomes that had been encapsulated, amplified, and sequenced. Classification of these genomes with geNomad (*40*) confirmed that many of these unclassified assemblies were free virions. In addition to free viral genomes, we reclassified contigs within assembled bacterial genomes to identify capsules containing both bacterial and viral DNA (**Figure 4A**). This scan yielded 1,091 free viral genomes and 1,006 bacterial genomes carrying at least 1 high-confidence viral contig (range 1-18), spanning 529 viral taxonomic units (99.5% ANI containment), including 484 singletons. Assembly size and N50 both displayed sharp peaks, at 242 kbp (N50 median 60 kbp) and 43 kbp (N50 median 34kbp), respectively, indicating capture of specific viral genomes and architectures. GeNomad flagged many individual viral contigs as low quality, a metric that correlated with contig length (**Fig. S10**). However, concatenating viral contigs originating from the same capsule uniformly improved estimated completeness, highlighting a unique advantage of this assay for phage analysis, and indicating that contig co-occurrence within a capsule provides information beyond assembled contigs.

**Figure 4.**
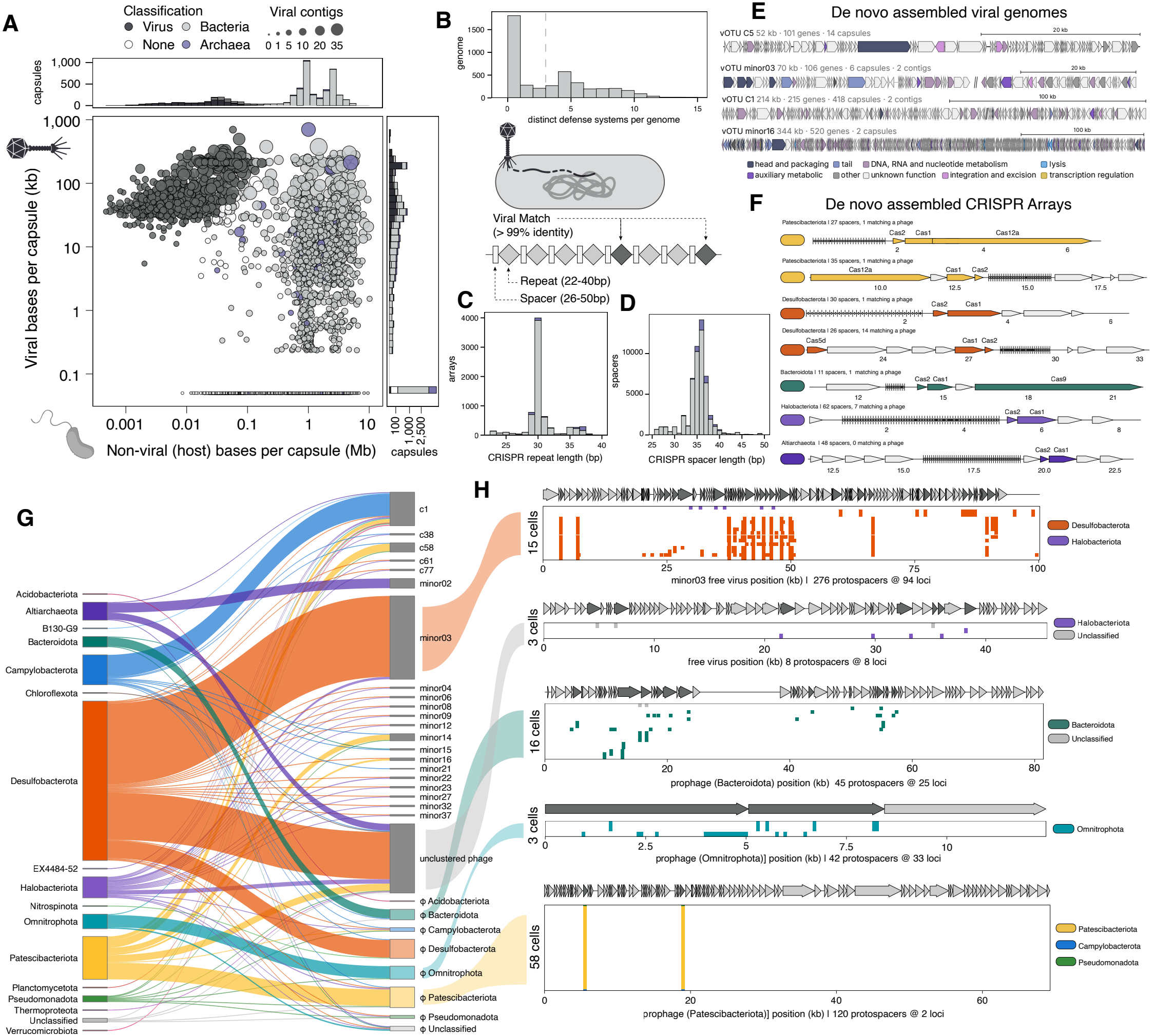
Joint reconstruction of single-cell CRISPR arrays and viral genomes. (**A**) Viral versus host assembly content for 5,512 capsules, with marginal histograms. Point size denotes the number of viral contigs per capsule, and fill indicates the capsule’s taxonomic classification. (**B**) Distinct anti-phage defense systems per cellular genome (DefenseFinder), including genomes carrying none; dashed line, median. (**C, D**) CRISPR repeat length per array (**C**) and spacer length (**D**), colored by host domain. Schematic: a phage infecting a cell and the resulting array of repeats and spacers, with shaded spacers matching a co-sequenced viral genome. (**E**) Examples of *de novo* assembled viral genomes. (**F**) *De novo* assembled CRISPR arrays in genomic context for seven single-cell genomes, one per host lineage. (**G**) Host-to-phage targeting network. Host genera (left, colored by phylum) are linked by protospacer hits to ANI-defined phage vOTUs (right, including integrated prophages, φ, labeled by the host phylum they sit in), with ribbon width proportional to the number of hits. (**H**) Protospacer acquisition maps for five viral genomes, one free phage (minor03) and four prophages with gene tracks for phages displayed above. Each box marks a position where a host protospacer matches, with rows displaying the host cells carrying that immunity, colored by phylum.

To survey the host–virus interface, we first searched our single cell genomes for defense systems using DefenseFinder(*36*). Most genomes encoded a single system, but a long tail carried multiple (mean 5.17, s.d. 3.24; **Figure 4B; Fig. S11**). Identified systems ranged from toxin–antitoxin pairs to adaptive systems including CRISPR in bacterial genomes (*41*), OMEGA effectors in bacteria and viruses, and VIPR (*42*) and TIGR (*43*) systems (**Fig. S12**). Further, we reasoned that because single-microbe assembly resolves CRISPR loci within individual cells, this would allow us to probe host–virus dynamics directly. Briefly, CRISPR-Cas systems integrate fragments of phage DNA into a repetitive locus composed of spacers (phage-derived targets) and repeats (structural elements). Transcription and processing of this array yield guide RNAs that direct a Cas nuclease to cleave matching sequences. The resulting array is a record of past infection and marks the sites within phage genomes that were targeted. Because these loci are repetitive and vary between cells, bulk metagenomic assembly tends to collapse them into a consensus sequence, making the reconstruction of individual arrays difficult. In our meta-cap-WGS data, we recovered 7,141 CRISPR arrays from archaeal, bacterial, and viral genomes in 1789 capsules, comprising 53,418 spacer records (**Fig. S13**). These arrays matched the expected configuration, with median characteristic spacer and repeat lengths of 36 bp and 30 bp (**Figure 4C–F**). Because we recovered viral contigs both as integrated prophage and as free environmental phage, we could match CRISPR-derived spacers directly to their targets, assigning phage–host specificity within individual cells (**Figure 4G**). Filtering for hits above 90% sequence identity, we mapped 523 spacers (0.98% of the total spacers) to genomes present in our dataset. This rate is consistent with the small fraction of environmental viral diversity captured in our dataset (**Fig. S13)**.

Phage clusters, grouped by average nucleotide identity (ANI), varied widely in host range. Some were highly restricted, such as phage cluster minor03 targeting Desulfobacteria with 93% specificity, while others, such as cluster c1, showed broad tropism across phyla despite exhibiting (within-virus) pairwise ANIs exceeding 99.1%. Spacer content across individual cells also revealed the dynamics of particular host–phage pairs, including repeated acquisition of spacers against the same phage within a single lineage or successful acquisitions that appear to have fixed within small populations (**Figure 4H**). The viral genes targeted by host spacers were enriched for hits against DNA methylases and large-subunit terminases both among within-sample matches and in a search of all host spacers against IMG/VR (**Fig. S13**). Together, these data show that *de novo* single-cell genome assembly pairs phage and host, tracks the dynamics of the microbial immune response, and resolves the sites at which individual phage are vulnerable.

### Pangenomic analysis of strain-level variation

Beyond taxonomic diversity, our dataset contained many single-cell genomes from the same strain. We analyzed 17 strain groups, defined by average-linkage clustering of k-mer containment ANI at 98.5% (median within-group ANI 99.4%). For each group, we combined two complementary views (**Figure 5A**). First, a gene-family pangenome was built with PPanGGOLiN (*44*) from the group’s near-complete genomes (≥ 90% completeness; 1,213 genomes across the 17 groups) to identify genes whose presence varied between cells. Second, whole-genome alignment of the group’s high-quality assemblies with progressiveMauve (*45*) anchored each variable segment to its flanking junctions and locus context.

**Figure 5.**
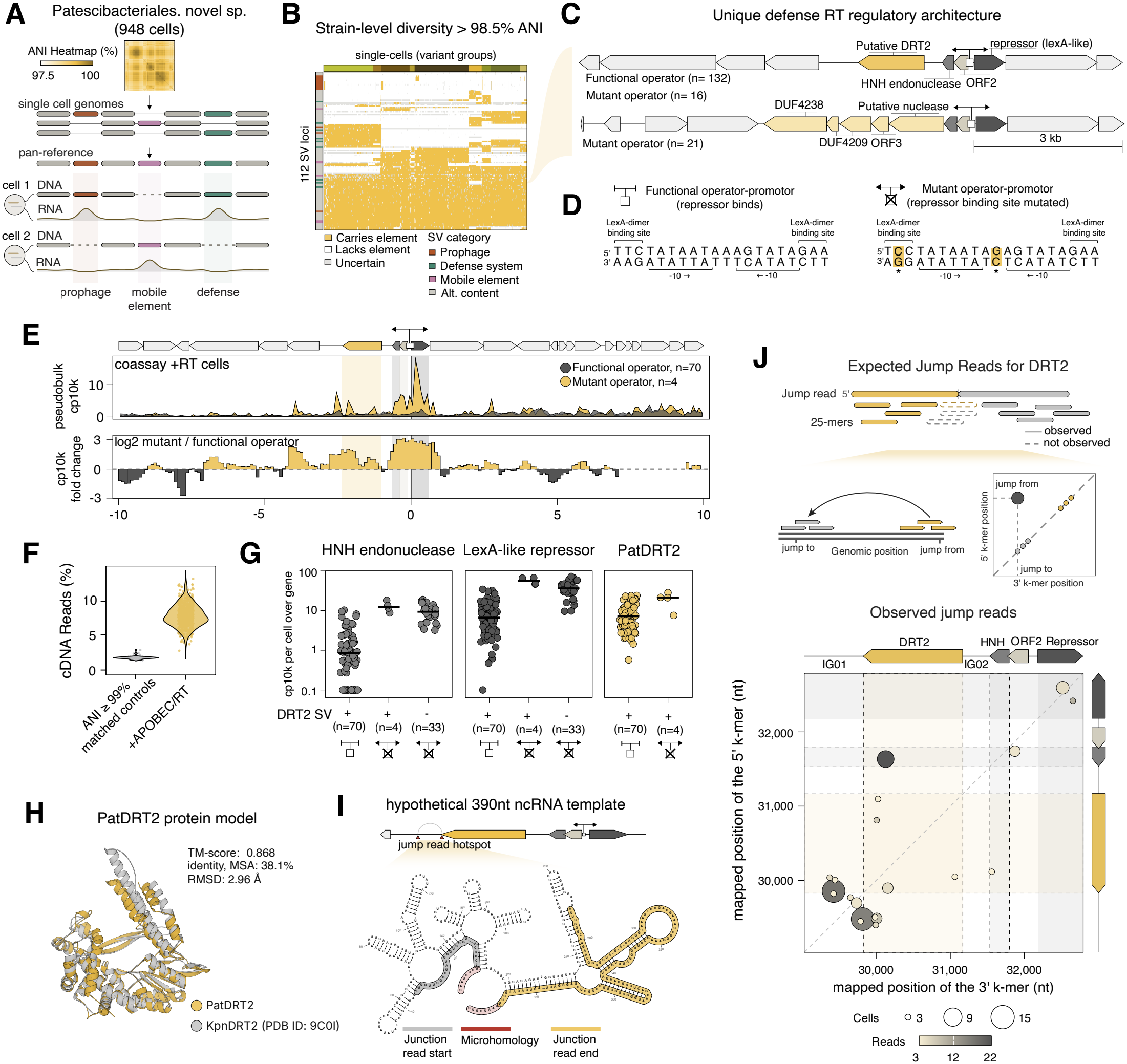
Study of a novel DRT2 regulatory architecture. (**A**) Schematic of pangenome construction and structural variant (SV) calling. (**B**) Heatmap where rows are SVs and columns are cells. The column color bar denotes clustered substrains, and the row color bar denotes SV type. (**C**) Two structural variant loci containing a LexA-like repressor and an operator regulatory sequence. (**D**) Depiction of the operator where a portion of the regulatory sequence is mutated (right). −10 and +10 sequences are labeled, as well as putative LexA-binding sites. Mutations highlighted in yellow. (**E**) Pseudobulk expression at the operator locus (top) or log_2_ fold change (bottom) in mutated operator sequences (yellow) or functional operators (dark gray). (**F**) Percentage of reads called cDNA per meta-cap-GTC cell (yellow) vs ANI-matched meta-cap-WGS controls (light gray). (**G**) Single cell expression of the HNH endonuclease, LexA-like repressor, or patDRT2 genes by locus carriage and operator state. Medians shown as thin lines. (**H**) AlphaFold3 model of patDRT2 aligned with KpnDRT2 (PDB ID: 9C0I, light gray). (**I**) ViennaRNA fold of the hypothetical non-coding RNA template defined by the most supported junction. Junction-spanning regions and microhomology are highlighted. (**J**) Top: schematic of a jump read where 5’ and 3’ 25-mers map to distant positions in the locus. Bottom: observed jump-read junctions in the DRT2 locus, plotted at the mapped positions of its 5’ and 3’ k-mers, sized by number of observed cells and colored by reads

Because each meta-cap-GTC capsule carries both the cell’s genome and its transcripts, these cells can effectively be genotyped and phenotyped from the same capsule. To do this, each meta-cap-GTC cell was first matched to its closest strain-level meta-cap-WGS reference genome (mean ANI 99.2%), and its reads were classified as cDNA or gDNA from their APOBEC editing signature. We then mapped reads from every cell in the group, meta-cap-WGS reads and genomic reads of meta-cap-GTC cells, to the group’s pangenome to detect structural variants in each cell, giving its strain genotype. Similarly, we then used the cDNA reads from meta-cap-GTC cells to measure gene expression as their phenotype. In every strain group, this revealed the presence or absence of discrete blocks of genes and their expression.

### A novel DRT2 locus in Patescibacteriota

Using the meta-cap-WGS and meta-cap-GTC data, we mapped a set of structural variants that were highly differentially expressed between cells (**Figure 5B**). Analysis of one variant revealed a regulatory locus organized around an apparent bidirectional LexA-family operator (**Figure 5C, D**). On one side of the operator, we found a LexA-family repressor, which could bind this sequence to control the bacterial stress response. On the other side, we found one of two alternative structural variants. One carried a putative DRT2 (patDRT2) gene identified by DefenseFinder, and the other, a set of unknown genes that includes a putative nuclease. In the bacteria where DRT2 has been described (*46, 47*), the DRT2 protein forms a complex with a non-coding RNA that initiates rolling-circle synthesis. The resulting concatemeric cDNA (ccDNA) contains a promoter that is transcribed and translated into a neo-protein that mediates abortive-infection programs.

In cells that showed differential expression, the operator carried single-nucleotide mutations that abolished the palindromic LexA-family binding site. AlphaFold3 models of the repressor dimer on the intact and mutated operator predict loss of the base-specific contacts at the mutated position, consistent with derepression of the locus (**Fig. S14**). In cells with a mutant operator, we examined the transcripts at this locus and observed high, bidirectional transcription, with the repressor and the element’s accessory ORFs among the most strongly induced genes in the genome (**Figure 5 E-G**; **Fig. S14**). Together, these results show that meta-cap-WGS and meta-cap-GTC can resolve the transcriptional consequences of single nucleotide variants in regulatory sequences of an uncultivated organism. To our knowledge, this is the first description of a DRT2 locus under the control of a LexA-family repressor, which is a master regulator of the bacterial stress response (**Fig. S14**).

To confirm the assignment as a DRT2, we used structural modeling and multiple-sequence alignment against multiple DRT families to test whether this protein was a DRT2 relative (**Fig. S15A**). Structural superposition of the modeled patDRT2 reverse transcriptase onto the previously described kpnDRT2 (*46*) gave a TM-score of 0.868 despite only 38% sequence identity across the alignment, identifying patDRT2 as a structurally conserved but sequence-divergent relative (**Figure 5H**). Further, phylogenetic analysis of DRT catalytic domains placed patDRT2 inside the DRT2 clade with maximal branch support (SH-aLRT 100% / UFboot 100%), nested among characterized DRT2 references (**Fig. S15B**). To test whether the protein functions as previously described, we looked for the three hallmarks of DRT2 activity: the non-coding RNA that templates reverse transcription, the signature of a hidden open reading frame (ORF) within the ncRNA, and the presence of “jump reads”, chimeric reads generated during rolling-circle synthesis (*46*). Using Minerva (*48*) for

RNA-contact prediction and RNAfold for secondary-structure prediction, we identified two highly structured regions at both the 5’ (IG02) and 3’ (IG01) intergenic sequences flanking the patDRT2 (**Figure 5I**; **Fig. S16A, B**). Minerva also revealed a stippled, repeating contact pattern in IG01, corresponding to a trinucleotide periodicity signature within the putative ncRNA (**S16C)**. To test whether this ncRNA could serve as a template for rolling-circle reverse transcription, we mapped jump reads across the locus using a k-mer-based approach (**Figure 5J**). Jump reads were concentrated in a hotspot within IG01, and their junctions were flanked by short microhomologies, consistent with the template switching described previously (*46, 47*) (**Figure 5J, I**). Beyond the expected jump reads, we identified a second recurrent class of jump reads spanning a short (87-amino-acid) HNH-containing open reading frame and the 3′ end of DRT2, mediated by microhomology. If transcribed and translated, this open reading frame would produce an in-frame fusion between two loci, resembling a spliced cDNA. This unexpected behavior of patDRT2 would be missed if the locus were studied in isolation, outside its native genomic context. By profiling uncultivated bacteria at single-cell genome and transcriptome resolution, our approach enables the direct observation of mobile defense systems such as DRT2 and their regulation in their native genomic context.

### A treasure trove of genomic diversity

These analyses surfaced many further examples of genomic variation that bulk sequencing would have missed. In an Arcobacteraceae (Campylobacterota) strain representing a novel species of genus JAIOSF01 (113 sub-strain genomes; 901 cells), we found a class of tRNA-targeting recombinases with low pairwise sequence identity but a shared structural fold, each associated with a specific tRNA target site. The resolution of meta-cap-WGS data lets us directly observe both native and integrated loci, the individual integrase cassettes present in each cell, and catalog the cargo carried by each system (**Supplemental Note 1**). In a Pseudomonadota strain of *Sulfitobacter pontiacus* (40 genomes; 323 cells), we assembled five complete plasmids, mapped their co-occurrence per cell, and inferred their copy number and degree of host adaptation within individual cells (**Supplemental Note 2**). Finally, in a Patescibacteriota strain (family UBA12075; 350 genomes; 1,190 cells), we tracked the active diversification of open reading frames by diversity-generating retroelements (DGRs). These elements, which introduce variation through an error-prone reverse transcriptase, targeted proteins spanning several functional classes. Scanning the wider community, we found DGRs in 261 cells across 11 phyla, with additional actively diversifying systems outside Patescibacteriota, providing a map of DGR activity across a largely uncharacterized bacterial phylum and beyond **(Supplemental Note 3)**. Together, these examples capture only a small fraction of the variation that single-cell data of this resolution can reveal.

## Discussion

The vast majority of the microbial world remains uncultivated and undescribed, making it an extraordinary reservoir of genetic diversity for discovering fundamentally new biological concepts, interrogating the host–virus interface, and mining new molecular tools. To date, most sequencing-based methods for profiling microbes have operated in bulk, producing fragmented, population-averaged views of microbial life. These data have been invaluable for defining species, predicting protein structures, annotating operons, and mining metagenomes, but they obscure the genomic context that links genes within an organism and leave the extent of cell-to-cell heterogeneity underappreciated.

Previous single-amplified-genome methods have offered either near-complete genomes at low throughput or incomplete genomes at high throughput. Meta-cap-WGS instead recovers highly complete, contiguous, and evenly amplified genomes at scale, spanning bacteria, archaea, and viruses directly from environmental samples. This is enabled largely by the SPC platform, which allows genomic protocols to be applied modularly across taxa with widely differing lysis requirements. In addition to genome sequencing, we also introduce a paired RNA–DNA co-assay (meta-cap-GTC) that measures transcription in uncultured organisms alongside their genome, giving a coarse but organism-resolved view of expression. With it, we measured tRNA expression relative to genomic tRNA content, detected active phage infections and linked them to a host immune response, and observed the derepression of a DRT2 locus by single-nucleotide variants in its operator.

As these approaches scale, we anticipate deeper explorations of poorly sampled lineages, paired surveys linking genomes to their environmental context, and the reconstruction of transcriptional responses to environmental shifts or host–pathogen interactions across the tree of life. Further, as more cells are captured, pseudotemporal snapshots across diverse genotypes and conditions will reveal the shared regulatory logic of organisms across disparate sequence and environmental contexts. Ultimately, directly observing genomes in conjunction with other functional modalities across diverse lineages will move us toward a more general understanding of cell biology and aid in resolving sequence-to-function relationships within genomes.

## Acknowledgements

We thank members of the Srivatsan lab and the 2 Frontiers Project for critical reading and feedback. This research was supported by the Genomics & Bioinformatics Shared Resource (RRID: SCR_022606), which is funded by the Fred Hutch/University of Washington/Seattle Children’s Cancer Consortium (P30 CA015704). Assistance for computing was provided by the FHCC IT - Scientific Computing team, supported by NIH grants S10-OD-020069 and S10-OD-028685. This work was supported in part by an NIH/NHGRI Genome Training Grant fellowship to S.R.S. (2T32HG000035-31 and 5T32HG000035-32), grant support from Inkfish Medical. S.R.S is funded by FFST through the AI BioDesign Initiative. We also acknowledge COPAS COASTAL ANID FB210021 and FONDECYT 1251543 to G.L.J. and N.Z.C.

## Author Contributions

S.R.S. and S.R.S. were involved in the initial planning and conceptualization of the project. S.R.S. designed and performed the majority of the experiments. E.K.F. collected the samples with guidance from N.Z.C. and G.L.J. S.R.S. designed the analyses with input from D.B.L. and S.R.S. The manuscript was written by S.R.S. and S.R.S., with input from all co-authors.

## Data Availability

All data can be accessed via SRA when hold is released (BioProject: PRJNA1571064)

## AI Use

We disclose the use of AI assistants (Claude Code/Claude Anthropic, Codex/ChatGPT OpenAI) during this work. These tools were used to assist with analysis, code, and to edit and refine the language of the manuscript. AI-generated code was reviewed and tested, by the authors, and all text was reviewed and edited by the authors. AI tools were not used to generate, or interpret the underlying data, nor to produce scientific claims or conclusions.

