## Supplemental Information and Notes for "Complete single-cell multiomics spanning the microbial tree of life"

### Supplemental Note 1: Structural variation mediated by tRNA-targeting recombinases.

The Arcobacteraceae pangenome group carried 189 variable loci across 564 cells, including prophages, plasmids, mobile elements, and defense systems (**SN1 Fig. 1.1A, B**). We found that 8 variable loci contained a common architecture, consisting of a tyrosine recombinase at one terminus, an adjacent cargo block, and direct repeats delimiting the insertion site where they could be resolved (6 of 8) (**SN1 Fig. 1.1C**). Each was integrated immediately beside a tRNA or tmRNA gene. Individual elements were carried by 13 to 370 cells and absent from the remainder, such that a given site was occupied in some cells and vacant in others despite 96.7–99.9% ANI between cells (median 98.7%). These tyrosine recombinases appear to be a recurrent source of structural variation within this Campylobacterota population, acting at a small number of fixed, reusable insertion sites.

Tyrosine recombinases of this class are known across bacteria, archaea and their viruses to mobilize integrative conjugative elements, prophages and integrons, frequently integrating at tRNA genes (*1*, *2*). Six of our eight systems carried an amino-terminal arm-binding domain, characteristic of the complex integrases. All eight retained the nucleophilic tyrosine, and five retained the complete catalytic pentad. Further, we found that these systems were not variants of a single integrase. Pairwise sequence identity ranged from 16.6% to 68.0%, while their predicted structures had similar folds with a median TM-score of 0.558 (**SN1 Fig. 1.1D,E**). The cargo mobilized by these systems was largely uncharacterized: of 47 cargo ORFs across the eight cassettes, 25 carried no functional assignment, and defense systems were the largest annotated class at 7 ORFs, contributing 12.2 of 32.9 kbp of cargo sequence despite accounting for 15% of its ORFs (**SN1 Fig. 1.1F**) Assignment of these integrases against published subgroup models placed five of the eight recombinases within previously described subgroups: abYR-F0089, abYR-01238 and abYR-F0449 in Int_SXT, whose members are integrases of integrative conjugative elements, genomic islands and phages, and sYR-01570 and sYR-F0611 in Int_BPP-1, a smaller subgroup of phage integrases. Integrases of these subgroups are known to drive their elements into specific conserved locations, including the 3' flanks of tRNA genes (*1*). Although these integrases could be assigned at the subgroup level, we could not find a characterized relative of any of these integrases. The closest matches in Swiss-Prot ranged from 24 to 36% sequence identity, while the closest matches in UniRef50 ranged from 48 to 62% identity. These matches included unannotated proteins from Campylobacterales, Arcobacteraceae and other Epsilonproteobacteria (**SN1 Fig. 1.2**).

We next examined where these systems integrate and how consistently they target those sites. Across cells, each recombinase exclusively occupied a single target, with all 16 to 102 of its tRNA-anchored copies lying beside the same tRNA or tmRNA species, whereas a control non-recombinase mobile-element protein from the same genomes was spread across three targets, with its most common accounting for 73% of copies **(SN1 Fig. 1.3)**. Two of the six target tRNA species were each used by two distinct recombinases, revealing two different modes of mutual exclusion. At tRNA-Cys(gca), which is present as a single genomic copy, abYR-F0449 (235 of 542 cells) and abYR-F0802 (290 cells) competed for the same physical site and never co-occurred (0 of 542 cells). In contrast, tRNA-Asn(gtt) is present in two independent genomic copies, and each associated recombinase was restricted to one copy: sYR-01570 integrated only at copy 1 and sYR-F0611 only at copy 2. Although integration at separate loci would allow a cell to carry both elements, co-carriage occurred in only 1 of 519 cells (364 carrying sYR-01570 alone, 145 carrying sYR-F0611 alone, and 9 neither) (**SN1 Fig. 1.4**). Comparing their broader genomic backgrounds showed that sYR-01570 and sYR-F0611 carriers differed at 115 of 187 other variable loci (Fisher's exact test, BH $q < 0.05$), indicating that they represent distinct sub-lineages within the population rather than interchangeable states of a single background. Unlike tRNA-Cys(gca), mutual exclusion at tRNA-Asn(gtt) therefore cannot be explained by physical competition for one insertion site, and instead reflects either separate lineage histories or an incompatibility between the two elements. Together, these observations highlight how meta-cap-WGS genome resolution can separate site-specific insertion dynamics of mobile elements from underlying sub-lineage structure within an uncultured natural population, distinctions that would otherwise be collapsed in bulk assemblies.

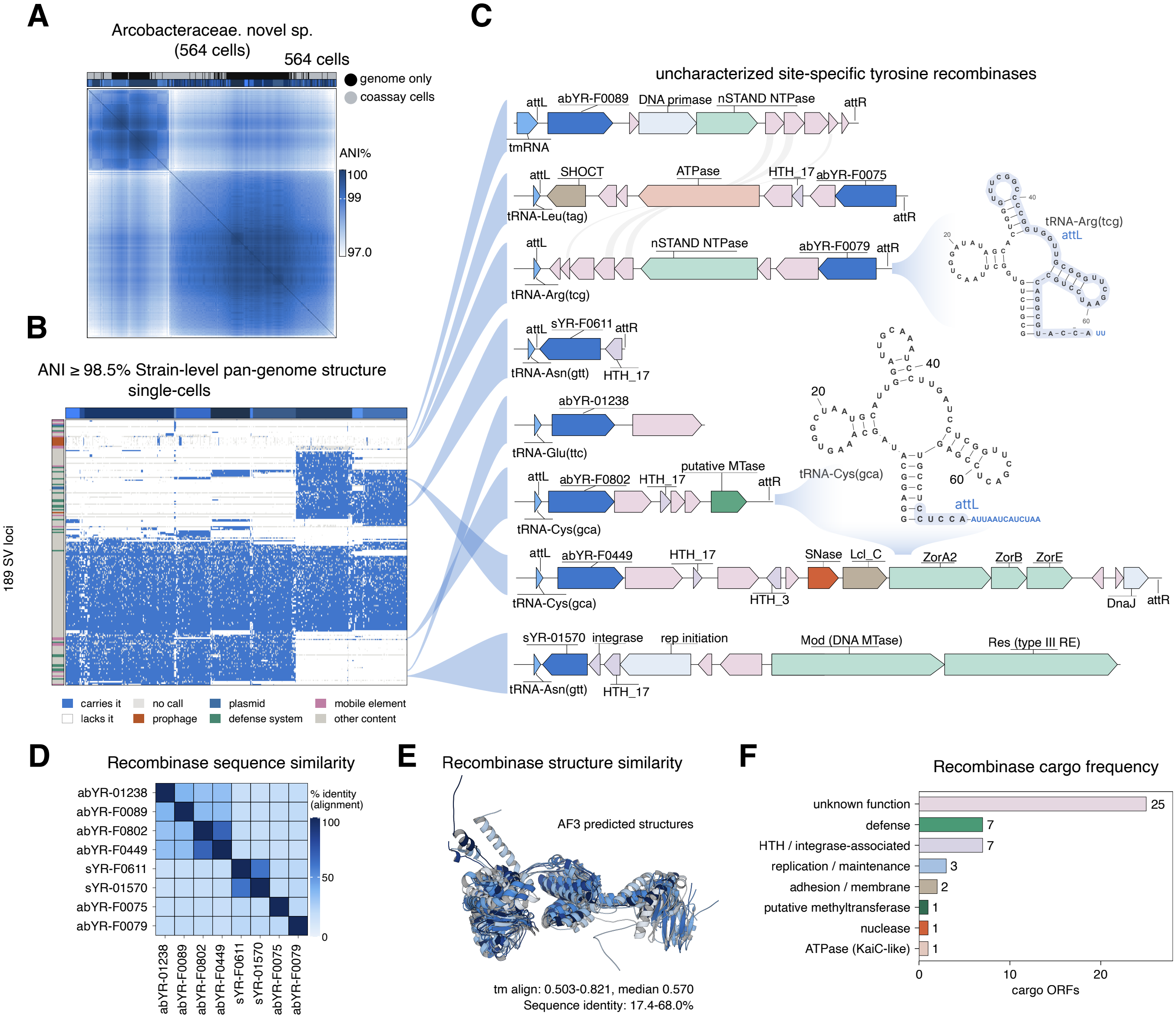


**Supplementary Note 1 Figure 1.1: Structural variation mediated by tRNA-targeting recombinases. (A)** Pairwise ANI between the 564 single-cell genomes of strain group SVG03 (Arcobacteraceae, novel species), ordered by ANI clustering (containment ANI, mean of both directions). The bar above marks meta-cap-WGS and meta-cap-GTC cells. **(B)** Carriage of 189 structural-variant loci (rows) across the single cells of the strain group (columns; ANI ≥98.5%), colored by call. The left color bar gives each locus's category, and the top color bar gives the cells' SV groups. **(C)** Locus diagrams of diversity-driving, site-specific tyrosine recombinases, each inserted at a tRNA or tmRNA gene. attL and attR mark the element boundaries, and cargo genes are colored by functional class, as defined in (F). Ribbons link each element to its row in (B). **(D)** Pairwise amino-acid identity among the eight recombinases (MAFFT L-INS-i; identity over columns where both sequences are ungapped). **(E)** Superposition of predicted structures of the eight recombinases onto one anchor, with pairwise TM-scores reported. **(F)** Cargo genes across the eight elements by functional class (Pfam, DefenseFinder or structure-based annotation).

---

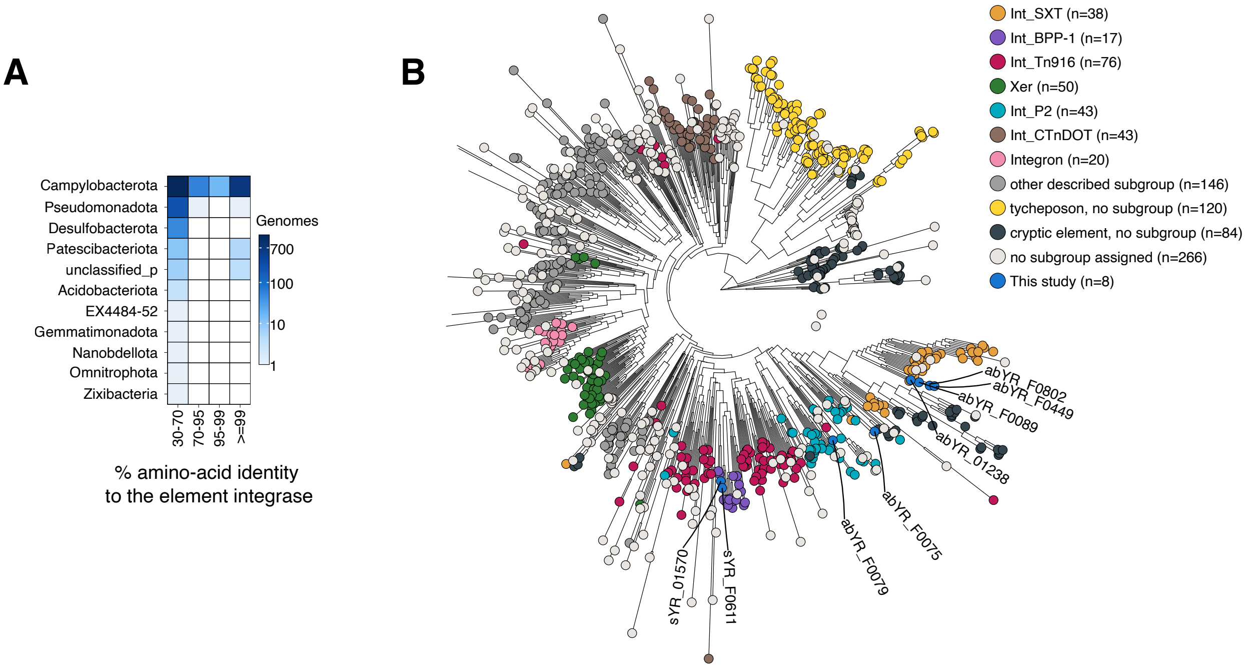


**Supplementary Note 1 Figure 1.2: Tyrosine recombinase placement. (A)** Homologs of the eight tyrosine recombinases in genomes outside the SVG03 pan-genome strain group, by host phylum and binned by amino-acid identity to the element integrase (DIAMOND, ≥30% identity over ≥70% of the query; best hit per integrase per genome). Fill denotes the number of integrase–genome hits (log scale). Genomes from capsules split into multiple bins are excluded. **(B)** Maximum-likelihood tree of tyrosine recombinases (IQ-TREE, Q.PFAM+F+R9, 1,000 ultrafast bootstrap and 1,000 SH-aLRT replicates; midpoint-rooted), built on the alignment of Hackl et al. (2023) with the eight integrases of this study added. Tips are colored by their Smyshlyaev et al. (2021) subgroup (best-scoring of 20 subgroup profiles at gathering thresholds); the integrases of this study (n=8) are in blue. Two long-branch reference tips (root-to-tip distance >3× the median) are omitted for display.

---

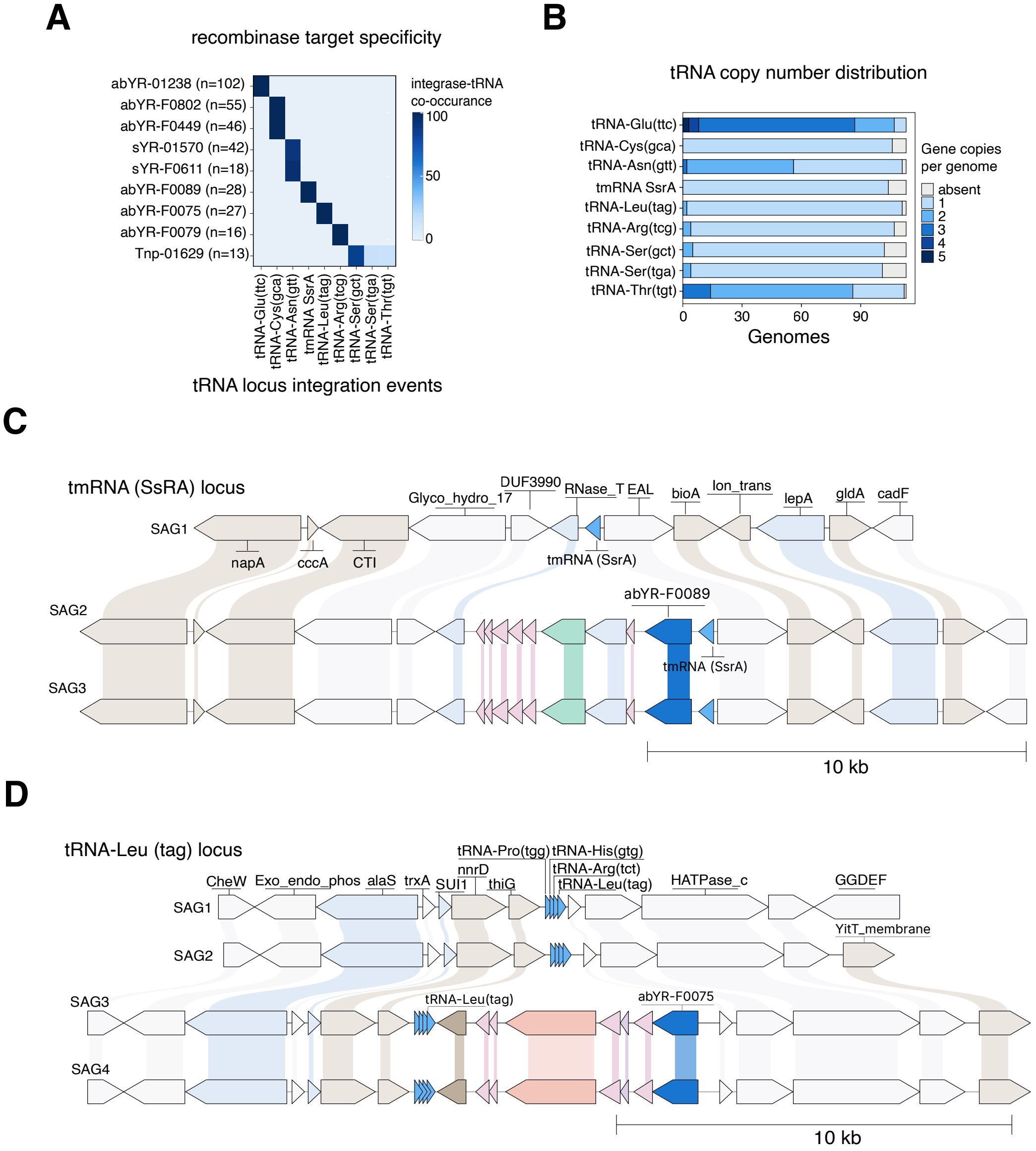


**Supplementary Note 1 Figure 1.3: Target specificity of the element recombinases.** **(A)** Co-occurrence of each recombinase family (n = genomes carrying the family) with each tRNA or tmRNA integration site (columns). Values are calculated as the fraction of genomes in which the family sits at that site, among genomes where the pair could be observed (the family and the RNA gene both present, and the family's copy on a contig carrying a tRNA). Pairs never observed together are drawn as 0. **(B)** Copy number of the tRNA and tmRNA genes used as integration sites by the element recombinases, across 113 single-cell genomes. tRNA and tmRNA genes were called with ARAGORN through Prokka. Each bar shows how many genomes carry each number of copies. "Absent" corresponds to no copy being called in that genome. **(C)** The tmRNA (SsrA) locus in single-cell genomes without (SAG1) and with (SAG2, SAG3) the abYR-F0089 element inserted at the tmRNA gene. **(D)** The tRNA-Leu(tag) locus in single-cell genomes without (SAG1, SAG2) and with (SAG3, SAG4) the abYR-F0075 element. In (B) and (C), ribbons connect homologous genes between neighboring genomes, and genes are colored by functional class.

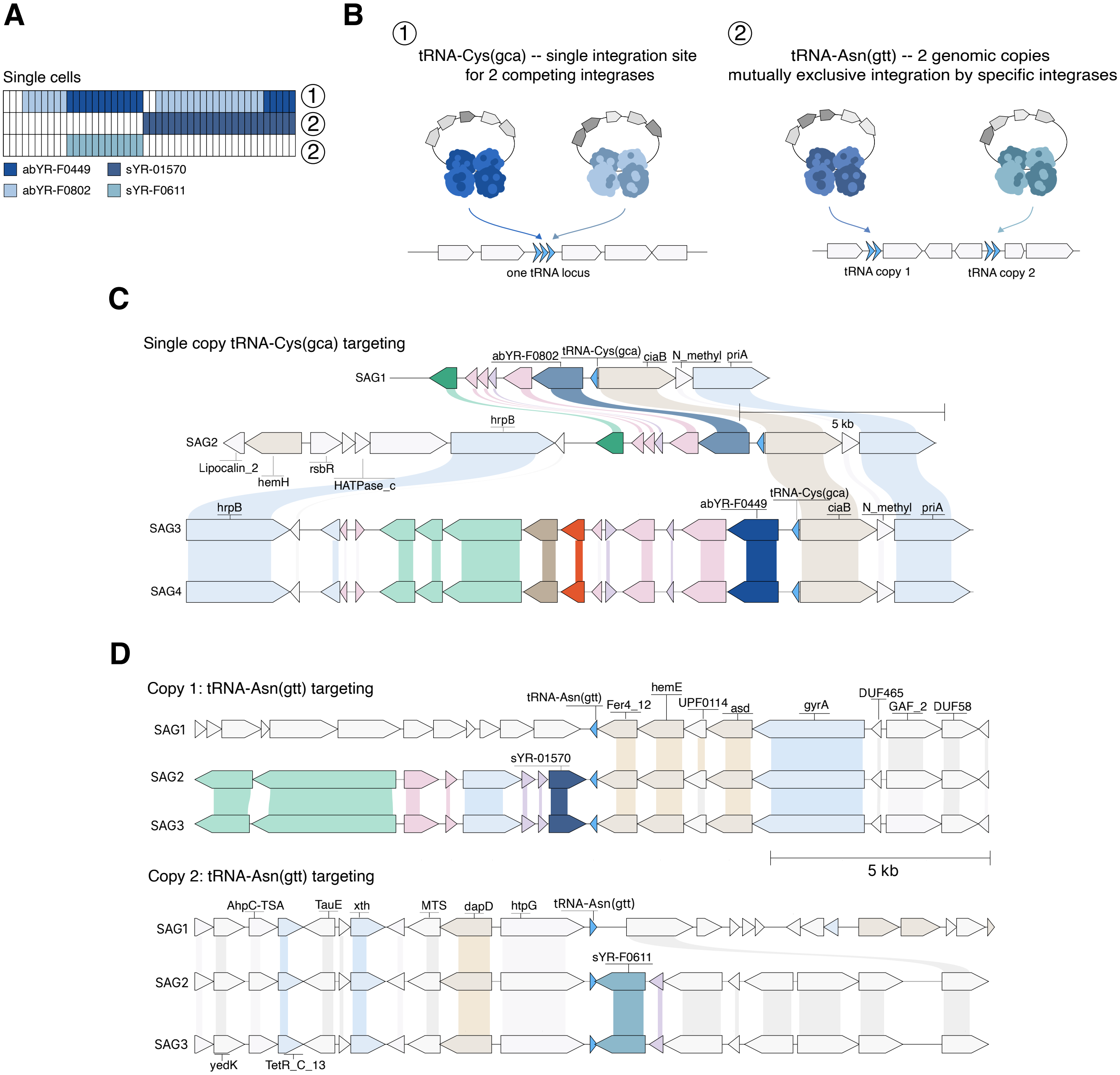


**Supplementary Note 1 Figure 1.4: Competing and exclusive integration at shared tRNA targets. (A)** Occupancy of three tRNA integration sites across 46 single-cell genomes (columns) in which both genomic copies of tRNA-Asn(gtt) were resolved. Pattern 1 indicated the single tRNA-Cys(gca) site, occupied by either abYR-F0449 or abYR-F0802. Pattern 2 indicates the two independent tRNA-Asn(gtt) loci, occupied by sYR-01570 at copy 1 or sYR-F0611 at copy 2. No genomes carry both tRNA-Asn integrases (24 with sYR-01570, 12 with sYR-F0611, 0 with both. **(B)** Schematic illustrating the two patterns: two integrases competing for a single tRNA-Cys(gca) site (1), versus two integrases restricted to separate tRNA- Asn(gtt) copies (2). **(C)** Locus comparisons at tRNA-Cys(gca) in single-cell genomes carrying abYR-F0802 (SAG1, SAG2) or abYR-F0449 (SAG3, SAG4) at the same insertion site. **(D)** Locus comparisons at tRNA-Asn(gtt) copy 1 (top) and copy 2 (bottom), showing unoccupied (SAG1) and occupied (SAG2, SAG3) sites for sYR-01570 and sYR-F0611, respectively. In panels (C) and (D), ribbons connect homologous genes between neighboring genomes, and genes are colored by functional class.

#### Supplemental Note 2: Domestication of plasmids in a native population

After constructing a pangenome from 215 *Sulfitobacter pontiacus* cells exceeding 98.5% ANI, we identified five structural variants called plasmids by GeNomad. These plasmids ranged widely in size, from P02 (324.5 kbp) down to P05 (6.9 kbp). Our initial single-cell assemblies broke the larger plasmids into several contigs. To complete each plasmid, we pooled reads across carrier cells to close assemblies as completely as possible. P02's pieces were co-carried in nearly every cell and tracked each other in coverage, consistent with a single molecule. The plasmids encoded diverse elements, including a flagellar gene cluster (P01), several metal uptake and resistance genes (P02), sugar-synthesis proteins (P03), and various plasmid segregation and replication systems.

Because meta-cap-WGS resolves single cells, we could examine how these plasmids co-occurred within the population and relative to the chromosome. Plasmid P04 was nearly universal, present in 131 of the 146 meta-cap-WGS cells, and accompanied the other plasmids no more often than predicted by random chance (permutation test, adjusted $p \geq 0.62$ for each pair). The remaining plasmids were not distributed independently: cells carrying P03 were enriched for P01 (odds ratio 3.5, adjusted $p = 0.012$) and for P05 (odds ratio 8.2, adjusted $p = 0.003$), and nine cells carried all five plasmids. Co-carriage did not track sequencing depth, suggesting that these plasmids are maintained together in part of the population, possibly within a shared sub-lineage. To ask how these elements were replicated, we used the ratio of plasmid coverage to chromosomal coverage within the same cell as a proxy for copy number. P01, P02, and P03 had median coverage close to that of the chromosome, consistent with single-copy plasmids, while P04 showed clearly elevated coverage, indicating that it is a high-copy plasmid. P05 had median coverage about half that of the chromosome, likely reflecting its short length and the small number of cells carrying it.

As a measure of how recently each plasmid was acquired, we examined GC content and codon usage. Plasmids long resident in a host genome tend to converge toward the chromosome's sequence composition. We observed that the two largest plasmids, P01 and P02, closely matched chromosomal GC usage, while the smaller P03, P04, and P05 increasingly deviated in both GC content and GC content at third codon positions (GC3) in coding genes. Together, these coverage and composition analyses support a model in which P01 and P02 are single-copy plasmids with host-like sequence composition, P03 is single-copy but compositionally distinct, and P04 is a high-copy plasmid that, like P05, deviates strongly from the chromosome, consistent with more recent acquisition. More broadly, these data illustrate the kinds of mobile-element analyses made possible by meta-cap-WGS, where plasmids can be tracked directly inside their host cells instead of inferred from bulk assemblies.

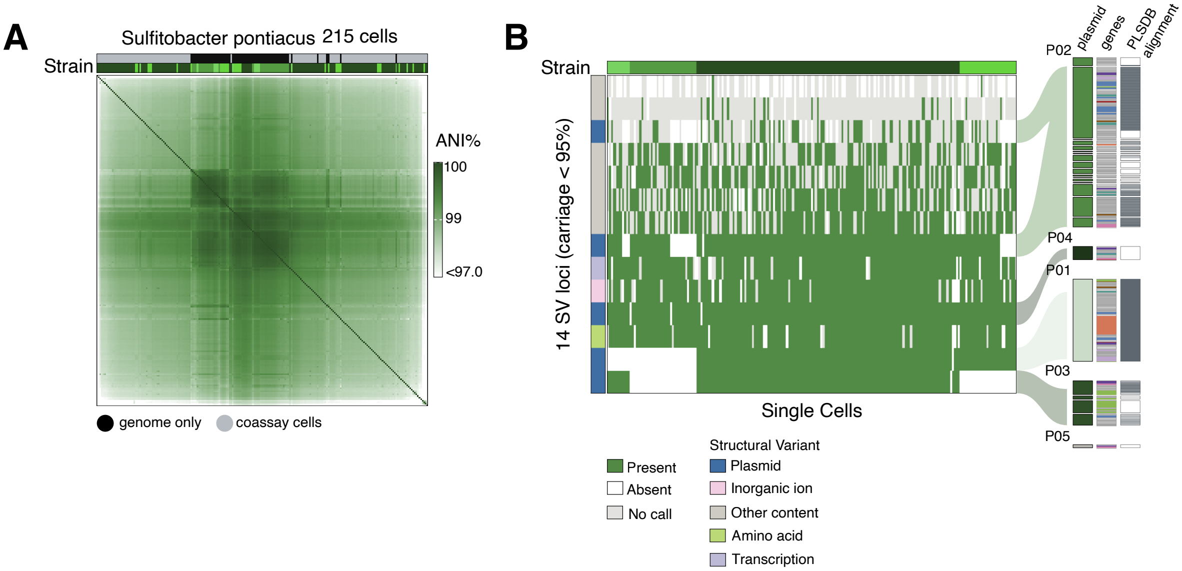



**Supplementary Note 2 Figure 2.1: Structural variant discovery in Sulfitobacter pontiacus.** (**A**) Pairwise ANI (mean of both directions) between 215 *Sulfitobacter pontiacus* single-cell genomes, ordered by average-linkage clustering on ANI. Top bar denotes meta-cap-WGS (genome only) versus meta-cap-GTC (coassay) **(B)** Carriage of the 14 loci that vary across cells, with the left bar denoting each locus' functional class. Ribbons link each plasmid row to its position on to-scale maps of the five plasmids (P01 to P05), drawn with their genes colored by function and the share of PLSDB relatives aligned along each plasmid. P05 was not recovered by pangenomic analysis but was recovered from the geNomad plasmid scaffolds, and therefore has no linked row.

---

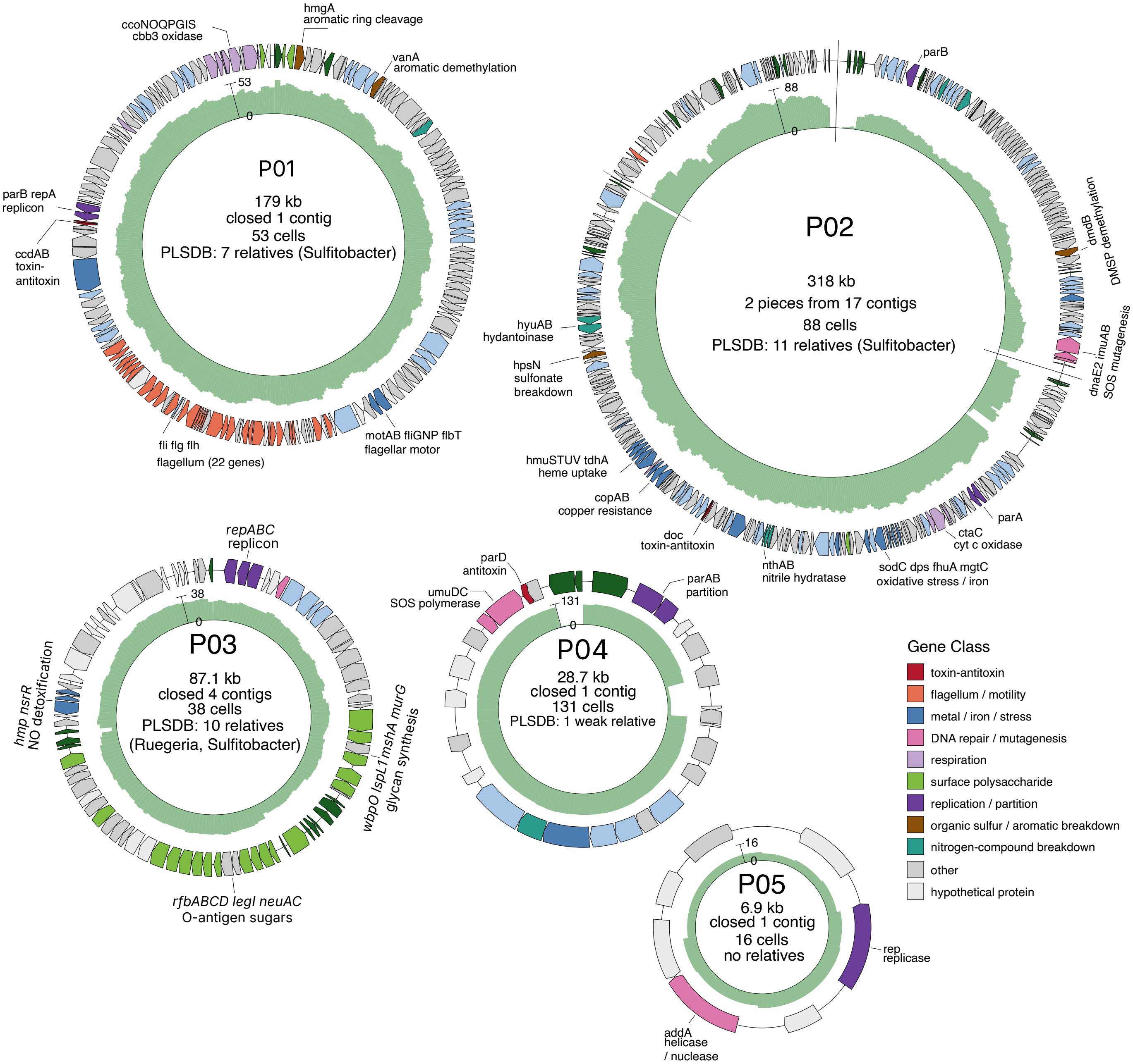


**Supplementary Note 2 Figure 2.2: Genetic maps of 5 plasmids found in Sulfitobacter pontiacus.** Each map is labeled with the plasmid's length, the contigs it was assembled from, the number of carrier cells, and the number of related plasmids in PLSDB. The outer ring displays genes colored by functional class, assigned from eggNOG-mapper KEGG orthology and Prokka gene annotations. The inner ring denotes, for each 500 bp window, how many carrier cells assembled a contig covering that region of the plasmid, from 0 to the total number of carriers (scale bar). In P02, black tick marks show the two regions between assembled pieces that no read or contig spans, and the gray tick marks show a join across a 283 bp repeat that is resolved only by junction-spanning read pairs (n=1,482, 0 on contig scale bar). PLSDB relatives are database plasmids with detectable sequence similarity; a weak relative has no alignment of 1 kb or longer.

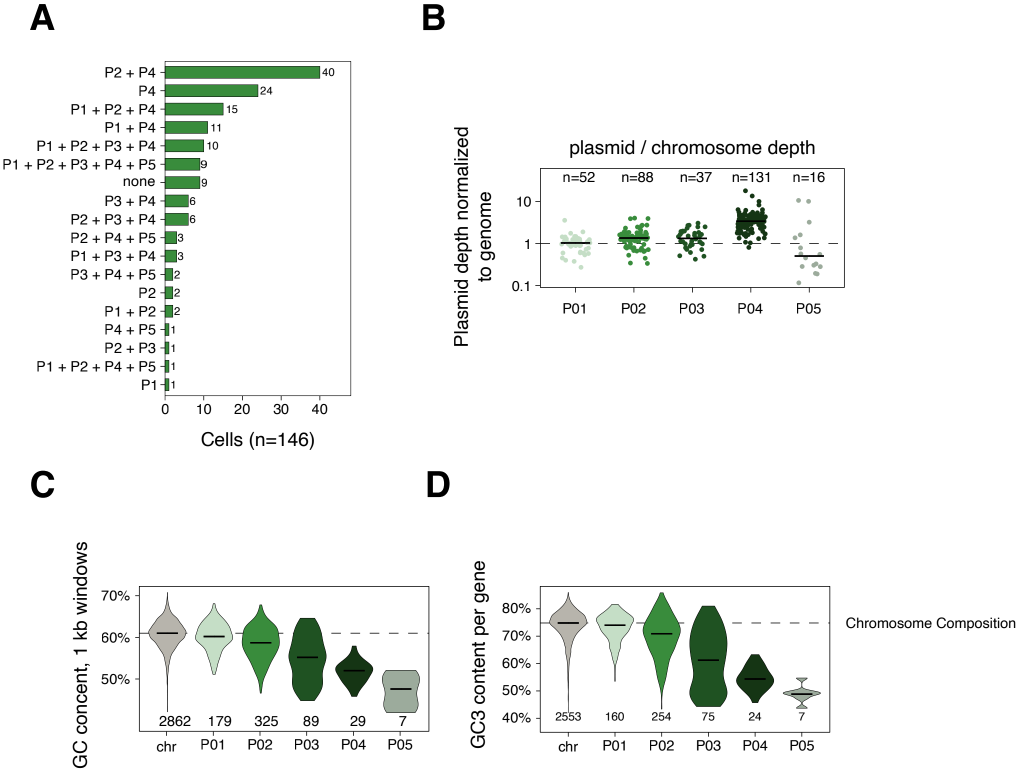



**Supplementary Note 2 Figure 2.3: Carriage, copy number and base composition of the five plasmids.** (**A**) Combinations of plasmids carried per meta-cap-WGS cell (n=146). A plasmid is counted as carried in a cell when positive for the corresponding pangenome module call (P01-P03) or when aligned reads cover ≥ 50% of the assembled element when a module is absent (P04, P05). (**B**) Copy number of each plasmid in its carrier cell, as median plasmid depth over median chromosome depth in 1 kb bins (log scale); bars mark medians, and the dashed line marks equal depth. (**C**) GC content in 1 kb windows and (**D**) GC3 per gene for the chromosome and each plasmid, with the number of windows (C) or genes (D) below each violin. Bars within violins mark medians, and the dashed line marks the chromosome median.

### Supplemental Note 3: A survey of diversity generating retroelements (DGRs).

Diversity-generating retroelements (DGRs) use adenine-specific reverse transcription to hyper-diversify variable repeat domains in target proteins, enabling rapid adaptation of surface and interaction machinery in uncultured microbes. To map DGRs across the seep community, we searched every non-viral cell encoding a reverse transcriptase for template and variable repeat pairs whose mismatches fell specifically on template-region adenines. We recovered 388 putative DGR loci across 261 cells, grouping into 64 distinct systems (reverse transcriptases clustered at ≥90% amino acid identity), with all but one confined to a single phylum (**Supplementary Note 3, Figure 3.1A, B**). DGRs were strongly enriched in CPR and DPANN lineages: Patescibacteriota accounted for 225 of the 261 DGR-carrying cells (18.6% of all meta-cap-WGS Patescibacteriota cells), and Nanobdellota carried DGRs in 9 cells (14.3% of recovered cells in that phylum). By contrast, Campylobacterota, the most abundant phylum in the dataset (1,489 cells), carried only a single DGR. Most variable repeats were found within proteins lacking recognizable Pfam domains (144 loci across 66 proteins), followed by adhesion and ligand-binding proteins (Lcl_C; 130 loci) and P-loop ATPases (AAA_5; 75 loci) (**Supplementary Note 3, Figure 3.1D**).

To determine which of these DGRs were actively diversifying in the population, we compared variable-repeat sequences across all cells carrying the same system. Among the 13 systems detected in two or more cells, 5 showed allelic variation across cells, 3 carried an identical allele in every cell, and 5 lacked sufficient coverage to call (**Supplementary Note 3, Figure 3.1C**). Notably, the most prevalent system, found in 98 Patescibacteriota cells, was invariant, suggesting an inactive or fixed element. Conversely, active systems harbored up to 9 distinct alleles across 11 cells of the same genus, with every amino acid difference mapping to a codon containing a template adenine (**Supplementary Note 3, Figure 3.2**). Together, these results show how meta-cap-WGS separates actively diversifying DGRs from widespread but static loci, enabling a readout of ongoing sequence diversification directly across co-occurring cells in the environment.

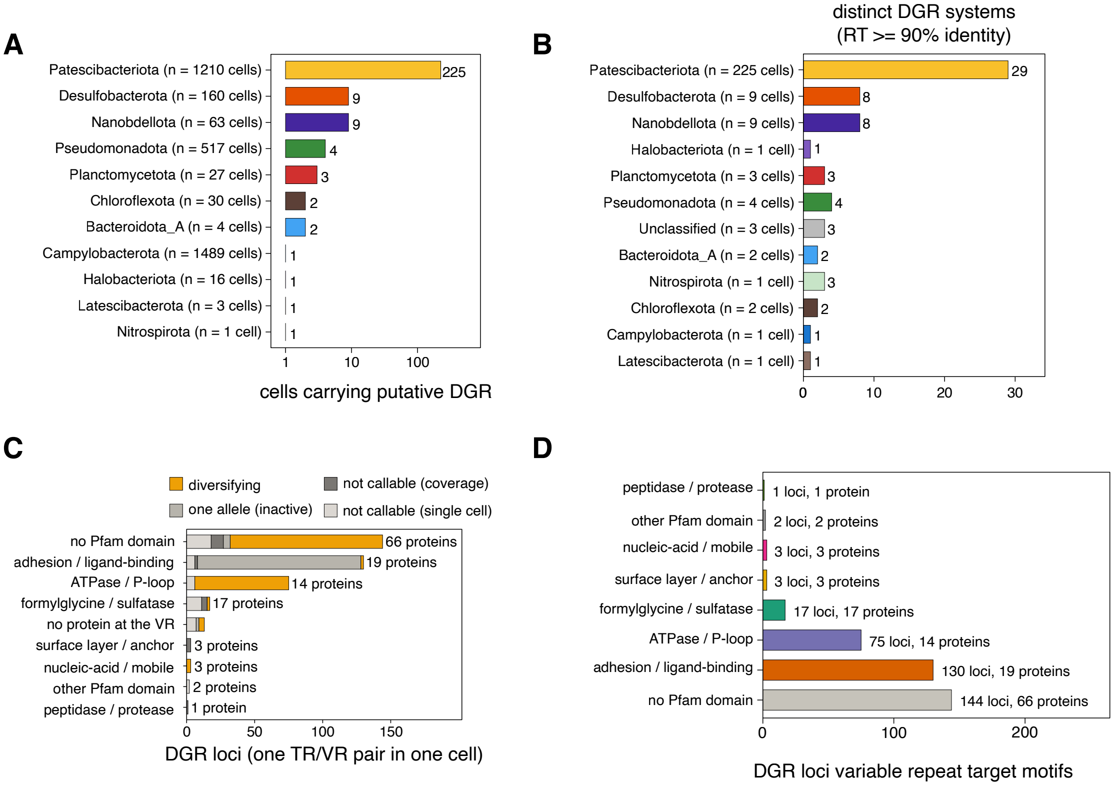


**Supplementary Note 3 Figure 3.1: Discovery and distribution of diversity-generating retroelements and**

**their targets. (A)** Cells carrying a putative DGR per phylum (log scale, n = phylum's total cell count). A putative DGR is defined as a reverse transcriptase (RT) next to a template/variable repeat (TR/VR) pair whose mismatches fall on template adenines (≥7 adenine mismatches, $p \leq 10^{-6}$). **(B)** Distinct DGR systems per phylum, with RTs clustered at ≥90% amino acid identity (n = DGR-carrying cells). **(C)** DGR loci (one TR/VR pair in one cell; n=388) per VR target class, colored by the activity of each locus's system, called by comparing VR alleles across the reads of its carrier cells. **(D)** DGR loci per VR target class, assigned from the target protein's Pfam-A domains. Labels give loci and distinct target proteins. Targets with no Pfam domain are hypothetical proteins.

---

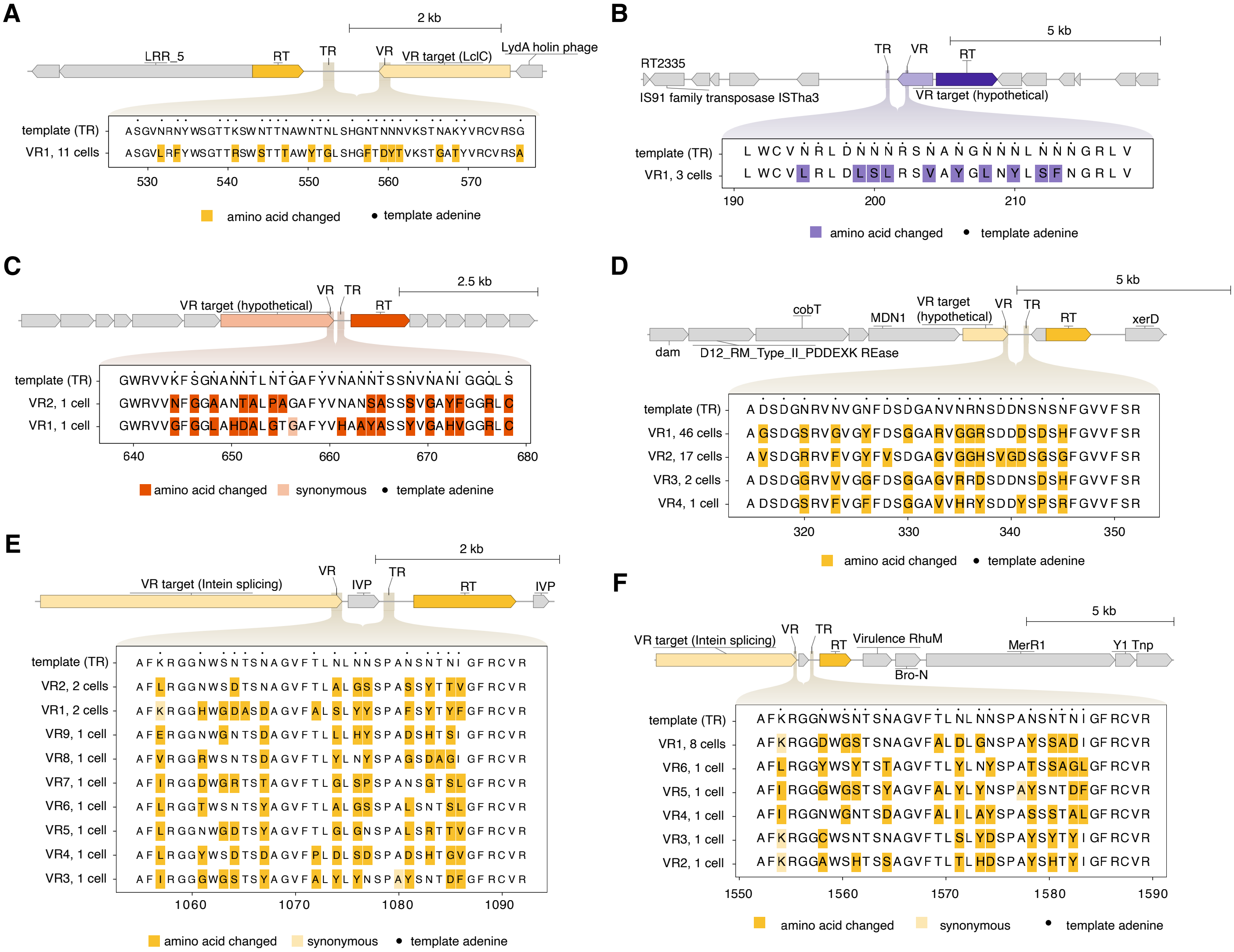


**Supplementary Note 3 Figure 3.2: Examples of DGR activity at single-cell resolution.** Each panel shows a DGR locus (top) and the VR alleles of the cells that carry it (bottom), translated and aligned to the template (TR). Rows are distinct VR alleles, with the number of cells carrying each. Shaded residues differ from the template (dark, amino acid changed; light, synonymous). Dots mark codons containing a template region adenine. Numbers are residue positions in the VR target protein. **(A, B)** Inactive systems, in which the VR differs from the template but every cell carries the same allele: **(A)** Patescibacteriota (n=11 cells) and **(B)** the archaeal phylum Nanobdellota (genus UBA153, n=3). **(C–F)** Diversifying systems, in which cells of the same genus carry different VR alleles: **(C)** Desulfobacterota (*Desulfacyla*, 2 alleles, n=2), and Patescibacteriota genera **(D)** DAOWHZ01 (4 alleles, n=66), **(E)** JAGLIN01 (9 alleles, n=11) and **(F)** VMTK01 (6 alleles, n=13). In C–F, every residue that varies between cells is encoded by a codon containing a template region adenine.

---

### Methods

#### Bacterial strains and culture

Three-species experiments used Escherichia coli BL21 (DE3) (NEB; C2527H), Bacillus subtilis strain 168 (ATCC; 23857), and Vibrio natriegens NC7 (Addgene; Bacterial strain #215356). Cultures were grown to mid-exponential phase, and OD600 was recorded immediately before encapsulation. Cell concentrations were estimated from OD600 using conversion factors of $8 \times 10^8$ cells $mL^{-1}$ per OD unit for E. coli and B. subtilis and $1 \times 10^9$ cells $mL^{-1}$ per OD unit for V. natriegens. B. subtilis was inoculated as an overnight culture and subcultured to ensure cells were actively growing at the time of encapsulation; stationary-phase B. subtilis cultures were avoided because sporulating cells were refractory to downstream lysis. The members of the community were first established as isolates by the 2 Frontiers project. The subset comprising Kocuria palustris, Bacillus subtilis, Agrobacterium tumefaciens, Bacillus safensis, Comamonas aquatica, and Pseudomonas_E kermanshahensis, were cultured in nutrient broth (3 g/L beef extract, 5 g/L peptone), Escherichia coli BL21 cultured in standard LB, and Pseudomonas sp. B10, Psychrobacter alimentarius and Idiomarina loihiensis, cultured in ½ YTSS (2 g/L yeast extract, 25 g/L tryptone peptone, 24 g/L Instant Ocean sea salt mix). Each strain was grown separately, OD600 measured, and strains pooled by volume to approximately equalize input cell number.

#### Encapsulation in semi-permeable capsules (SPCs)

Cells were encapsulated on the Onyx platform from Atrandi Biosciences. The core mix contained 50 µL Core reagent, 32.5 µL TB, 5 µL 1 M DTT, and 12.5 µL photoinitiator reagent (100 µL final); the shell mix contained 50 µL Shell reagent with the diluted cell pool brought to volume with TB (100 µL final). Cell suspensions were diluted 1:20 to 1:50 in TB and loaded to target 150K cells total (~50,000 cells per strain in a 100 µL run), corresponding to a mean occupancy well below one cell per capsule to minimize multiplets. After capsule polymerization, emulsion breaking, and a wash in 1x PBS, capsules were suspended in 1000µL of ice-cold methanol and stored at -20C.

#### Single-cell whole-genome amplification and library construction

Before Amplification, SPCs were first pelleted (1000g for 1 minute in a cooled benchtop centrifuge), and methanol was removed and replaced with 1 mL of capsule wash buffer (CWB: 10mM Tris/HCl pH 7.5, 0.1% Triton-X). This was followed by 3 more washes with CWB.

MDA was performed using the Single-Microbe DNA Barcoding Kit (Atrandi Biosciences; CKP-BARK1) as described previously (*3*). Briefly, SPCs were washed in 1 mL of 1× Wash Buffer 1 (CRP-WA; Atrandi Biosciences). Cells were lysed by adding 100 µL Atrandi Lysis Buffer (2× lysis buffer supplemented with 100 mM DTT) to 100 µL packed capsules, which were then rotated for 15 min at room temperature. Capsules were washed five times in Neutralization Buffer (Atrandi Biosciences; CRP-NB1) and three times in CWB. After the final wash SPCs were adjusted to 150µL with distilled water and the following components were added: 97.5µL nuclease free water, 37.5µL 10x WGA Reaction Buffer (Atrandi Biosciences; CRP-WGB1), 37.5µL dNTP mix (Atrandi Biosciences; CRP-DNTP1), 18.75µL of Primer Mix (Atrandi Biosciences; CRP-PRM1), 3.75µL of 0.1M DTT, 3.75µL 10% Pluronic F-68, 18.75µL of WGA polymerase (Atrandi Biosciences; CRP-WGP1) and 7.5µL of WGA Enhancer (Atrandi Biosciences; CRP-WGE1). The reaction mixture was incubated for 15 minutes at 45ºC on a thermomixer, followed by an incubation at 65ºC for 10 minutes. After amplification, SPCs were pelleted and washed 3x with 1 mL of CWB.

PTA was performed using the Bioskryb Resolve v2 kit (Bioskryb Genomics; PN 100545). Samples were pre-lysed in capsules by adding 100 µL Atrandi Lysis Buffer (2× lysis buffer supplemented with 100 mM DTT) to 100 µL packed capsules and rotated for 15 min at room temperature. Capsules were washed five times in Neutralization Buffer (Atrandi Biosciences; CRP-NB1), followed by 2× washes in CWB and a final wash in 1x volume of Cell Wash Buffer (Bioskryb Genomics; PN 100002). PTA was performed in-capsule using the BioSkryb ResolveDNA kit at 10× reaction scale with 100 µL packed SPCs. Lysis master mix 1.68µL L1 (Bioskryb Genomics; PN 100522), 0.12µL L2 (Bioskryb Genomics; PN 100016), 1.2µL L3 (Bioskryb Genomics; PN 100523) per 10 µL packed SPCs were added and incubated for 20 min at room temperature. After incubation, 5.4µL R1 (Bioskryb Genomics; PN 100521) and 0.6µL R2 (Bioskryb Genomics; PN 100527) were added per 10 µL packed SPCs. Reactions were incubated at 30 °C for 150 min and then heat-inactivated at 65 °C for 5 min. After amplification, SPCs were pelleted and washed 3x with 1 mL of CWB.

**Combinatorial indexing:** Directly after amplification and washing, a small aliquot of SPCs was stained with SYBR Green (Thermo Fisher Scientific; S7563) and imaged to ensure DNA amplification. End repair and A-tailing were performed directly after in capsules as follows: 100 µL packed SPCs, 14 µL end-prep reaction buffer, and 6 µL enzyme mix (Atrandi Biosciences; CRP-EPE1, CRP-EPB1), incubated at 20 °C for 30 min, then at 65 °C for 30 min. Capsules were pooled and washed three times in 1 mL CWB. For all library constructions, Col1, Col2, and Col3 from the barcoding module (Atrandi Biosciences; CRP-PLT1) were used to differentiate reaction conditions. For each round, SPCs were resuspended in 60 µL of 10x Ligation Buffer (Atrandi Biosciences; CRP-LGB1) and 20µL of Ligation Enzyme (Atrandi Biosciences; CRP-LGE1) and brought to a final volume of 300µL with distilled water. 10µL of master mix was distributed to each well, and ligation was performed for 1 hour at room temperature on a plate shaker. After ligation, 40µL of 1x Stop Buffer (Atrandi Biosciences; CRP-SB1) was added to each well, and the mixture was incubated for 5 minutes at room temperature. SPCs were then pooled, washed 5x with 1x CWB, and resuspended in a ligation mix again before redistribution to the next set of barcoding wells. This process was repeated for a total of 4 rounds. After the final ligation, SPCs were stained with SYBR Green, and fluorescent SPCs were counted on a hemocytometer.

**Index PCR:** A variable volume of SPCs with a fixed estimated cell count was removed from the pool, and distilled water was added to each to bring the final volume up to 50µL. 1µL of Release Reagent (Atrandi Biosciences; CRP-RR1) was then added, and the SPCs were allowed to incubate at room temperature for 5 minutes until fully dissolved. Next, 40µL of room-temperature SPRI beads (Beckman Coulter; B23319) were added to the released SPC solution (0.8x volume ratio). The bound fraction was eluted in 27µL of distilled water, and 1µL of the eluate was quantified using the Qubit High Sensitivity Assay kit (Thermo Fisher Scientific; Q32851). Following this, 7µL of 5x Fragmentase buffer (NEB; B0349) and 2µL of Fragmentase (NEB; M0348) were added to 26µL of eluted DNA on ice. The reaction was mixed and incubated for 8 minutes on a pre-warmed thermocycler at 37ºC before incubation at 65ºC for 30 minutes. Following this, 30µL of Ligation Master Mix (NEB; E7648), 1µL of Ligation Enhancer (NEB; E7374), and 2.5µL of Ligation Adapter (Atrandi Biosciences; CRP-LGA1) were mixed into the reaction and incubated at 20ºC for 15 minutes before a 0.8x SPRI cleanup was performed. The DNA was eluted in 40µL and added to a master mix containing 50µL of Q5 Ultra Master Mix (NEB; M0544) and 10µL of P5/P7 primers (Atrandi Biosciences; CRT-PRM2). PCR was performed with the following program: 98ºC for 45 seconds, 15 cycles of: 98ºC for 20 seconds, 54ºC for 30 seconds, 72ºC for 30 seconds, final extension of 72ºC for 2 minutes. Libraries were then cleaned using a 2-sided SPRI cleanup (0.4x, 0.75x), quantified via Qubit High Sensitivity Assay, and visualized on the Tapestation D1000HS (Agilent Technologies).

Libraries were loaded on a P1 300-cycle NextSeq2000 kit (Illumina) at a loading concentration of 800 pM or loaded onto lanes of a NovaSeqX 10 billion read kit with the following read structure: Read1:155, Index1:10, Index2:10, Read2:155.

#### Meta-cap-GTC: metabolic RNA labeling with in-capsule APOBEC deamination

Approximately 100µL of capsules were removed from methanol and washed 5x in 1× CWB. Capsules were resuspended in cold 100 mM Tris-HCl pH 8.0 containing 0.02 U $µL^{-1}$ SUPERase-In (Thermo Fisher Scientific; AM2694) and centrifuged at 1,000 × g for 2 min at 4 °C. Pellets were then resuspended in 250 µL PBS containing 0.04% (vol/vol) Tween-20 and 0.125 U $µL^{-1}$ SUPERase-In, incubated for 5 minutes on ice, and centrifuged at 1,000 × g for 1 min at 4 °C. Capsules were resuspended in 250 µL cold permeabilization solution (final concentration of: 0.1M Tris-HCl pH 7.0, 50 mM EDTA, 0.25 U $µL^{-1}$ SUPERase-In, 5 mg $mL^{-1}$ lysozyme (Millipore Sigma; SAE0152), 500 U $mL^{-1}$ mutanolysin (Millipore Sigma; SAE0092), and 5% Triton X-100) and incubated in a thermomixer at 300–500 rpm, 37 °C for 30 min, then transferred to ice. 1mL of cold PBST (PBS + 0.024 U $µL^{-1}$ RiboLock RNase Inhibitor (Thermo Fisher Scientific; EO0382), 0.2% Tween-20) was added, and capsules were pelleted at 1,000 × g for 1 min at 4 °C. Capsules were washed three times in PBST, and after the final wash, buffer was aspirated to the original packed volume of ~100 µL.

Bacterial transcripts were polyadenylated in-capsule in a 100 µL reaction containing 80 µL packed SPCs, 2 µL SUPERase-In (20 U $µL^{-1}$), 10 µL 10× E. coli poly(A) polymerase reaction buffer, 5 µL 10 mM ATP and 5 µL E. coli poly(A) polymerase (NEB; M0276, 5,000 U $mL^{-1}$), and incubated at 37 °C for 30 min in a thermomixer. Capsules were washed three times in 1× CWB. Following polyadenylation, RNA was chemically converted in-capsule using APOBEC3A (NEB; M0648L). Reactions contained 80 µL packed SPCs, 6 µL APOBEC3A (16 U $µL^{-1}$), 10 µL 10× deamination buffer, and 4 µL water in a 100 µL final volume, and were incubated in a thermomixer at 37 °C for 2 h. Reactions were quenched by addition of EDTA to a final concentration of 50 mM, heat-inactivated at 70 °C for 10 min, and washed three times in 1× CWB. Following this, reverse transcription was performed in-capsule. Each 50 µL reaction contained 30 µL packed SPCs, 10 µL 5× RT buffer, 2.5 µL 10 mM dNTPs, 0.3125 µL Enzymatics RNase inhibitor (0.25 U $µL^{-1}$ final), 0.625 µL SUPERase-In (0.25 U $µL^{-1}$ final), 2.5 µL Maxima H Minus reverse transcriptase (200 U $µL^{-1}$; 10 U $µL^{-1}$ final), 2.5 µL poly-dT containing primer (5 µM final) and 0.625 µL random hexamer containing primer (1.25 µM final), with water to volume. Reactions were divided across 0.2mL tubes with the reaction number was scaled to match the SPC input volume. Primer sequences were: ACTGTGGACTCGTAATTTTTTTTTTTTTTTVN (polydT) and ACTGTGGTTATTCTGNNNNNN (random hexamer). Reactions were incubated at 23 °C for 15 min, followed by 50 °C for 60 min. For second-strand synthesis, 22.5 µL was removed from the 150 µL RT reaction supernatant and replaced with 15 µL NEBNext Second Strand Synthesis Reaction Buffer and 7.5 µL NEBNext Second Strand Synthesis Enzyme Mix (NEB; E6111S). Capsules were incubated at 16 °C for 60 minutes, washed three times in 1× CWB. After second strand cDNA synthesis, capsules were either held overnight in 1x Stop Buffer at 4 °C, or used directly as input into PTA as described above.

#### Single-capsule annotation pipeline

Every library in this study passed through one Snakemake workflow that converted a capsule's demultiplexed paired reads into a single row of a master metadata table. **Assembly:** Reads were assembled with SPAdes (--isolate, k = 21,33,55); the seep library (Figs. 3-5) was assembled with k = 21,33,55,77, and Figure 1 cells with ≥ 10× coverage were assembled with k = 21,33,55,77,99. **Completeness and contamination:** All capsules were passed through CheckM2. **Taxonomy:** Each capsule was classified from its assembly with GTDB-Tk (classify_wf, --skip_ani_screen, GTDB R226; bac120 or ar53) and cross-checked from its forward reads with SingleM (pipe, GTDB R226 metapackage). **Viral and plasmid contigs:** geNomad (end-to-end) was run on each capsule's scaffolds. **Genes:** Prokka (--compliant), with proteins assigned COG 2020 categories by DIAMOND blastp (--sensitive, --evalue 1e-5, best hit). Per-capsule results were collected into the master table and a gene-level table, from which all downstream analyses started.

#### Common procedures

**Read mapping:** Reads were aligned with BWA-MEM and processed with SAMtools (fixmate, sort, markdup), unless stated otherwise. **Average nucleotide identity:** ANI was estimated from k-mer containment (sourmash, k = 31) as $ANI = 100 \cdot C^{(1/31)}$. Containment in the two directions was symmetrized as stated for each analysis. **Phylogenetic inference:** Unless stated otherwise, sequences were aligned with MAFFT, sparsely occupied columns were removed, and trees were inferred with IQ-TREE under the model selected by ModelFinder (BIC), with 1,000 ultrafast bootstrap replicates and, where stated, 1,000 SH-aLRT replicates. **Protein structure prediction and search:** Proteins were folded with ESMFold2 (Biohub Forge API); proteins above the server's length limit were modeled with AlphaFold 3 (AlphaFold Server). Models were compared by Foldseek in TM-align mode and searched against PDB100, AFDB50, CATH50, and the ESM Atlas on search.foldseek.com (3Di+AA). Hits at $E < 10^{-10}$ were counted as strong. **Mixed capsules:** Capsules with CheckM2 contamination > 20% were split into sub-bins by tetranucleotide, coverage and GC clustering of their contigs, with SingleM as a check, and sub-bins were merged by GTDB genus (else family) and replaced the parent capsule before the analyses of Figs. 3-5. Capsules whose organisms could not be separated were removed.

#### Amplification performance and capsule purity (Figure 1B-F, Fig. S1).

To measure species purity, each capsule was aligned with BWA-MEM to a concatenated reference of the three species. A capsule was classified as single-species when one species held ≥ 90% of its reads and as mixed otherwise. Genome completeness was calculated as the percentage of the species reference covered at ≥ 1× in the capsule's own alignment, plotted against mean depth with the Poisson expectation (1 − e^(−x)) × 100 for perfectly uniform amplification, and N50 was taken from the SPAdes assembly of the same capsule; panels show up to 80 cells per dataset and species. To compare with published single-cell methods, reads from SAG-gel (mixed-culture series), MicrobeSeq, scMicrobe MDA and PTA, and sdMDA cells were downloaded from SRA and assembled with SPAdes in isolate mode under the same rule as in this study (k up to 99 for cells at ≥ 10× with reads longer than 99 bp, otherwise k up to 55), and N50 and completeness were computed at native depth against the species reference genomes.

#### Chromosome replication dynamics (Figure 1G-I, Fig. S2A-C, F-H).

Meta-cap-WGS libraries were aligned to their species reference, and per-cell depth was summarized in 5 kbp bins with mosdepth. For V. natriegens, the reference used was NC7 (Chr1; Chr2 NZ_CP141823.1). Within each cell, bin depths were normalized to the median of their chromosome and log2-transformed (*4*). Cells with ≥ 5× mean depth and ≥ 50% breadth on both chromosomes were retained. Origins were anchored on dnaA (Chr1 ori ≈ 0.7 kbp), and the parA midpoint (Chr2 ori = 895 kbp) and termini were placed at ori + L/2. These positions were checked against cumulative GC skew, the running sum of (G − C)/(G + C) over 5 kbp windows of the reference, whose minimum marks the origin and maximum the terminus. Per-cell peak-to-trough ratios were estimated with CoPTR (*5*).

To locate fork positions, each per-cell profile was smoothed with a centered 125 kbp rolling mean, and its derivative was further smoothed over 55 kbp. Fork edges were read from the derivative's extrema as the steepest depth drop in the left replichore and the steepest rise in the right. A chromosome was called bidirectionally replicating ("symmetric") when its two fork positions summed to within 300 kbp of its length. Within each cell's Chr2 inter-fork window, Chr2’s elevation was calculated as kilobases with smoothed log2 depth > 0.2 above the Chr2 median. Multifork replication was flagged from the smoothed derivative: drop and rise events exceeding a chromosome-specific prominence (5 and 8 $\text{log2} \cdot \text{Mb}^{-1}$ for Chr1 and Chr2) and separated by ≥ 600 kbp were counted, and a chromosome was called multifork when one replichore held ≥ 2 drops and the other ≥ 2 rises.

#### Reference-free two-chromosome coordination (Figure 1G, Fig. S2D,E).

Cells were clustered by coverage shape on each chromosome independently, and the two partitions were compared. The 5 kbp log2-normalized profiles were smoothed with a 125 kbp circular rolling mean (ends wrapped) and assembled into a cell × bin matrix per chromosome. Cells were clustered by Ward.D2 hierarchical clustering on a 1 − Pearson correlation distance to capture shape, and cut to K = 5. Agreement between Chr1 and Chr2 partitions was quantified by the Adjusted Rand Index against a null of permuted Chr2 labels (1,000 permutations) and displayed as a Chr1 × Chr2 confusion matrix. Robustness was assessed across smoothing windows (5, 15, 25, 51 and 101 bins) and K = 3–7. The Chr1 crtS locus (*6*), was placed by BLAST of the V. cholerae N16961 crtS (150 bp query, GenBank AE003852.1:817,950–818,100) against NC7 (blastn -word_size 7 -evalue 1). The alignment at Chr1 632,435–632,529 (87.5% identity over 96 bp) placed crtS at 632 kbp, in agreement with previous literature placement (*7*) using the same homology approach.

**Cap-RNA-seq and bulk RNA-seq benchmarking (Fig. S3, Fig. S5).**

To prepare bulk RNA-seq reference libraries, cells were pelleted and resuspended in 1 mL cold 100 mM Tris-HCl pH 8.0 containing 0.02 U $\mu L^{-1}$ SUPERase-In, then centrifuged at 5,000 × g for 5 min at 4 °C. Pellets were resuspended in 250 µL 0.04% (v/v) Tween-20 in PBS with RNase inhibitor, held 3 min on ice, diluted with 1 mL cold PBS + RNase inhibitor and centrifuged as above. Cells were permeabilized in 220 µL of 0.1 M Tris-HCl pH 7.0, 0.05 M EDTA, 0.25 U $\mu L^{-1}$ SUPERase-In and 2.5 mg $mL^{-1}$ lysozyme at 37 °C for 30 min, then transferred into 1 mL cold PBST and centrifuged at 5,000 × g for 5 min at 4 °C. Transcripts were polyadenylated in permeabilized cells in 100 µL reactions containing 80 µL cell suspension, 2 µL SUPERase-In, 10 µL 10× E. coli poly(A) polymerase reaction buffer, 5 µL 10 mM ATP and 5 µL E. coli poly(A) polymerase (5,000 U $mL^{-1}$), at 37 °C for 30 min. Cells were washed with 1 mL cold PBST and pelleted at 5,000 × g for 5 min at 4 °C. RNA was then purified on a Zymo column. Lysates were brought to 1× DNA/RNA Shield, an equal volume of RNA Lysis Buffer was added, and the sample was passed through a Spin-Away filter to deplete genomic DNA. The flow-through was mixed 1:1 with ethanol and bound to a Zymo-Spin IIICG column, treated on-column with DNase I (5 µL at 1 U $\mu L^{-1}$ in 75 µL DNA Digestion Buffer, 15 min at room temperature), washed with RNA Prep Buffer and RNA Wash Buffer, and eluted in 100 µL nuclease-free water.

Reverse transcription used the 50 µL formulation and primers described above, with the poly-dT primer at 5 µM and random hexamer primer at 2.5 µM final; 1.7–2.5 µL of purified RNA was used per reaction. Cycling proceeded as 23 °C for 15 min, then 50 °C for 60 min. Second-strand synthesis was performed in 80 µL reactions containing 50 µL first-strand product, 8 µL NEBNext Second Strand Synthesis Reaction Buffer, 4 µL NEBNext Second Strand Synthesis Enzyme Mix, and nuclease-free water, mixed on ice and incubated at 16 °C for 1 h with the heated lid at ≤40 °C. Double-stranded cDNA was purified with 1.8× SPRIselect beads (144 µL), washed twice with 80% ethanol, and eluted in ~50 µL water. Starting with 250 ng of purified double-stranded cDNA per sample, libraries were prepared with the NEBNext Ultra II FS DNA Library Prep Kit (NEB; E7805S) at a reduced reaction scale. cDNA was normalized across samples and made up to 10 µL with nuclease-free water, then fragmented by addition of 2.65 µL NEBNext Ultra II FS Reaction Buffer and 0.77 µL NEBNext Ultra II FS Enzyme Mix (13.4 µL total). Reactions were assembled on ice and fragmented at 37 °C for 9 min, followed by heat inactivation at 65 °C for 30 min with the lid set to 75 °C. Adaptors were ligated by adding 11.48 µL NEBNext Ultra II Ligation Master Mix, 0.38 µL NEBNext Ligation Enhancer, and 0.96 µL NEBNext Adaptor for Illumina (diluted 1:10) to the fragmentation reaction and incubated at 20 °C for 15 min with the heated lid off. USER enzyme (1.16 µL) was added, and the reaction was incubated at 37 °C for 15 min with the heated lid at ≥47 °C. Reactions were brought to 30 µL with nuclease-free water, purified with 0.8× SPRIselect beads (24 µL), and eluted in 24 µL nuclease-free water.

Libraries were indexed and amplified in 50 µL reactions containing 24 µL adaptor-ligated DNA, 25 µL 2× NEBNext Ultra II Q5 Master Mix, 0.5 µL of each i7 and i5 indexing primer, and 0.25 µL 200× SYBR Green, split across two tubes and monitored by qPCR. Cycling was 98 °C for 3 min; 7x cycles of 98 °C for 20 s, 60 °C for 30 s, and 72 °C for 45 s; and a final extension of 72 °C for 5 min. Amplified libraries were purified with two sequential 0.8× SPRIselect cleanups and quantified by Qubit and TapeStation. Cap-RNA-seq libraries were prepared as described for meta-cap-GTC above, with the addition of a DNase I treatment to deplete genomic DNA prior to polyadenylation, such that subsequent in-capsule amplification acted only on cDNA. Following permeabilization and the PBST wash, 100 µL of packed capsules were treated with 2 U DNase I (RNase-free; NEB M0303S) in 10 µL 10× DNase I Reaction Buffer (111 µL total) at 37 °C for 30 min. The reaction was stopped by addition of EDTA to a final concentration of 5 mM, and capsules were washed three times in CWB before proceeding to polyadenylation.

**Cap-RNA-seq processing (Fig. S3).**
Expression matrices were analyzed with Scanpy (1.11.5) independently for each species. Flagged doublets, cells with fewer than 200 reads or 100 detected genes, and rRNA and tRNA features were excluded before normalization. Because each cell carries a large expression-independent read floor that compresses dynamic range, cells were clustered on analytic Pearson residuals of the raw counts, using the 750 (E. coli, V. natriegens) or 850 (B. subtilis) genes with the highest residual variance. PCA, a 15-neighbor graph on 10 components, and Leiden clustering at resolution 0.5 were used. Reproducibility was assessed across Leiden seeds. To test for depth effects, cells were downsampled to 10,000 reads and re-clustered (three draws); each original cluster was followed to its best-matching new cluster and compared with a shuffled-label null. Replication state was estimated from transcript dosage by taking the ratio of reads for each cell on the origin-proximal to the terminus-proximal quarter of each replication arm relative to the species-pooled ratio, with origin and terminus placed at the extremes of cumulative GC skew. To assess reproducibility, genes were split into two alternating halves along the chromosome, the ratio was computed separately from each half per cell, and the two per-cell estimates were correlated across cells (Spearman) before comparing the full ratio across clusters.

**E. coli meta-cap-GTC read processing and classification (Fig. S4).**
Reads from each cell were aligned to the BL21(DE3) and plasmid reference with BWA-MEM, retaining multi-mapped reads. Each primary alignment was scored for APOBEC3A editing from its C-to-T content. Targetable sites were cytosines (guanines on the reverse strand) covered at base quality $\geq 20$, and alignments with fewer than five targetable sites were left unclassified. For each alignment with $n$ targetable sites of which $k$ were edited, the binomial log-likelihood ratio was computed as $\text{log LR} = k \cdot \log(\text{pcDNA}/\text{pgDNA}) + (n - k) \cdot \log[(1 - \text{pcDNA})/(1 - \text{pgDNA})]$, with $\text{pcDNA} = 0.040$ and $\text{pgDNA} = 0.002$, empirically derived as the editing rate of APOBEC and APOBEC-independent background across chromosomal bins. Read pairs (termed fragments) were scored as mates, as they contribute to two views of one molecule. Fragments were called cDNA at $\text{log LR} > 3$, a threshold set empirically from −RT cells to a false-positive rate below 1%. Called cDNA fragments were extracted by read header and re-aligned with STAR (--alignIntronMax 1 --outFilterMultimapNmax 50 --outFilterMatchNmin 50), duplicates were marked with SAMtools, and fragments were counted per gene with featureCounts (-O --fraction). Expression matrices were analyzed with Scanpy as described above or used in custom analysis as described in the following sections.

**Mock community RNA read processing and classification (Figure 2B-C).**
Each cell was aligned with BWA-MEM to its exact-strain long-read isolate reference (Plasmidsaurus, Oxford Nanopore, R10.4.1). C-to-T sites recurring across −RT cells at fixed coordinates, reflecting strain divergence and not editing, were masked using a leave-one-out panel of normals. Fragments were scored as above, with p(cDNA) and p(gDNA) measured per reference from the masked +RT and −RT C-to-T rates. Classifications were made once per fragment from both mates as above, with the threshold set per reference as the smallest log LR at which the −RT false-positive rate was at most 1%, computed exactly from the reference's −RT distribution of targetable sites and edits. A reference with fewer than two −RT controls took the mean of the measured thresholds, 1.857. Fragments scored as cDNA were re-aligned with STAR (--alignIntronMax 1 --outFilterMultimapNmax 50 --outFilterMatchNmin 50) and counted per feature with featureCounts (-O --fraction), and the −RT cDNA rate was carried as a per-gene background floor. Reads per cell were summarized by feature class (gDNA, CDS, rRNA, tRNA, ncRNA) to give the composition of each transcriptome.

#### tRNA supply and codon usage (Figure 2D-F, Fig. S6).

To compare tRNA supply with codon demand, tRNAs were called with tRNAscan-SE and counted from fragments classified as cDNA. Each fragment was assigned to the isotype-anticodon of the tRNA it overlapped and split equally when it overlapped more than one, giving the pool fraction of tRNA class $t$ as $p_t = \Sigma_f (1/k_f) / N$, summed over the fragments $f$ assigned to $t$, where $k_f$ is the number of classes $f$ overlapped, and N is the total number of tRNA cDNA fragments in the organism. Pool fractions summed to one within each organism. Demand was calculated from the reference coding sequences as relative synonymous codon usage (RSCU), each codon's count divided by the mean count of its synonymous codons. Supply was modeled either as exact cognate pairing or as readable supply as previously described (*8*). Relative tRNA usage (RTU) used the same normalization applied to supply. As cross-chemistry validation, meta-cap-GTC tRNA expression (mean per-cell transcripts per million) was compared per anticodon with pseudobulk from Cap-RNA-seq libraries of matched strains. To test whether highly expressed genes are better matched to tRNA supply, genes were assigned to three classes: genes within geNomad prophage loci; the top 5% by length-normalized meta-cap-GTC expression together with all ribosomal-protein genes; and the remainder. Correlation between RTU and RSCU within amino-acid families (Spearman for exact cognate supply, Pearson for readable supply) was computed per class under both supply models, and the highly expressed class was compared with the remainder as the difference in correlation, with a 95% confidence interval from 2,000 gene-resampling bootstraps.

#### Mu prophage and genomic island (Figure 2G-K, Fig. S7)

To determine which arrangement of the island and Mu each cell carried, a 32 bp query was built for each possible junction by joining 16 bp of reference sequence from either side of the breakpoint, and the junction was counted in a cell as the number of distinct reads containing that query, matched either exactly or with C and T treated as equivalent in meta-cap-GTC, which retains reads carrying APOBEC edits. Because the island is present in some cells and replaced by Mu in others, island presence was called from depth as the ratio $R = d(\text{island}) / d(\text{flank})$ of MAPQ $\geq 20$ depth per kbp over the island body to that over its left flank, the island being absent at $R < 0.1$ and present at $R > 0.5$, in cells with flank depth of at least 50 reads per kbp. To find insertions absent from the reference, reads were taken that aligned to one of Mu's two ends and whose remaining 20 bp or more did not align. An insertion was called where a junction at each Mu end was found in the same cell, and their host sequences overlapped by exactly 5 bp, the target-site duplication left by transposition. Insertions shared by three or more cells were taken as clonal and used to define the three structural-variant groups (island versions v1-v3). Insertion-site sequences were summarized as a sequence logo, and the Mu and island loci were drawn as gene maps, with Mu genes colored by function.

Cells in the lytic state were identified from the prophage share of cDNA, requiring at least 5% and a robust z score (scaled median absolute deviation) of at least 5 above the organism's median. To analyze the host expression of lytic cells (n=4), samples were compared with matched controls: depth-matched non-induced cells of the same V3 genotype with phage features excluded. Each operon, defined as a run of consecutive genes on the same strand separated by at most 60 bp, was scored as the mean log1p host transcripts per 10,000 across the four lytic cells and compared with 10,000 random four-cell sets drawn from the controls, giving a z-score against the null and a two-sided empirical p, with Benjamini-Hochberg correction across operons more than 10 kbp from the prophage.

#### Mocha Island methane seep sampling and cell extraction.

Methane seep sampling occurred along the southwest coast of Mocha Island, Chile (38.39 S, 73.99 W) at an intertidal, sandy beach during low tide. Using a shovel and 18-cm push core, sediments were recovered from up to 54-cm depth and immediately processed. Sediment horizons were extruded in 3-cm increments and subsampled using an ethanol-sterilized spatula, before being transferred to cryovials. Samples were kept on ice in a cooler until they could be preserved for long-term storage at 4ºC (*9*).

#### Bacterial isolation from methane sediment.

Cells were dissociated from sediment using a detergent-based dispersion followed by bath sonication, adapted from previous literature (*10*). 750 µL of 3.5% (w/v) NaCl was added to 0.5 g of isolated sediment sample, mixed thoroughly, and transferred to a 15 mL conical tube. Detergent mix (250 µL; 100 mM EDTA, 100 mM sodium pyrophosphate, 1% Tween 80) was added to a final volume of 1 mL, and the slurry was shaken at 500 rpm for 30 min at room temperature. The sample was then sonicated in a bath sonicator (Branson 1800) for 3 × 1 min at 4 °C with 1 min rests on ice between pulses. The slurry was diluted with 5 mL 3.5% NaCl and pre-filtered through a 40 µm cell strainer to remove large aggregates, followed by two 500 × g spins to deplete residual sediment and filtration through a 10 µm nylon syringe filter (Tisch; SF18269). The filtrate was centrifuged at 8,000 × g for 10 min at 4 °C; the supernatant was discarded, and the pellet was resuspended in 1 mL 3.5% NaCl. Cells were washed twice by centrifugation at 8,000 × g for 5 min at 4 °C, with resuspension in 500 µL 3.5% NaCl. Cell density was determined by hemocytometer (BioSigma; BVS100) on a 1:10 dilution, with cells visualized by dual SYTO-9 (Thermo Fisher; S34854) and DAPI staining. A mean count of 65 cells per large square corresponded to $1.04 \times 10^6$ cells $mL^{-1}$ (10,400 cells $µL^{-1}$); 28.8 µL of the suspension was taken to load a target of 300,000 cells. In-capsule lysis and permeabilization, polyadenylation, APOBEC deamination, reverse transcription, second-strand synthesis, PTA, end repair, split-pool barcoding, and Illumina library construction were performed as described above.

#### Genome phylogenies, functional annotation, and taxonomic novelty (Figure 3A-F, Fig. S8, Fig. S9).

For each capsule, GTDB-Tk (GTDB R226) was used to identify taxonomy and produce a GTDB-masked concatenated marker alignment (bac120 for bacteria, ar53 for archaea). Alignments were stacked into one supermatrix per domain, excluding shallowly sequenced bac120 genomes. Starting trees were built with FastTree (-lg -gamma). Maximum-likelihood trees were inferred with IQ-TREE under LG+G4, starting from the FastTree topology, with 1,000 ultrafast bootstrap replicates refined by nearest-neighbor interchange (-B 1000 --bnni). SH-aLRT support (1,000 replicates) was computed on the final topology with the tree held fixed (--tree-fix --alrt 1000), and a node was considered supported at SH-aLRT ≥ 80% and ultrafast bootstrap ≥ 95%. Genomes with identical marker alignments were set aside by IQ-TREE and re-attached on zero-length branches. Trees were midpoint-rooted (Phangorn) and drawn with ggtree.

Novelty was read from the GTDB-Tk (R226) classification of each genome, in which an empty rank marks the first rank at which no existing GTDB taxon fits. A name containing a digit was classed as a GTDB placeholder (an existing, unnamed lineage), and any other name as a published name. Genomes that GTDB-Tk could not place were labeled as “uncharacterized”. Every tally was stratified by MIMAG quality tier (HQ: CheckM2 completeness ≥ 90% and contamination < 5%; MQ: ≥ 50% and < 10%) and by the share of the marker alignment present. To count taxa instead of genomes, genomes were grouped by their full GTDB lineage and clustered within each group by average linkage, either at 95% ANI (k-mer containment, symmetrized by the mean of both directions) or at a patristic distance of 0.2 on the bac120 and ar53 FastTree trees.

Genomes were annotated with eggNOG-mapper (KEGG KOs). A pathway was scored as present in a genome when at least two KOs of its KEGG module were detected: M00596 for sulfate reduction, M00595 for sulfur oxidation, and M00175 for nitrogen fixation. Reverse methanogenesis was scored from mcrA (eggNOG K00399). Nitrate reduction was split by the nitrite-reductase gene: denitrification by nirS (K15864) or nirK (K00368), and DNRA by nrfA (K03385) or nirBD (K00362/K00363).

#### Viruses, CRISPR arrays, defense systems, and spacer targets (Figure 4, Fig. S10, Fig. S11, Fig. S13)

A capsule was called a putative free virus when a geNomad viral contig (virus score ≥ 0.7) was among its five longest contigs, its viral contigs made up ≥ 50% of its assembly, and it showed no cellular genome. This was defined by no hits to a GTDB-Tk phylum, no detected 16S rRNA gene (Prokka), no SingleM genus call, and

CheckM2 completeness < 15% (excluded when ≥ 80% of the assembly was viral). The viral contigs of each free virus were scored individually with CheckV or joined into one genome (scaffold) and scored together.

To link host immunity to the co-sequenced viruses, CRISPR arrays were called with MinCED (default parameters) on every capsule's scaffolds, and repeat consensus sequences were clustered into repeat families oriented to a common strand per CRISPR-Cas system. Defense systems, including CRISPR-Cas, were called on Prokka proteins with DefenseFinder (MacSyFinder; defense-finder-models and CasFinder). Cas subtypes were cross-checked against an eggNOG-mapper Cas census. Each host spacer was searched with blastn-short (word size 7, e-value 1, DUST off) against every capsule's viral contigs (both prophage and free virus) and one reference genome per non-singleton viral taxonomic unit (99.5% ANI), taken from a metaSPAdes co-assembly of its members or its most complete member. A protospacer hit required ≥ 90% identity over ≥ 90% of the spacer. Hits to the spacer's own capsule or to a MinCED-called array were discarded as self-hits, as were hits flanked within 4 bp by a CRISPR repeat. A capsule was added to our “immune” set with at least one protospacer hit, and each host-virus link was weighted by its number of distinct protospacer positions. Spacers were also searched against the IMG/VR v4.1 high-confidence database (≥ 90% identity over ≥ 90% of the spacer, ≥ 28 bp aligned). To produce viral genome maps and spacer-target context, one representative genome was drawn for each vOTU, chosen by the capsules recovered share of the vOTU viral bases and the length of its longest contig. Viral genes were annotated with Pharokka (meta mode, prodigal-gv), with genes colored by PHROG functional category. Protospacers were classed by context as free virus, when the target matched to a viral contig of a clustered taxonomic unit, or prophage, when matched in an integrated viral region.

**RNA-guided system search (Fig. S12)**

RNA-guided effectors were identified by structure, as IscB, TnpB, Cas9, and Cas12 can share a RuvC fold with little sequence similarity to known systems. ORFs were converted to 3Di sequences with ProstT5 and searched with Foldseek against experimental structures in three sets: capsule ORFs of < 200 aa against IscB, TnpB, Cas9, and Cas12; phage ORFs of < 150 aa against the VIPR reference set; and viral and pangenome proteins against a set of 61 reference structures that included TasR and bridge recombinases. Capsule effector calls required a bit-score margin of at least 30 between the best and second-best family, $E < 10^{-5}$ and query coverage ≥ 0.6, with eggNOG annotation used to confirm effector names and reject fold collisions; VIPR candidates required $E \leq 10^{-5}$ and query coverage ≥ 0.6. VIPR candidates were additionally classified by proximity to a guide array, and IscB and IsrB were separated by an HNH domain (hmmscan, Pfam). TIGR-Tas candidates were modeled with ESMFold2 and aligned to TasR and the IS621 bridge recombinase with Foldseek in TM-align mode. Guide arrays were scanned in intergenic DNA only, with background windows drawn from the same viral records and scanned for two complete TIGR-Tas units as a null.

**meta-cap-GTC reference matching and strain groups.**

Each meta-cap-GTC cell was paired to a single-cell reference genome from the same sample by containment ANI. The reference pool comprised non-viral genomes with an assigned phylum, completeness ≥ 50%, and contamination ≤ 5%, clustered into strains at 99% ANI (complete linkage) with one representative per strain. A cell was assigned to the best-quality representative within ± 0.3 ANI percentage points of its closest match and up to ten meta-cap-WGS controls per reference were added at ANI ≥ 99%. Fragments were called cDNA or gDNA as described for the mock community, from one log LR call per read pair against a per-reference threshold set at a 1% false-positive rate in those controls.

The matched reference genomes (completeness ≥ 50%, contamination < 10%) were grouped into strain groups by average-linkage hierarchical clustering at 98.5% ANI. To build a pangenome cohort for each strain group, all remaining seep meta-cap-WGS genomes with mean ANI ≥ 98.5% to the group that met stricter assembly criteria (completeness ≥ 90% and ≤ 800 contigs) were added. To detect genomes containing a second organism, the contigs ≥ 5 kbp of genomes with an outsized number of unique gene families were aligned to the rest of their cohort with minimap2. Contigs with < 20% of their length aligning to the cohort were classified as foreign, and genomes with ≥ 20% of their ≥ 5 kbp sequence on foreign contigs were excluded. Select groups were carried forward as pangenome cohorts, and ten of these were analyzed at the level of individual cells.

**Pangenomes, structural-variant catalogs, and single cell genotyping.**
For each strain group, a gene-family pangenome was built with PPanGGOLiN from the existing Prokka annotations. Families present in at least one, but not all, genomes of a cohort were considered variable, and adjacent variable families on a representative genome were merged into candidate elements (gap ≤ 5 kbp, span ≤ 30 kbp). The reference genomes of each group were aligned with progressiveMauve (default parameters), and segment families were taken from the alignment backbone, with a 500 bp no-call zone at contig ends. For each genome lacking a segment, the site was called empty if the flanks were joined directly, replaced if an alternative sequence was found between them, and unsupported otherwise (segment at a contig break or end), and families whose representative was within 200 bp of a contig end were flagged as possible assembly artifacts. progressiveMauve segments were linked to PPanGGOLiN families through shared gene identifiers, with carriage taken from the pangenome and element boundaries from the alignment. To call which structural variants each cell carries, its reads were aligned back to the strain group's pangenome, and coverage was scaled to the cell's single-copy depth (median depth over gene families single-copy in ≥ 95% of genomes). A variant was called present when its genes were ≥ 50% covered at ≥ 0.2× single-copy depth, absent when ≤ 10% covered or when reads spanned its empty site, and missing otherwise. Variants at one locus with near-identical carriage were merged, and variants both present and absent in ≥ 3 cells were kept.

**DRT2 locus in Patescibacteriota. (Figure 5, Fig. S14, Fig. S15)**
σ70 promoter candidates (−35 TTGACA, −10 TATAAT; ≤ 2 and ≤ 1 mismatches, spacer 15-19 bp) were searched on both strands of the intergenic region shared by ORF1 and the repressor, and the operator was taken as the highest-ranked inverted repeat in that region (arms of 6–10 bp, spacers of 0–12 bp, at most one mismatch). Each cell's operator allele was called from reads at the positions where the functional and mutant alleles differ.

To assign the reverse transcriptase (RT) to a defense family, the sequence was searched against the DefenseFinder profiles with hmmscan (-E 10, no gathering cutoff), and its structure was compared with KpnDRT2 (PDB 9C0I, 9C0J), DRT3, DRT9, DRT10, a retron I-A complex, a group II intron RT, and two diversity-generating retroelement RTs from this dataset. Its identity to Drt2 proteins was measured over aligned positions against non-redundant NCBI Drt2 proteins (CD-HIT, 85% identity) and the KpnDRT2 anchor (WP_012737279.1). To place it among all characterized defense-RT families, a tree (built with MAFFT L-INS-i, with SH-aLRT) was built on each protein's best RT catalytic domain (Pfam RVT_1, RVT_2 or RVT_3) from up to 12 representatives of each family, collected from UniRef50 with each family profile's consensus (hmmemit -c; MMseqs2, $E \leq 10^{-10}$) and clustered at 60% identity and 80% coverage, together with Swiss-Prot RTs, patDRT2, 41 other defense RTs from this dataset, and KpnDRT2, and rooted on a diversity-generating retroelement RT.

Structural models for the repressor, ORF1, and ORF2 were predicted with E. coli LexA as a control. Repressor–operator complexes were modeled with AlphaFold 3 as a repressor dimer on 36 bp duplexes carrying the intact or broken operator (five models), and protein–DNA heavy-atom contacts within 4 Å were counted per model. The autocatalytic cleavage site was mapped from E. coli LexA (PDB 3JSO) and three per-residue features of an ESM-C sparse autoencoder (esmc-6b-2024-12-sae-layer60-k64-codebook16384) were chosen by their feature descriptions (N-terminal DNA binding, the cleavage site and catalytic serine, and the C-terminal region) and drawn over the residues where they were active. Expression was quantified per cell as counts per 10,000 mapped cDNA reads and compared between meta-cap-GTC cells with a functional or mutant operator and DRT2 locus. Because only four cells carried both a broken operator and DRT2, significance was assessed against a matched null: the mean log10(cp10k + 0.1) over the four cells, compared with the same mean over random four-cell sets of intact-operator carriers (two-sided empirical p).

#### DRT2 noncoding RNA analysis (Figure 5, S16)

To test whether the locus contained template jumps as reported in previous literature, junction reads were identified using a k-mer approach. Briefly, locus k-mers unique in the assembly were indexed, and each read was scored with the positions of its own k-mers, with ambiguous k-mers discarded. A junction was called where two neighboring placements were located ≥ 30 nt apart, or on different strands. All neighboring placements were pooled over all cells into a donor-by-acceptor jump map, with the reads and cells supporting each pair. The scan was repeated at k = 17, 19, 21, and 25, and the same scanner was run over the 16S and 23S rRNA genes of the same assembly as a control locus. Isoforms implied by the junctions were inspected from a six-frame translation of the reads across each junction.

To inspect RNA secondary structure in the flanking intergenic regions, the locus was passed to Minerva-MLM, checkpoint gbrixi/minerva-mlm-8k (minerva-dna 0.1.0). Pairwise predictions from its base-pairing, repeat, and protein interaction heads were cropped to each flanking intergenic region and rendered as two-dimensional contact maps as previously described (*11*): each position pair was colored by its highest-scoring head, with base-pairing taking precedence wherever its probability was ≥ 0.5, and opacity scaled linearly from 0 to 1 by that probability. The proposed template was folded with ViennaRNA 2.7.2, the window taken as the smallest containing both copies of the flanking direct repeat. The junction endpoints and the microhomology between them were mapped onto that structure.

#### Recombinase locus characterization: element and att sites (Supplemental Note 1).

Integrative elements were identified from the structural-variant catalog as variable loci encoding an annotated recombinase or integrase. For each element, a flanking Prokka-annotated tRNA or tmRNA within 500 bp of either boundary was called as its insertion target and confirmed with tRNAscan-SE, Aragorn, and Infernal (Rfam). The att core was defined as the longest exact direct repeat (≥ 6 bp) shared between an element's two ends in carrier genomes. A recombinase family was assigned a specific tRNA target if it met three criteria: (i) ≥ 5 copies in the catalog, (ii) at least half of its copies on tRNA-bearing contigs lay within 12 kb of a tRNA and at least half of those targeted the same tRNA type, and (iii) its median distance to that tRNA was ≤ 500 bp or its att core overlapped the tRNA. To classify each family, one structural model was predicted and aligned with Foldseek to the core-binding and catalytic domains of λ integrase, Cre, XerD, XerH and the group's Pfam-confirmed integrases, and to the arm-binding domains of the latter (domain present at TM ≥ 0.50); proteins with all three domains were classed as complex (abYR) and those with core-binding and catalytic domains but no arm-binding domain as simple (sYR). Catalytic motifs were identified by sequence, and the 20 subgroups of (*1*) were assigned to their profile HMMs at the published thresholds. Integrases were added (MAFFT --add --keeplength) to the (*2*) tyrosine-recombinase alignment, whose reference elements carry those previous Tycheposon or cryptic labels, and placed by the smallest enclosing clade of ≥ 10 tips in a midpoint-rooted FastTree tree (-lg -gamma); the tree was inferred with IQ-TREE with SH-aLRT. Host range was measured by DIAMOND search of the integrases against the proteomes of all seep meta-cap-WGS genomes (blastp --ultra-sensitive; ≥ 30% identity over ≥ 70% of the query).

#### Sulfitobacter plasmid characterization (Supplemental Note 2)

To find whole plasmids from pangenome references, structural variants labeled plasmid by geNomad were grouped into modules by co-carriage in meta-cap-WGS cells. Contigs were assigned to a module when ≥ 3 or ≥ 30% of their genes belonged to it, and a closed circle was called where the SPAdes assembly graph held a cycle through only module contigs and short (< 2 kb) repeats, or where contig ends overlapped exactly (10-300 bp), confirmed by junction-spanning reads. Plasmids that did not close in any single cell were assembled from the pooled module-mapping reads of carrier cells (SPAdes --sc; up to 100,000 read pairs per cell), joining contigs where the assembly graph, read pairs linking contig ends, or a carrier's own contig supported the join; unsupported joins were left open. Two further replicons (P04 and P05), found among the remaining geNomad plasmid scaffolds, were cut to one unit from contigs whose halves aligned head to tail (≥ 99% identity), and P04 was closed into a loop with reads spanning each junction. To further characterize per-cell carriage, each meta-cap-WGS cell's reads were mapped with minimap2 (-x sr, MAPQ ≥ 20) to the chromosome and the five plasmids, and copy number was defined as the median replicon depth over the median chromosome depth in 1 kb bins. To separate copy number from amplification noise, each carrier was compared with 500 random contiguous chromosome windows of the replicon's length from the same cell. Map coverage rings show the number of carrier cells whose own contigs, aligned with minimap2 (-x asm5, ≥ 99% identity, ≥ 1 kb blocks), cover more than half of each 500 bp window. GC was measured in 1 kb windows and GC3 per gene. Genes were annotated with Prokka, eggNOG-mapper, DefenseFinder, and microTrait, and each gene was assigned one function class by its KEGG KO or, in the absence of that, its annotated name. Replicons were typed with MOB-suite, and relatives were found in PLSDB (2024_05_31_v2) by Mash (≥ 5 of 1,000 shared hashes) and aligned with minimap2 (-x asm20 -c, ≥ 1 kb blocks).

#### Diversity-generating retroelement characterization (Supplemental Note 3)

To find diversity-generating retroelements (DGRs), which diversify a target gene by copying an adenine-mutagenized template repeat (TR) over a variable repeat (VR), reverse transcriptases from an RVT HMM search of the methane seep genomes were classified into families with DefenseFinder and Pfam, and the 10 kb around each RT was searched against its own genome with blastn (-task blastn -word_size 7 -dust no -evalue 1e-3). Alignments ≥ 60 bp were called TR/VR pairs when their mismatches fell on one template base more often than their composition predicts (≥ 7 mismatches, binomial $p \leq 10^{-6}$ adjusted over four bases and two template copies). Further, two coding sequences per genome ≥ 20 kb from any RT served as a false-positive control. Each TR/VR pair in a cell was classified as one locus, and RTs were clustered at 90% amino acid identity into systems. To test whether a system was still diversifying, carrier meta-cap-WGS reads were aligned to the locus, and each cell's VR allele was called from SAMtools mpileup (-a -B -Q 20 -q 0; depth ≥ 3, one base ≥ 80%). A system was diversifying when cells with the whole VR called carried different alleles, differing at ≥ 7 template adenines with ≥ 70% of all differing positions at template adenines. VR alleles were translated in the target's frame and compared codon by codon with the template repeat. Target proteins were taken from each cell's Prokka proteome, deduplicated, scanned with hmmscan against Pfam-A (--cut_ga), and assigned functional classes by Pfam.

**Key software.** SPAdes and metaSPAdes 4.1.0; CheckM2; GTDB-Tk 2.4.1 (GTDB release R226); SingleM (GTDB r226 metapackage); Kraken2 2.1.3; geNomad 1.12.0; Pharokka 1.10.1; Prokka 1.14.5 (pipeline) and 1.14.6 (re-annotation in Figs 2-4 and Supplementary Note 2); DIAMOND 2.0.15; BWA-MEM 0.7.17; SAMtools 1.16.1; cutadapt 5.0; bcftools 1.19; minimap2 2.31; STAR 2.7.11b; featureCounts 2.0.3; mosdepth; deepTools 3.5.4; CoPTR (*5*); Scanpy 1.11.5 (leidenalg 0.12.0, umap-learn 0.5.9); sourmash 4.9.4; skani 0.3.1; Mash 2.3; FastTree; IQ-TREE 3.1.4; MAFFT 7.526; HMMER 3.4 (hmmscan, hmmsearch, hmmemit, JackHMMER); Pfam-A 38.2; MMseqs2 18.8cc5c; CD-HIT; Swiss-Prot and UniRef50 2026_03; Foldseek 10.941cd33; ProstT5; ESMFold2 (Biohub Forge API); AlphaFold 3 (AlphaFold Server); PyMOL 3.1.0 (open-source); MinCED 0.4.2; DefenseFinder 2.0.1 (MacSyFinder 2.1.6, defense-finder-models 3.1.0, CasFinder 3.1.1); eggNOG-mapper 2.1.13; BLAST+ 2.17.0 (2.16.0 for DGR detection); PPanGGOLiN 2.3.2; progressiveMauve (build 2015-02-13); tRNAscan-SE 2.0.13; Aragorn; Infernal; MOB-suite 3.1.9; microTrait 1.0.0; PLSDB 2024_05_31_v2; IMG/VR v4.1; ViennaRNA 2.7.2; Minerva-MLM (checkpoint gbrixi/minerva-mlm-8k, minerva-dna 0.1.0); ESM-C 6B (esmc-6b-2024-12, Biohub Forge API) and its sparse autoencoder (esmc-6b-2024-12-sae-layer60-k64-codebook16384); locusviz (in-house); COG 2020; Rfam 14.10; KEGG; Python 3.11; R 4.3 (tidyverse, ggplot2, egg, svglite, ggtree, phangorn).

### Supplementary Figures:

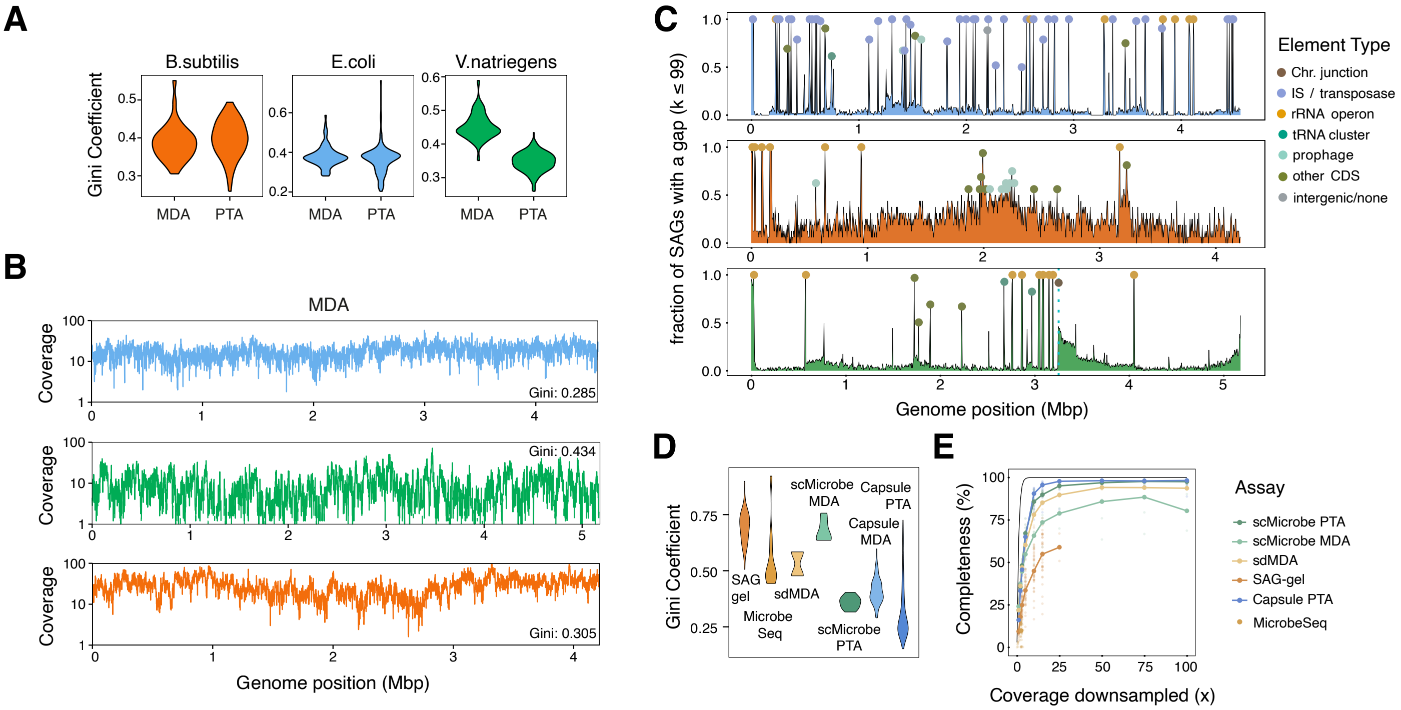



**Supplementary Figure 1: Multiple displacement amplification versus primary template amplification. (A)** Gini coefficient of coverage (200 bp bins) for multiple displacement amplification (MDA, left) and primary template amplification (PTA, right) performed in capsules, by organism. **(B)** Representative MDA coverage tracks for each species, with each cell's Gini coefficient. **(C)** Fraction of high-coverage single-cell assemblies (SPAdes, $k \leq 99$) with an assembly gap along each genome. Points mark positions where at least half of the assemblies have a gap, colored by element type; the dotted line marks the junction between the two *V. natriegens* chromosomes. **(D)** Gini coefficient for capsule MDA and PTA compared with published single-cell methods (SAG-gel, MicrobeSeq, sdMDA, scMicrobe MDA and PTA). **(E)** Assembly completeness as a function of downsampled coverage for each method; lines connect medians, and the black curve shows the expectation for perfectly uniform coverage; MicrobeSeq (below 5×) is shown at native depth.

---

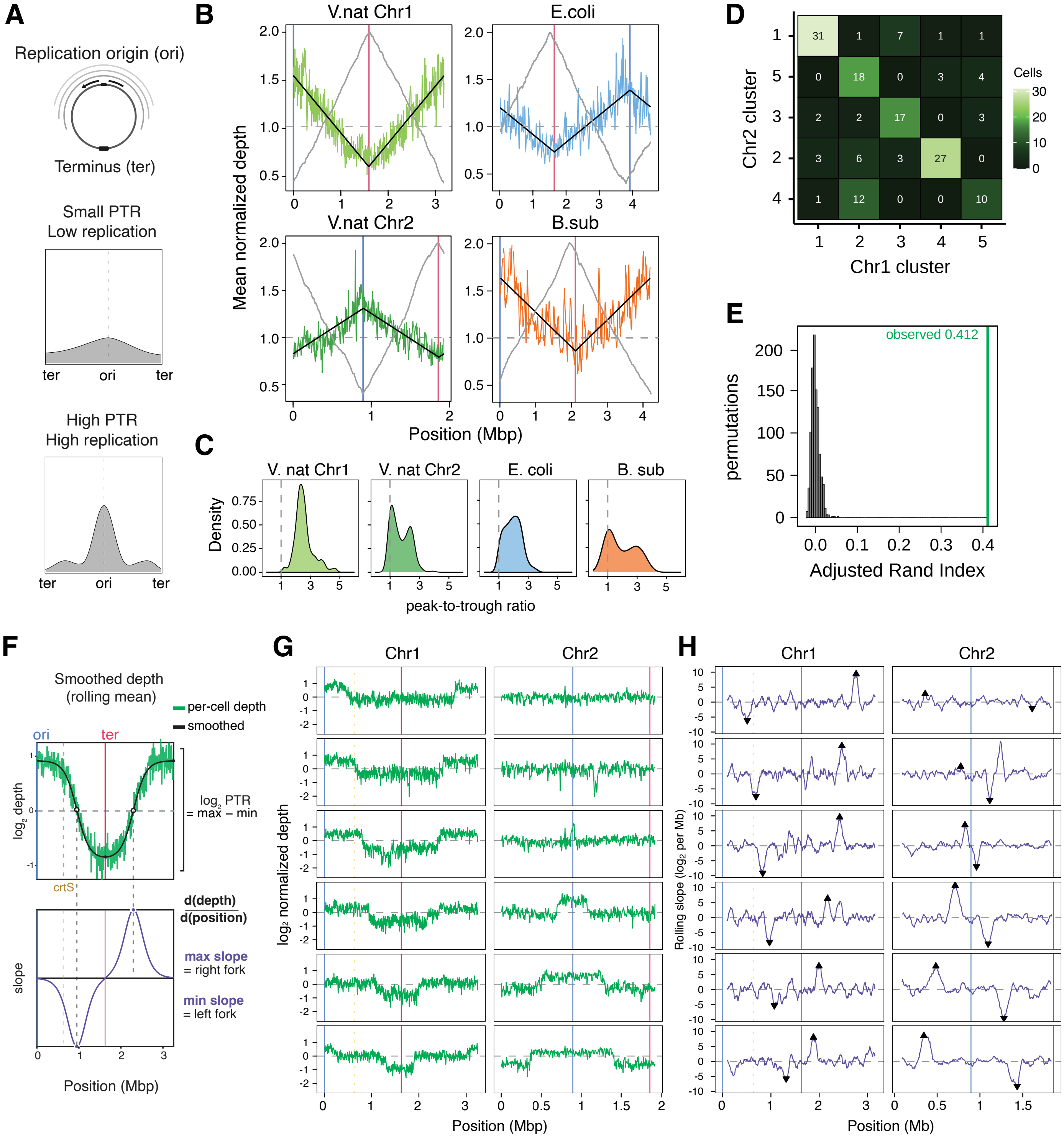



**Supplementary Figure 2: Genome replication at single-cell resolution. (A)** Schematic of increased coverage near the origin of replication (ori) relative to the terminus (ter) during replication, with hypothetical coverage profiles for low and high peak-to-trough ratio (PTR) states. **(B)** Mean normalized depth across single cells along each chromosome in 5 kbp bins, smoothed with a rolling mean over 25 kbp (*E. coli*) or 35 kbp (*B. subtilis*) and unsmoothed for *V. natriegens*, with the origin (blue) and terminus (red) marked, a linear fit of depth against distance from the origin (black), and the cumulative GC skew (gray, rescaled to the panel). **(C)** Distribution of per-cell peak-to-trough ratios (CoPTR) for each chromosome across meta-cap-WGS cells for that bacterium; the dashed line marks PTR = 1. **(D)** Agreement between replication states of the two *V. natriegens* chromosomes: numbers of cells assigned to each pair of Chr1 and Chr2 coverage clusters, with

Chr2 clusters ordered to match their best-corresponding Chr1 cluster. **(E)** Adjusted Rand index between the Chr1 and Chr2 clusterings (green) against 1,000 permutations of the Chr2 cluster labels. **(F)** Schematic of replication-fork calling from single-cell coverage: smoothed $\log_2$ depth (top) and its slope along the chromosome (bottom), where the minimum and maximum slopes mark the left and right forks. **(G)** $\log_2$ normalized depth along Chr1 and Chr2 for six representative *V. natriegens* cells ordered along the replication cycle. **(H)** Rolling slope of depth for the same cells, with called forks shown as triangles.

---

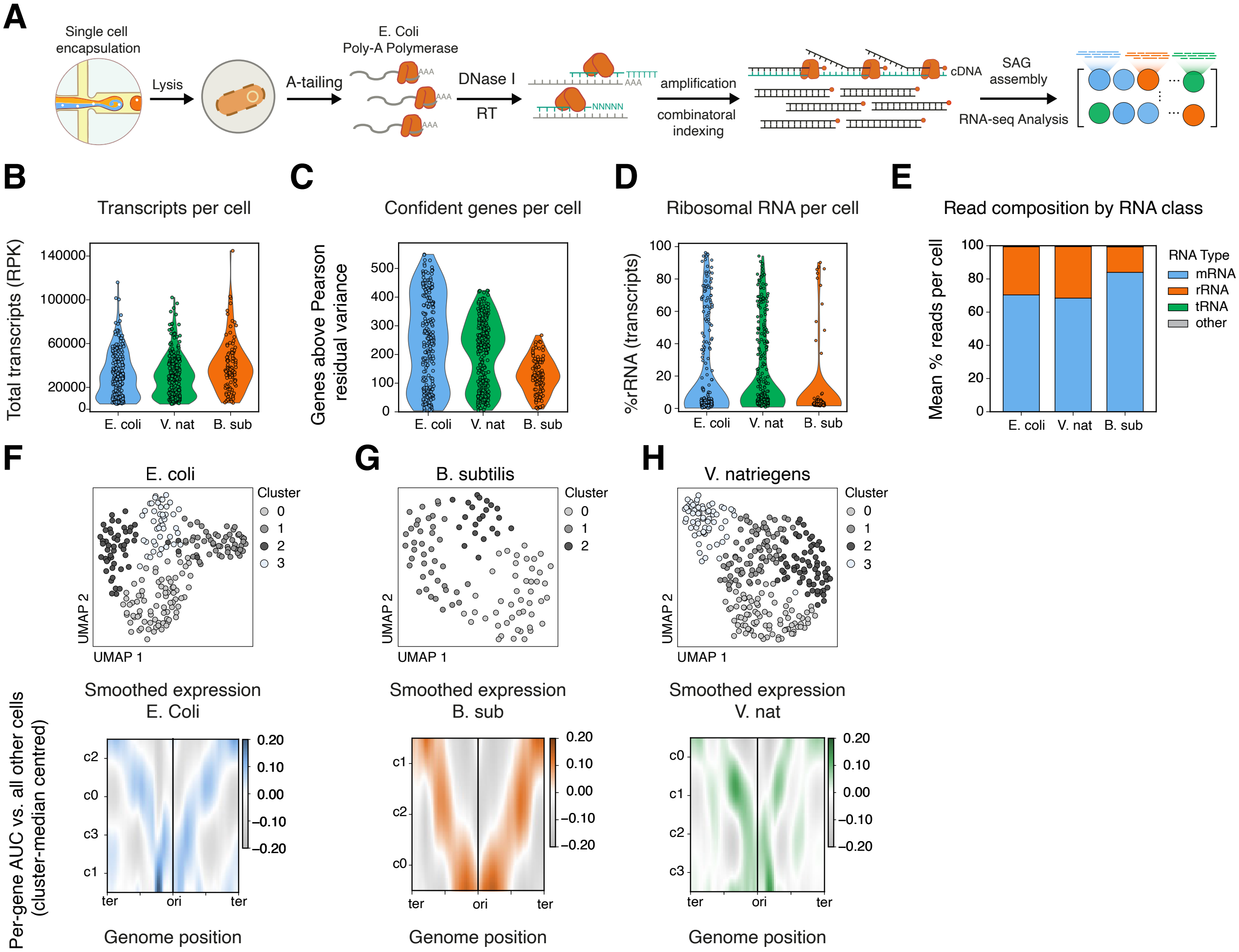


**Supplementary Figure 3: Single-cell RNA sequencing in model microbes.** **(A)** Experimental schematic. **(B–D)** Per-cell distributions for each species of **(B)** total transcripts (reads per kilobase summed over all features, RPK), **(C)** genes above technical noise with at least 5 reads in the cell, and **(D)** the percentage of transcripts (RPK) from rRNA genes. **(E)** Read composition by RNA class, as the mean across cells of each cell's percentage of reads. **(F–H)** UMAP of single cells of **(F)** *E. coli*, **(G)** *B. subtilis* and **(H)** *V. natriegens*, colored by Leiden cluster. Below each UMAP, the expression of each cluster relative to all other cells along the main chromosome, from terminus through origin to terminus (per-gene AUC, centered and smoothed). Rows are ordered by the clusters' origin-to-terminus read ratio.

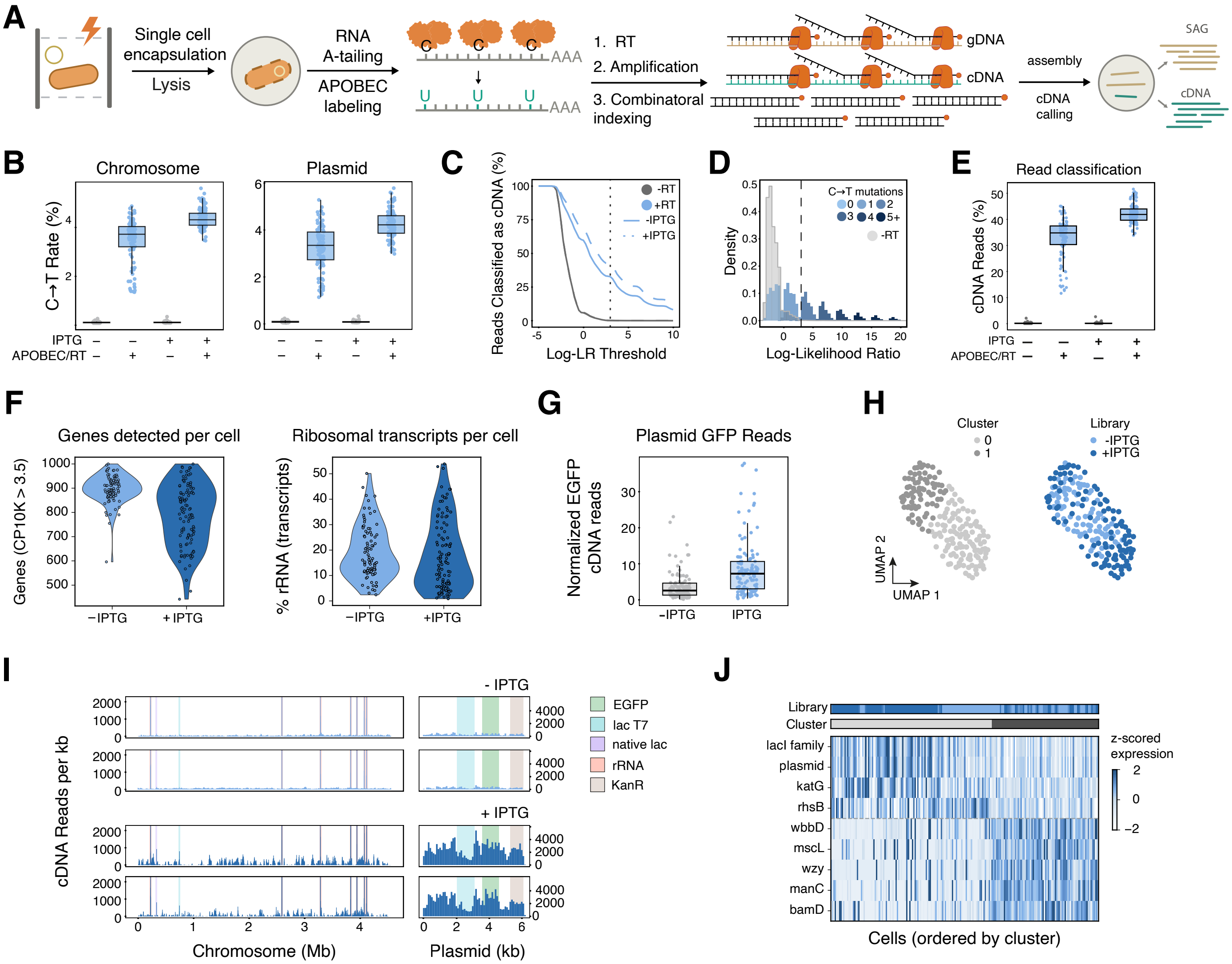


**Supplementary Figure 4: meta-cap-GTC recovers IPTG responders in a population of *E. coli*. (A)** Experimental schematic: cells are encapsulated and RNA is labeled by APOBEC within capsules, followed by reverse transcription, amplification and combinatorial indexing. **(B)** Per-cell C→T rate on the chromosome (left) and plasmid (right) for cells with and without APOBEC/RT, uninduced (−IPTG) or induced (+IPTG). **(C–E)** Classification of each fragment (read pair) as cDNA or gDNA by a log-likelihood ratio (log-LR) test on its C→T mutations, with a cutoff of 3 (1% false-positive rate in −RT controls). **(C)** Fragments called cDNA as a function of the log-LR cutoff (dotted line, cutoff used). **(D)** Log-LR distribution of +IPTG fragments, with +RT fragments colored by number of C→T mutations detected and −RT fragments in gray and dashed line marking the cutoff. **(E)** Percentage of each cell's fragments called cDNA. **(F)** Genes detected per cell (≥3.5 counts per 10,000) and percentage of transcripts from rRNA, by induction. **(G)** EGFP cDNA fragments per 10,000 chromosome reads. **(H)** UMAP of single-cell transcriptomes colored by cluster (left) and library (right). **(I)** cDNA coverage on the chromosome and plasmid for two uninduced cells and two depth-matched induced cells with high plasmid expression; shaded boxes mark annotated features. **(J)** Z-scored expression of the top marker genes for each cluster, with the lacI copies and plasmid genes each shown as one row.

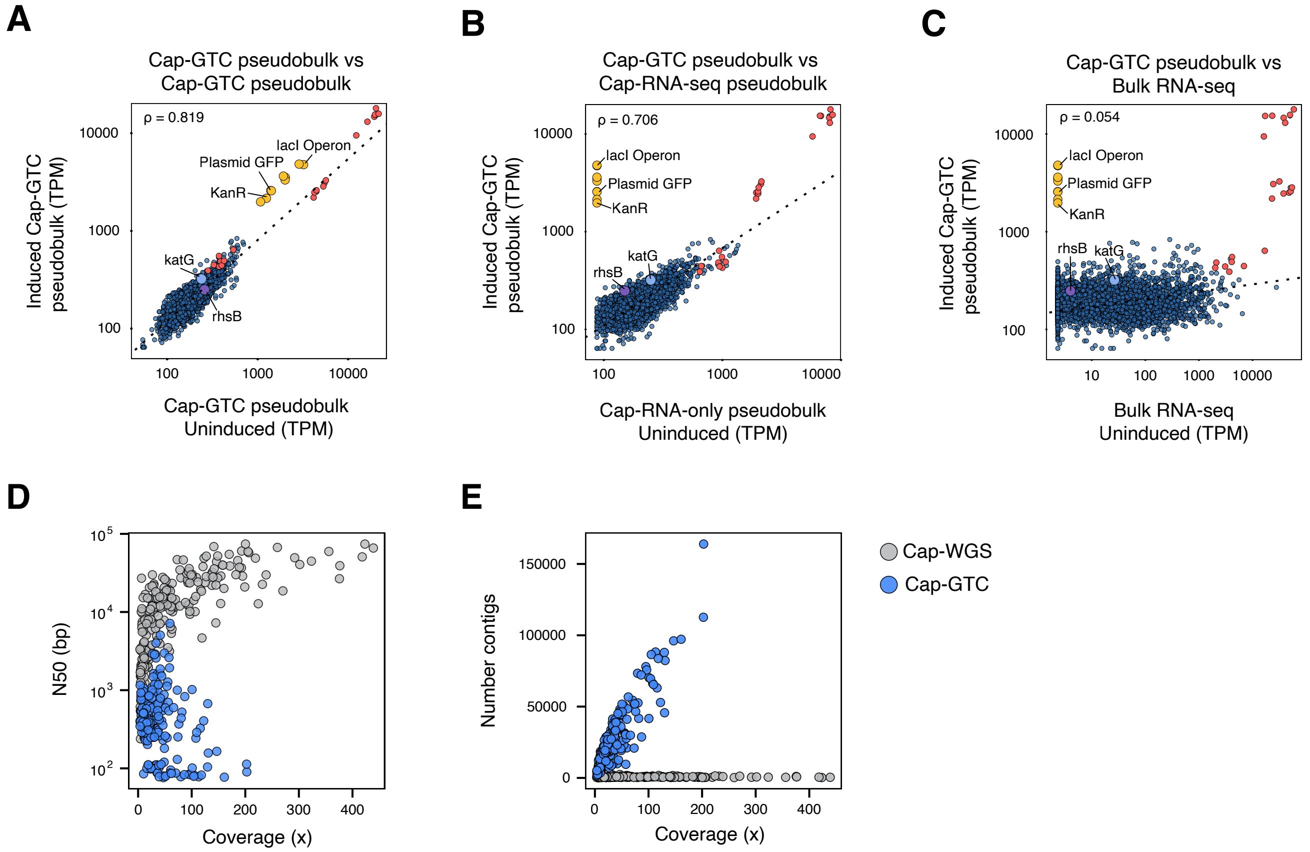


**Supplementary Figure 5: Limitations of meta-cap-GTC. (A–C)** Pseudobulk meta-cap-GTC expression from IPTG-induced *E. coli* (TPM) compared with **(A)** uninduced meta-cap-GTC pseudobulk, **(B)** Cap-RNA-seq pseudobulk from a culture without the plasmid, and **(C)** bulk RNA-seq. Plasmid-derived features (gold) are absent from the references in (**B**) and (**C**) *katG* and *rhsB* mark the chromosomal genes enriched in the induced cluster (Supplementary Figure 4J). Red points are rRNA. ρ, Spearman correlation; dotted line, log–log linear fit. Assembly **(D)** N50 and **(E)** number of contigs against coverage for meta-cap-GTC (blue) and meta-cap-WGS (gray) cells.

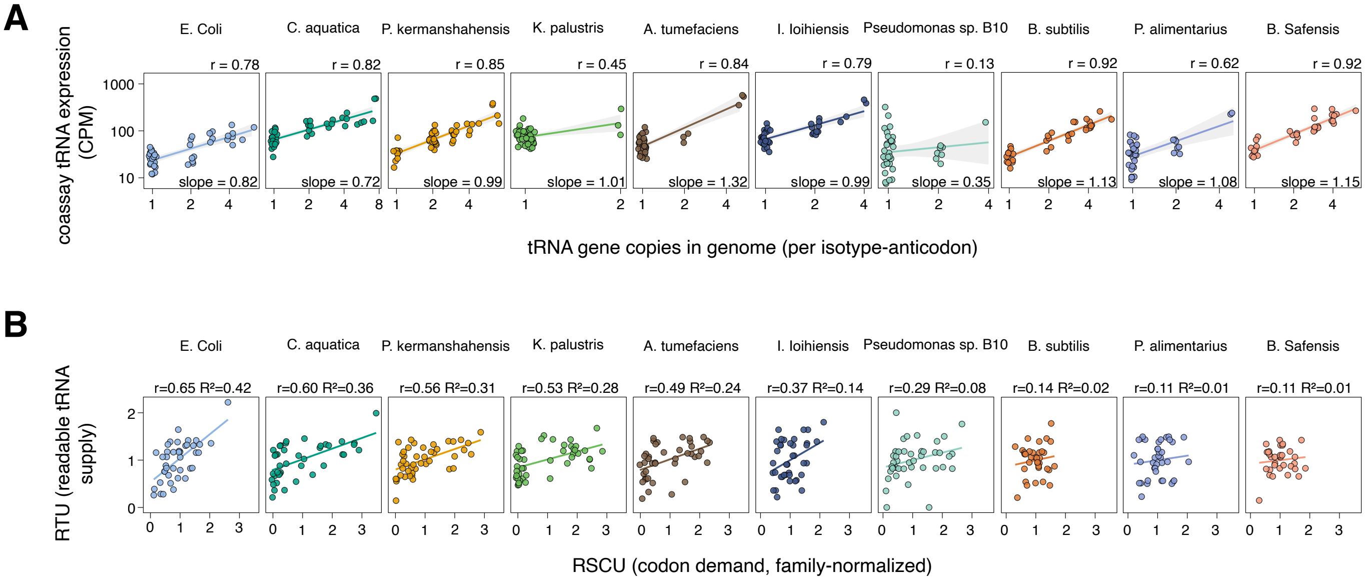


**Supplementary Figure 6: tRNA codon usage vs demand.** (**A**) meta-cap-GTC tRNA expression (CPM – counts per million reads) plotted as a function of tRNA copy number in that genome. Each point represents a single codon. Correlation is plotted as a solid line with standard error shown as a shaded area. The slope for each line is shown in the bottom right, with Pearson correlation shown above each plot. (**B**) tRNA supply (RTU – relative tRNA usage) from meta-cap-GTC data for each codon (points) plotted as a function of tRNA demand (RSCU – relative synonymous codon usage). Pearson correlation and R2 are shown above each plot.

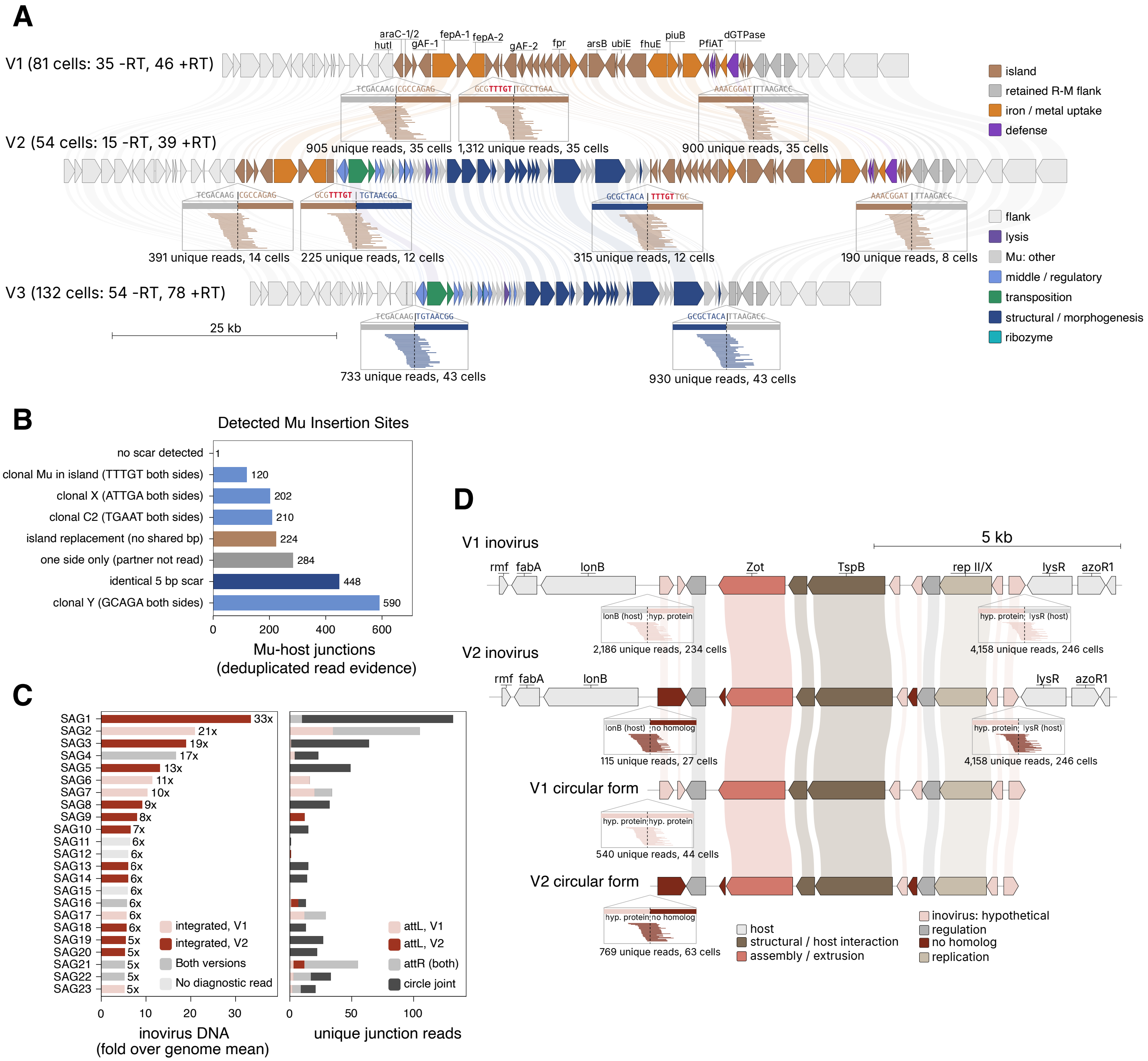


**Supplementary Figure 7: Characterization of Mu Phage and Inovirus in *I. loihiensis* isolates.** (**A**) Island locus in its three variants: V1 island only (n=81 cells), V2 island with an internal Mu copy (n=54 cells), and V3 island replaced by Mu (n=132 cells). Ribbons connect homologous genes. Insets show reads spanning each junction, with the dashed line marking the breakpoint between features and the Mu target-site duplication highlighted in red. **(B)** Mu-host junctions by insertion-site evidence, counted per insertion per cell from deduplicated reads. **(C)** Cells with high inovirus load (≥5x over the genome-wide mean, n=23 SAGs). Left, inovirus DNA fold over the genome mean, colored by integrated version. Right, unique junction reads per cell for attL, attR, and the circle joint, indicating actively replicating virus. **(D)** The V1 and V2 inovirus loci in their integrated and circular forms, with insets showing read evidence spanning attL, attR, and the circle joint.

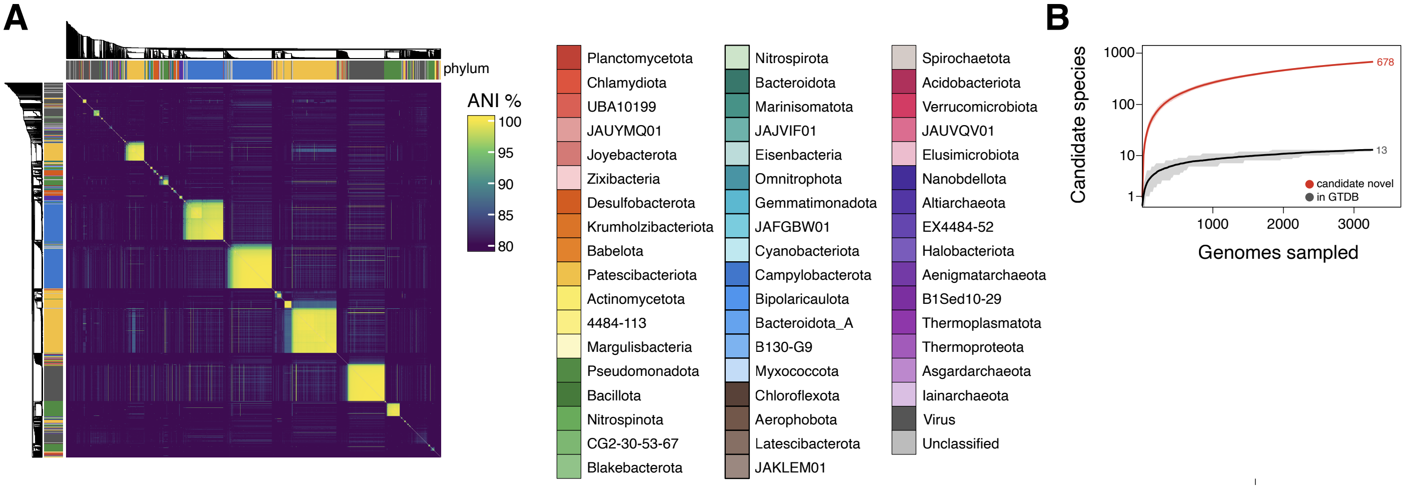


**Supplementary Figure 8: Microbial taxonomic analysis.** (**A**) Heatmap where each cell is colored by average nucleotide identity between single cell genomes. Rows and columns are hierarchically clustered and shown with a phylum label. (**B**) Rarefaction curve showing the number of candidate novel species sampled as a function of genomes sampled (red) or species in GTDB (gray). Confidence intervals for samples are shown with shading.

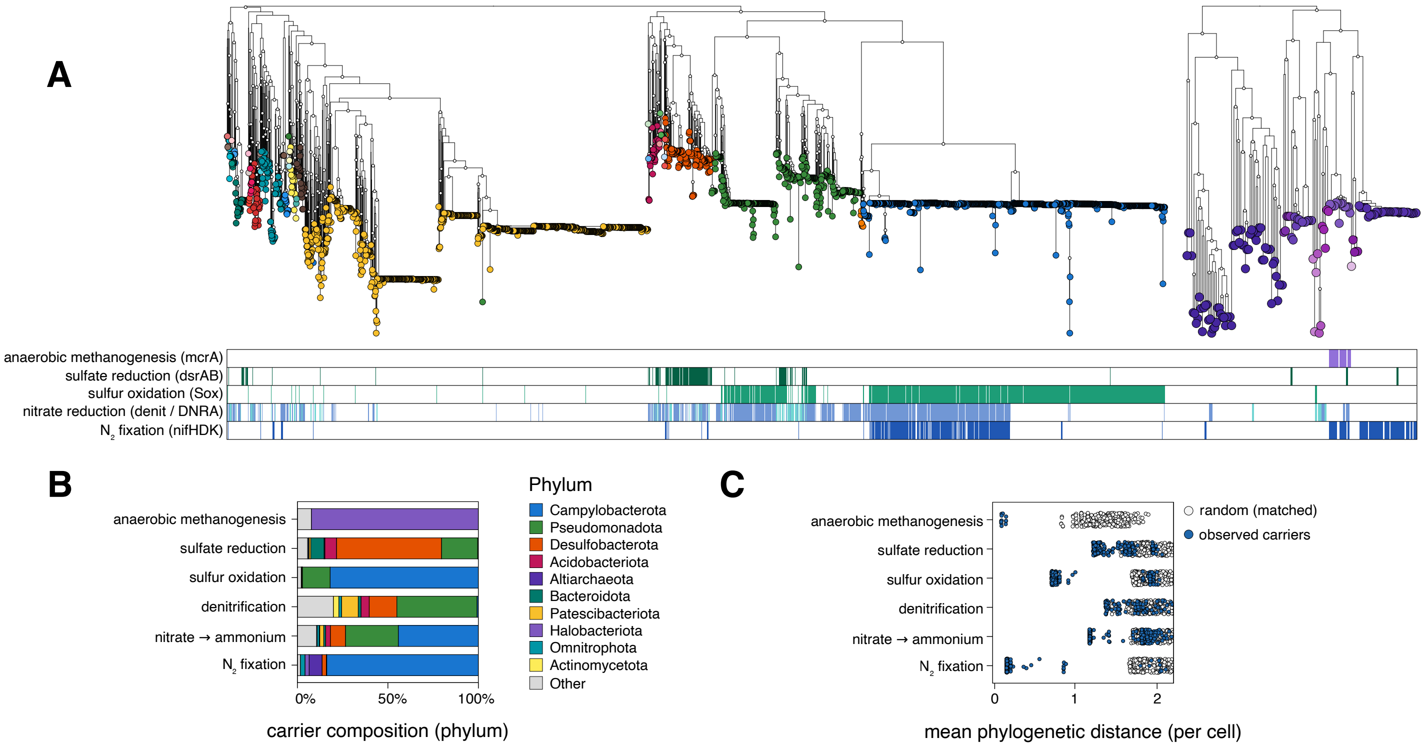



**Supplementary Figure 9: Methane seep microbial community analysis.** (**A**) Genome trees shown in Figure 3A, with carriers of each function marked beneath their tips: anaerobic methanotrophy (mcrA orthologs; 12 of 13 carriers are Methanocomedenaceae, ANME-2a/b), dissimilatory sulfate reduction (≥2 KOs of KEGG M00596), sulfur oxidation (Sox, M00595), nitrate reduction by denitrification (nirK/nirS) or to ammonium (nrfA, nirBD), and $N_2$ fixation (nifHDK, M00175). (**B**) Carriers of each function by phylum. (**C**) Mean tree distance (sum of branch lengths, substitutions per site) from each carrier to all other carriers of the same function (blue), compared with random genome sets of the same size matched on CheckM2 completeness (gray).

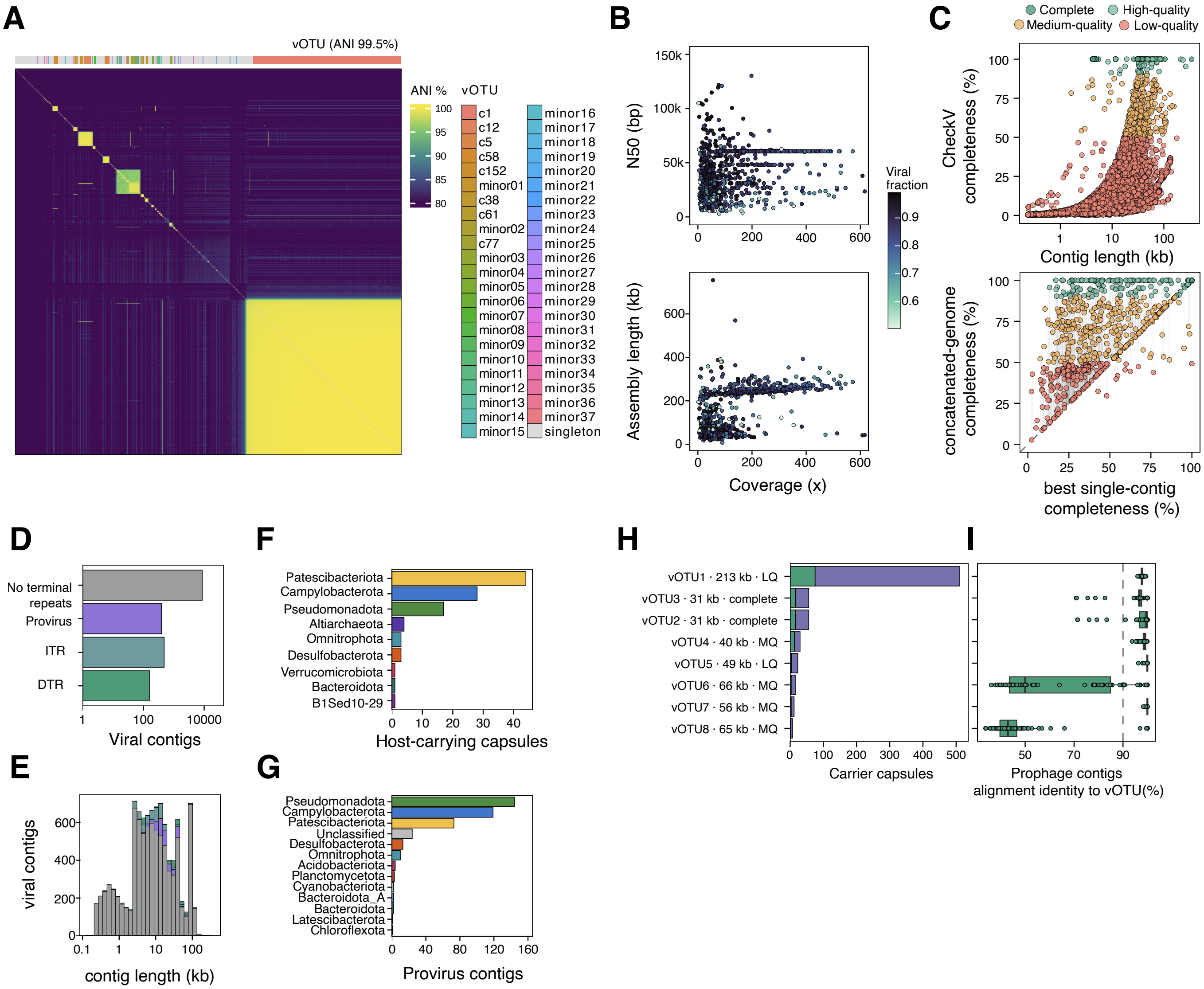


**Supplementary Figure 10: Virus classification in seep community.** (**A**) Heatmap where each cell is colored by average nucleotide identity between single viral contigs. Rows and columns are hierarchically clustered and shown with their viral Operational Taxonomic Unit (vOTU) color bar. (**B**) N50 (top) and assembly length (bottom) as a function of sequencing coverage over those contigs. (**C**) Completeness for the longest contig in each capsule scored by CheckV (top). CheckV completeness is shown for contigs concatenated within a capsule (y-axis) versus the best single contig in that capsule (x-axis). (**D**) Number of viral contig ends within each capsule assembly classified by the presence of a terminal repeat or mapping to a host genome (provirus) and (**E**) the distribution of contig lengths. (**F,G**) Breakdown of the host phyla for (**F**) complete viruses or (**G**) provirus. (**H**) Breakdown of vOTU (labeled by assembly size and checkV quality; LQ **-** low quality, MQ medium quality) for the absolute number of DTR-containing (free virus; green) or prophage-containing (integrated virus; purple) capsules. (**I**) Sequence identity of prophage contigs to vOTU.

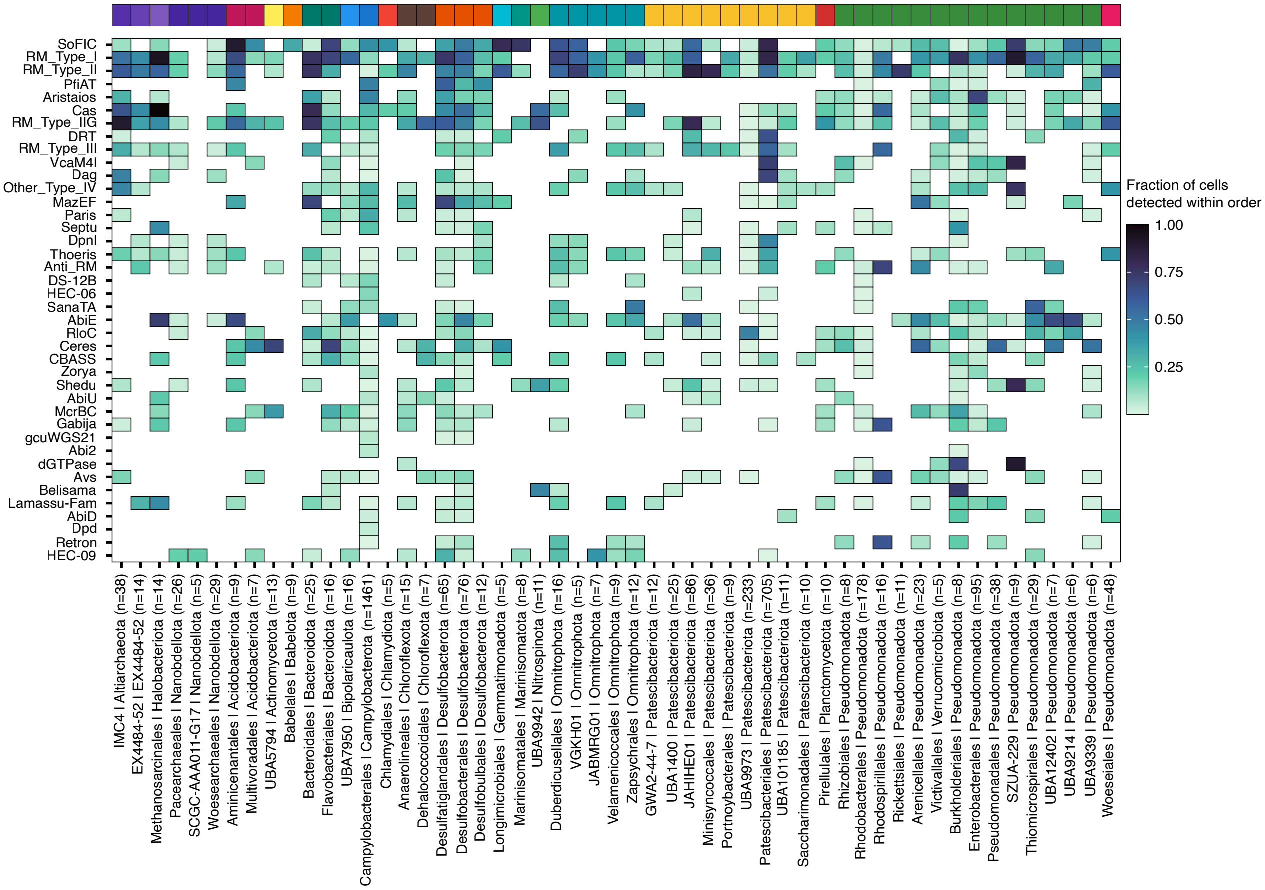


**Supplementary Figure 11: Defense systems detected across methane seep community.** DefenseFinder-annotated systems across all 95% ANI taxonomic groups with n>5 members.

---

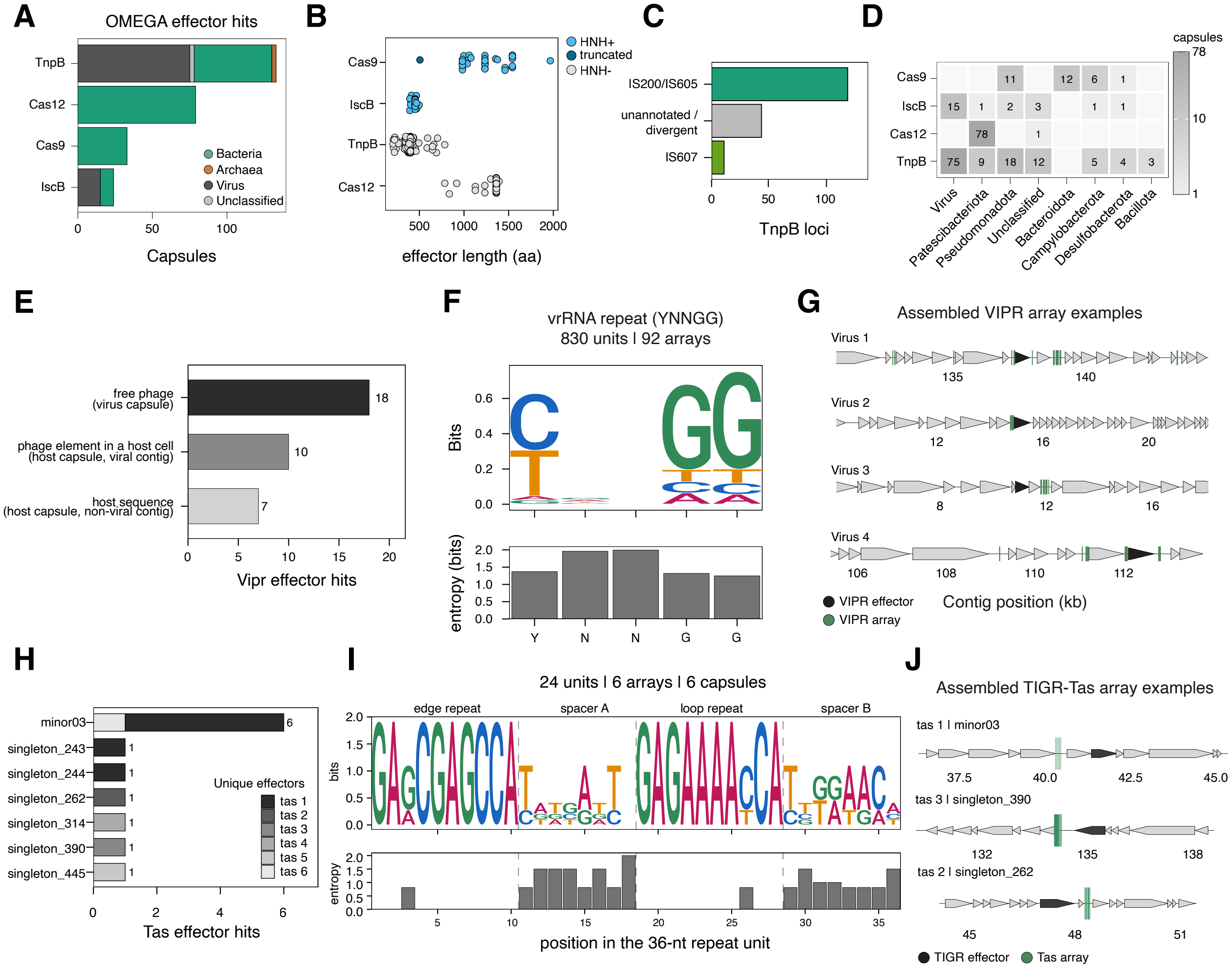


**Supplementary Figure 12: Example OMEGA, TnpB, VIPR, and TIGR-Tas systems seen in this dataset.** **(A)** Capsules carrying each RNA-guided effector family (TnpB, Cas12, Cas9, IscB), colored by host domain. Effectors were called by structural search (ProstT5 and Foldseek) and reconciled with DefenseFinder Cas9 (type II) and Cas12 (type V) calls. **(B)** Effector length per ORF, colored by HNH domain status: HNH+ (RuvC and HNH), HNH- (RuvC only), and truncated (an HNH-bearing family whose ORF is too short to span the HNH domain). **(C)** TnpB loci by the insertion sequence family of the surrounding transposon. **(D)** Capsules carrying each effector family across the eight most frequent host phyla (log10 color scale). **(E)** VIPR effector hits by genomic context called by GeNomad: free phage (virus capsule), phage element detected in a host cell (viral contig in a host capsule), and host sequence (host capsule, non-viral contig). **(F)** Sequence logo (top) and per-position entropy (bottom) of the YNNGG vrRNA repeat unit across phage-unique vrRNA arrays (830 units, 92 arrays). **(G)** Example assembled VIPR loci, with the VIPR effector (black) and its vrRNA array (green) on the same contig. **(H)** TIGR-Tas effectors per phage vOTU (99.5% ANI clusters), one effector per capsule, shaded by distinct effector sequence. **(I)** Sequence logo (top) and per-position entropy (bottom) of the 36 nt TIGR-Tas repeat unit (edge repeat, spacer A, loop repeat, spacer B) for the effector family with the most complete units (24 units, 6 arrays, 6 capsules), at its modal part lengths. **(J)** Example assembled TIGR-Tas loci, with the TIGR effector (black) and its array (green), from arrays with at least two complete repeat units.

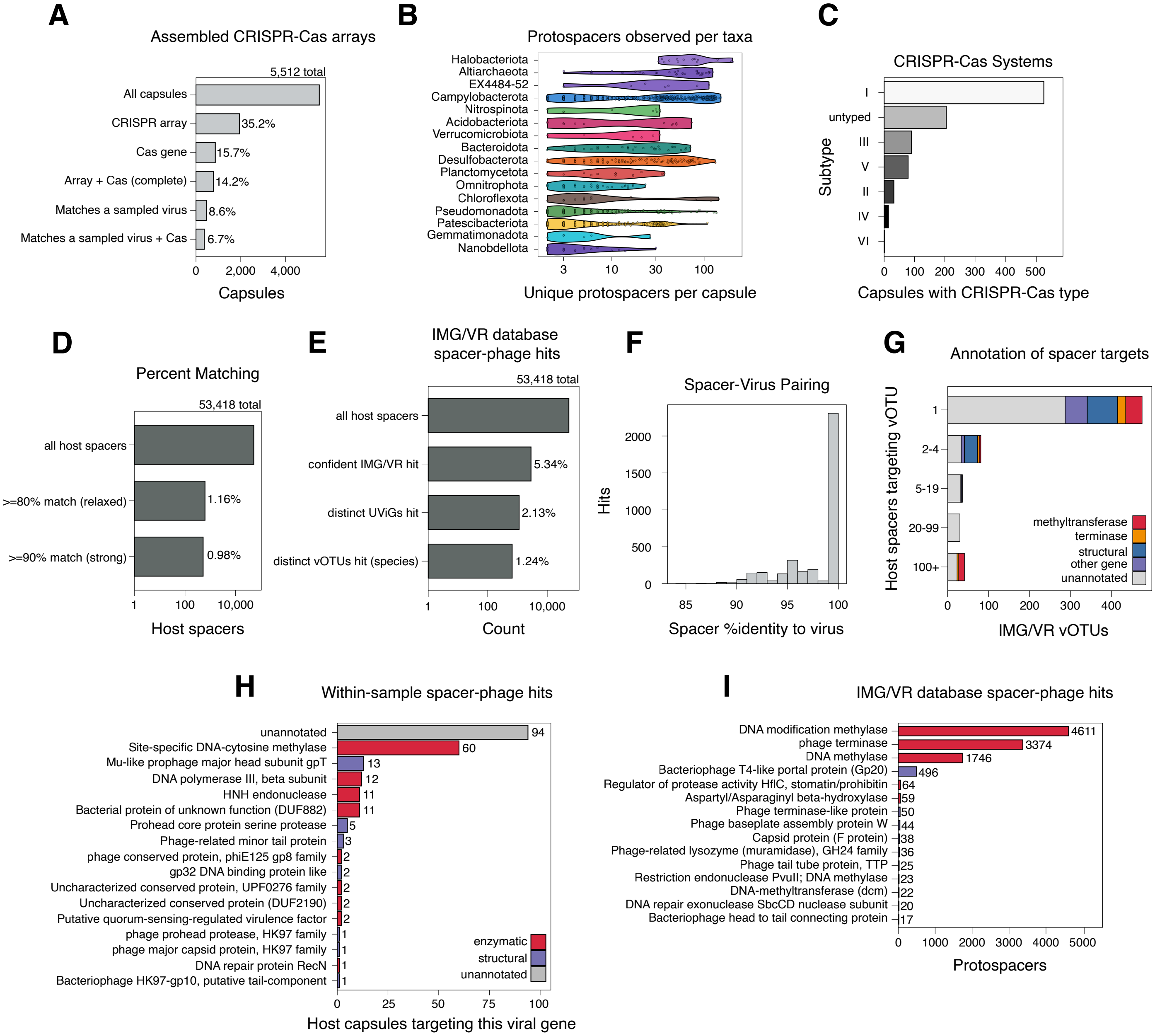


**Supplementary Figure 13: CRISPR-Cas arrays, spacers, and their viral targets in capsules.** **(A)** Capsules (n=5,512) with an assembled CRISPR array, a Cas gene, both (complete), and with spacers matching a virus sampled in this dataset, alone or with a Cas gene, with corresponding percentages of all capsules. **(B)** Unique protospacers (distinct spacers) per capsule by host phylum, for phyla with at least five capsules. **(C)** Capsules carrying each CRISPR-Cas type (DefenseFinder subtypes grouped by class). **(D)** Host spacers (n=53,418) matching a virus sampled in this dataset, at ≥80% identity over ≥80% of the spacer length (relaxed) or ≥90% identity over ≥90% of the spacer length (strong). Matches to viral contigs from the same capsule are excluded. **(E)** Host spacers with a confident hit to the IMG/VR database, and the distinct UViGs and vOTUs they hit. **(F)** Sequence identity of host spacers to viral contigs and reference viral genomes in this dataset (≥90% identity over ≥90% of the spacer), after removal of self-hits and hits within CRISPR arrays. **(G)** IMG/VR vOTUs binned by the number of host spacers targeting them, colored by the most frequent annotation of the targeted genes. **(H)** Viral genes targeted by host spacers within this dataset, by the number of host capsules targeting each gene. **(I)** IMG/VR protospacers by annotated viral gene (top 15).

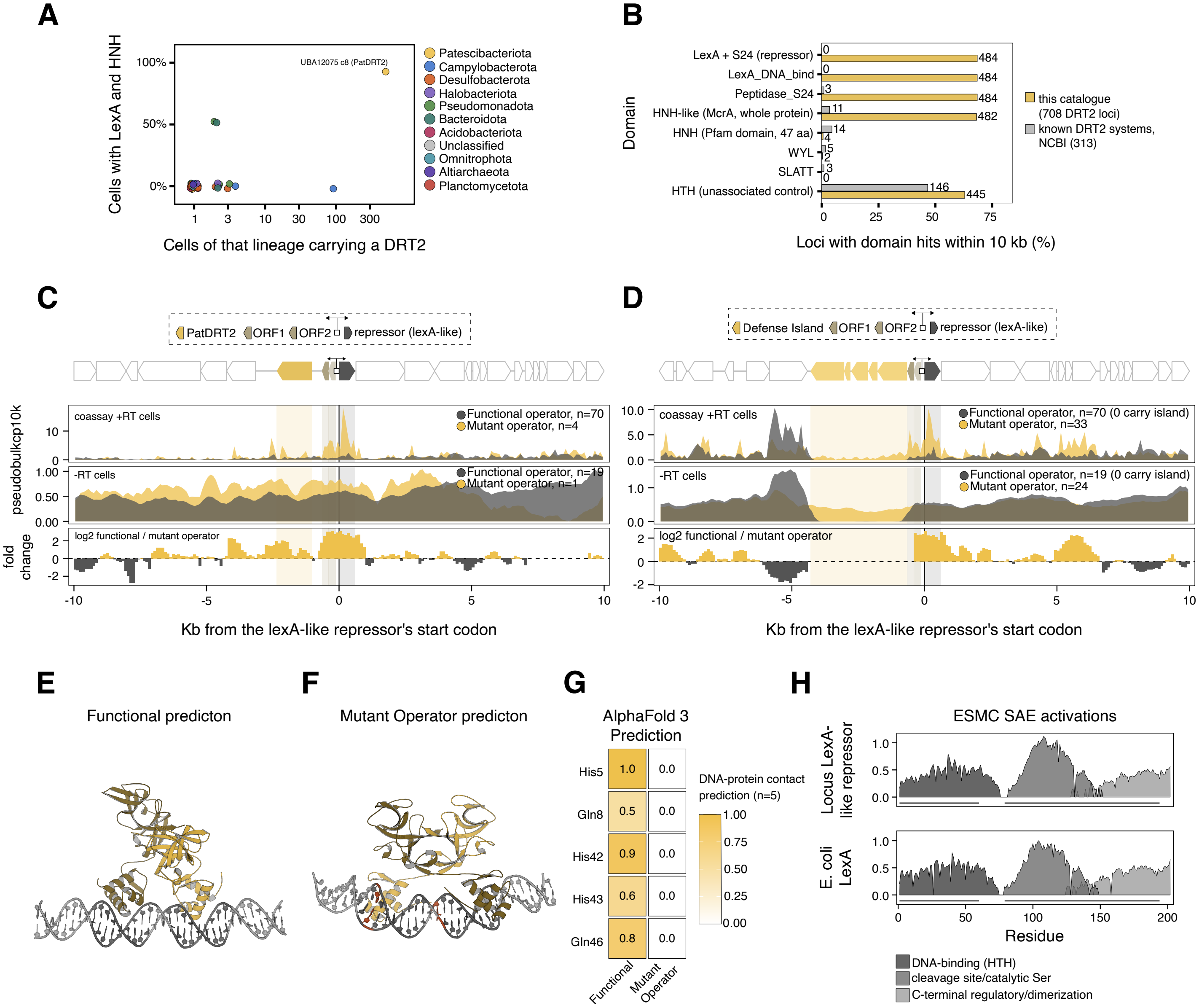


**Supplementary Figure 14: Distribution, domain context and structural predictions of the DRT2 locus.** **(A)** Fraction of cells in Cap-WGA cohort carrying both a LexA-like repressor and an HNH endonuclease beside DRT2, against the number of cells in that lineage carrying a DRT2, colored by phylum. **(B)** Percentage of loci with each Pfam domain within 10 kbp of DRT2, for all DRT2 loci in this cohort (n=708) and known DRT2 systems from NCBI (n=313). An unassociated HTH domain is included as a search control. **(C)** Pseudobulk expression (cp10k) across the DRT2 locus in co-assay +RT cells (top) and DNA coverage in -RT cells (middle) as a copy number control, split by operator genotype, with the log2 ratio of functional to mutant operator expression (bottom). **(D)** As in (C), for the arrangement in which a defense island replaces DRT2. **(E, F)** AlphaFold 3 models of the LexA-like repressor dimer bound to the functional (E) and mutant (F) operator. **(G)** Fraction of AlphaFold 3 models (n=5) in which each repressor residue contacts the operator base that differs between the functional and mutant operators (contact cutoff: 4 Å). **(H)** ESM-C sparse autoencoder activations along the locus LexA-like repressor and E. coli LexA, colored by domain: DNA-binding HTH, cleavage site and catalytic serine, and the C-terminal regulatory and dimerization domain.

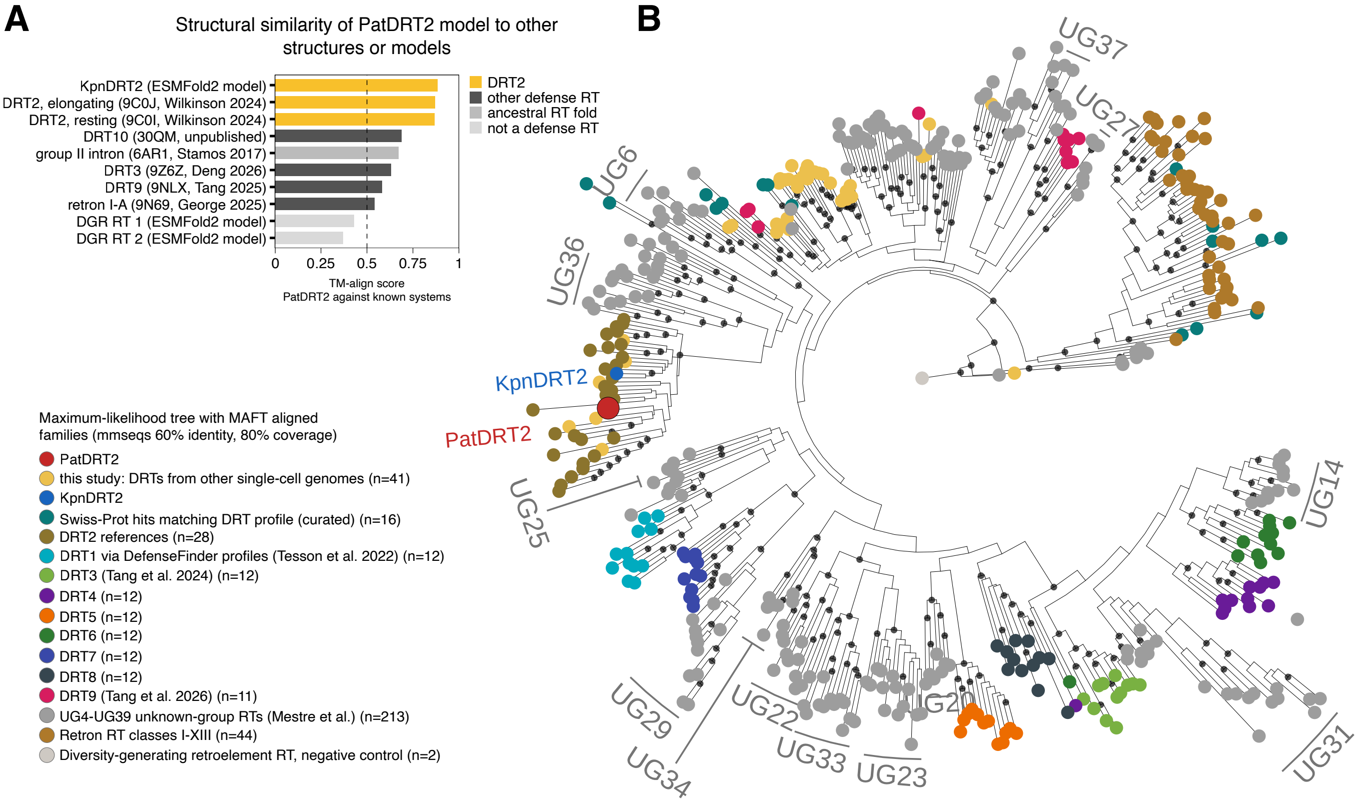


**Supplementary Figure 15: Structural and phylogenetic placement of patDRT2. (A)** TM-align scores of the patDRT2 structural model against experimental structures and models of other reverse transcriptases, colored by class: DRT2, other defense RTs, ancestral RT folds, and non-defense RTs. The dashed line marks a TM-score of 0.5. **(B)** Maximum-likelihood tree (IQ-TREE, Q.PFAM+F+I+R9) of RT catalytic domains from MAFFT L-INS-i aligned families (MMseqs2 clusters at 60% identity and 80% coverage, at most 12 members per family, 441 tips), including DRTs from other single-cell genomes in this cohort (n=41), DRT1 to DRT10 references, UG4 to UG39 unknown-group RTs (n=213), retron RTs (n=44), and diversity-generating retroelement RTs as a negative control (n=2). Black dots mark branches with ultrafast bootstrap support ≥95% (1,000 replicates). Unknown groups (UG) are labeled.

---

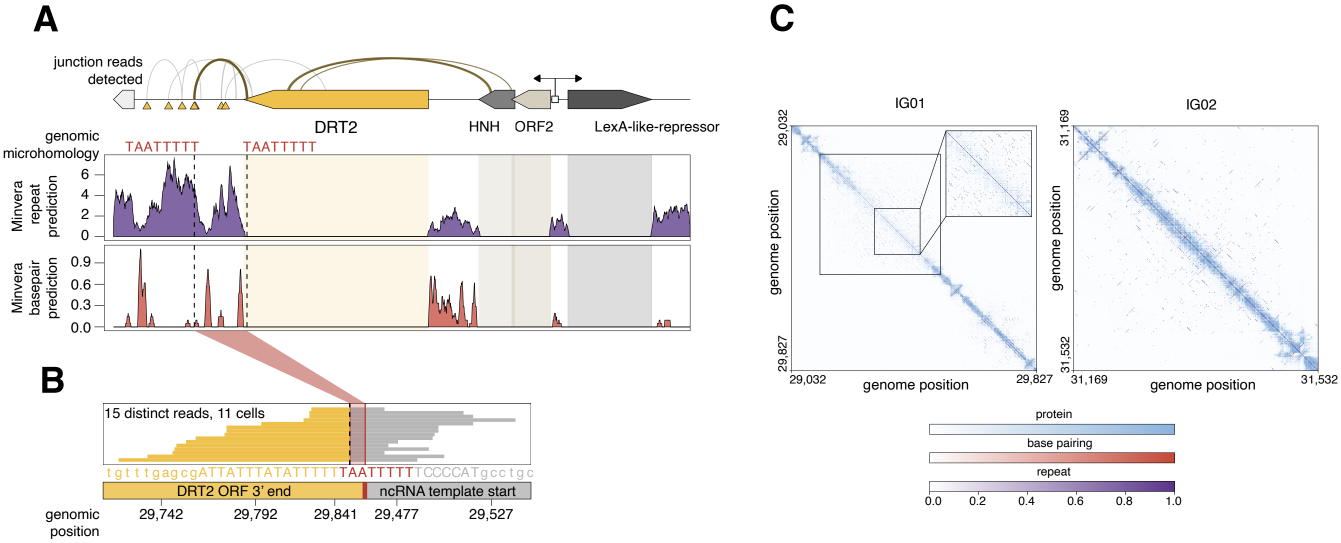


**Supplementary Figure 16: Junction reads and Minerva predictions at the DRT2 ncRNA candidate. (A)** Junction reads detected at the DRT2 locus, drawn as arcs between their two mapped ends, above Minerva repeat and base-pairing predictions along the locus. Arcs are drawn at a fixed height; arc width spans the two junction ends, and arc color and line width scale with the number of cells. Minerva tracks show, at each nucleotide, the number of above-threshold off-diagonal predictions from the Minerva interaction prediction heads (base pairing >0.9, repeat >0.5), as a 21 nt rolling mean. Triangles and dashed lines mark the genomic microhomology (TAATTTTT) at the ends of the highlighted 390 nt region. **(B)** Read stack at the junction between the DRT2 ORF 3' end and the start of the candidate ncRNA template (15 distinct reads from 11 cells), aligned to genomic position, with microhomology highlighted in red. **(C)** Minerva interaction prediction head maps over intergenic regions IG01 and IG02, colored by base pairing (>0.9) or repeat (>0.5), with each channel's share of above-threshold off-diagonal interactions.
